# Cell type identity across human tissues at the gene, network and cell level

**DOI:** 10.64898/2026.11.30.770318

**Authors:** Dominic Pruss, Sarah R Chapin, Maha Syed, Rishvanth K. Prabakar, Hannah V. Meyer

## Abstract

The phenotype of a cell reflects its cell type and the function it carries out in its tissue. Single-cell collections such as the CELLxGENE Census now span enough tissues to disentangle the contributions of cell type and tissue to gene expression. Yet cell type annotations vary in resolution between studies, and the data are too large to analyze with most tools. Here, we developed a framework that harmonizes annotations across datasets with cell type and tissue trees derived from their ontologies, along which cells can be regrouped to address biological questions at different granularity. Because cell type and tissue programs can appear in single genes, in co-expression networks and in the identity of cells, we compared cell types and tissues at these three levels of biological organization. The number of cells needed for reproducible results differed between levels, but less than a tenth of the Census was sufficient for all three. Cell types shared gene expression programs across tissues, whereas programs shared by the cell types of one tissue were rare. In co-expression networks, specialized functions formed cell type- and tissue-specific modules. At the cell level, cells of one type resembled each other across tissues more than cells of one tissue did across cell types. Together, our results show that cell types carry the programs for their specialized functions across tissues, whereas tissues add fewer, more specific ones. Our framework opens atlas-scale data to questions such as how disease alters cell types across tissues, how these programs arise during development or how conserved they are across species.

## Introduction

Cell types are groups of cells with common structure and function [1]. Cells of the same type can specialize to their microenvironment [2, 3], while cells from distinct lineages can arrive at similar expression profiles when they fulfill similar functions [4]. Lineage-defining factors can set up a cell type-specific regulatory program that persists across contexts, while signals from its microenvironment, such as inflammatory [5–8] or tissue-specific cues [9], can activate additional, context-specific programs on top of it [10, 11] (reviewed in ref. 12). Adaptation to the tissue has so far been described mostly one lineage at a time, for instance in immune [2, 3, 13–17], endothelial [18] and stromal cells [19, 20]. Multi-tissue single-cell RNA sequencing (scRNA-seq) atlases cover many lineages at once and can therefore reveal whether a tissue imposes a common program on its different cell types, as convergence across lineages would suggest. They show qualitatively that cells cluster first by cell type and only then by tissue [21] and that broadly distributed cell types carry organ-specific regulatory programs [22, 23]. It remains unknown how much of these programs a tissue shares across its cell types, and how this compares with the programs a cell type keeps across tissues. Quantifying this requires measuring cell type- and tissue-specific programs, so far resolved in single lineages, across cell types in these multi-tissue atlases.

Hundreds of millions of cells have been profiled by scRNA-seq, and much of the data has been gathered by consortia such as the Human Cell Atlas [24, 25], Tabula Sapiens [26, 27], the Human BioMolecular Atlas Program [28], the Fly Cell Atlas [29] and CZ CELLxGENE, which standardizes the metadata across its datasets [30]. For cross-tissue questions, however, annotations of cell types and tissues vary widely in resolution between studies, and datasets have grown too large to analyze in full with most tools.

We address both problems with a framework for consortium-scale single-cell analysis, which we apply to the CELLxGENE Census with tens of millions of cells from hundreds of datasets. To make annotations comparable, we harmonize cell types and tissues through their ontologies and use each combination of a cell type and a tissue, a cell-tissue type, as the unit of analysis. To reduce the size of the data, we determine how many cells per cell-tissue type an analysis needs for reproducible results. We estimated this number separately for three levels of biological organization, using pseudobulk analysis for the expression of individual genes, network analyses for gene co-expression and neighbor-voting for the identity of cells. Less than a tenth of all CELLxGENE cells suffices for all three levels, although the number of cells needed per cell-tissue type differs up to 40-fold between methods. At each level, a program that follows one cell type across tissues marks functions the cell type keeps regardless of context, and a program shared by different cell types of one tissue marks adaptation to that tissue. We find that cell types carry the programs for their specialized functions across tissues and keep their identity across tissues more consistently than tissues share a signature across their cell types. Programs shared by the different cell types of one tissue are rarer. Because the harmonized cell types form a tree, cells can also be regrouped at broader levels and we found that cell identity across tissues still holds at coarser levels of the cell type tree.

## Results

### Ontology-based harmonization of cell types and tissues

Comparing cell types across tissues only works if a cell type carries the same label in every tissue, and if tissues are described at similar resolution. For humans, the CELLxGENE Census includes scRNA-seq data from 479 datasets, with 61,888 genes and 62,634,126 cells (census version 2025-01-30). The cells are annotated with 793 cell types from the Cell Ontology [31] and 365 tissues from UBERON [32]. To compare cell types in their healthy state and to limit technical differences between datasets, we filtered the Census for primary cells from non-diseased donors of known developmental stage that had been profiled with 10x Genomics droplet-based assays. To limit confounding due to sample quality, we further removed low-quality or duplicated cells, empty droplets and doublets, as well as cells whose annotation was too vague to be harmonized (Methods).

After filtering and quality control, the dataset comprised 8,181,466 cells from 236 datasets, annotated with 297 cell types and 132 tissues (Supplementary Table 1). The datasets included 3,433 donors, where a donor that contributed to several datasets is counted once per dataset. Female and male donors contributed similar numbers of cells (50.5% and 48.2%), with age ranges from infant to 97 years old. Most cells came from adults (15 years or older, 95.5%), followed by children (1 to 4 years, 1.4%), juveniles (5 to 14 years, 1.0%) and infants (younger than 1 year, 1.0%). The remaining cells carried the broader CELLxGENE terms ‘pediatric stage’ (0.6%) and ‘postnatal stage’ (0.4%). Most cells were profiled with 10x 3’ chemistry, 54.6% with v3 and 26.0% with v2. Across all datasets, however, many of the 297 cell types appear in only a few tissues, because cell type terms often carry tissue information (e.g. ‘lung interstitial macrophage’, Figure 1A).

**Figure 1.**
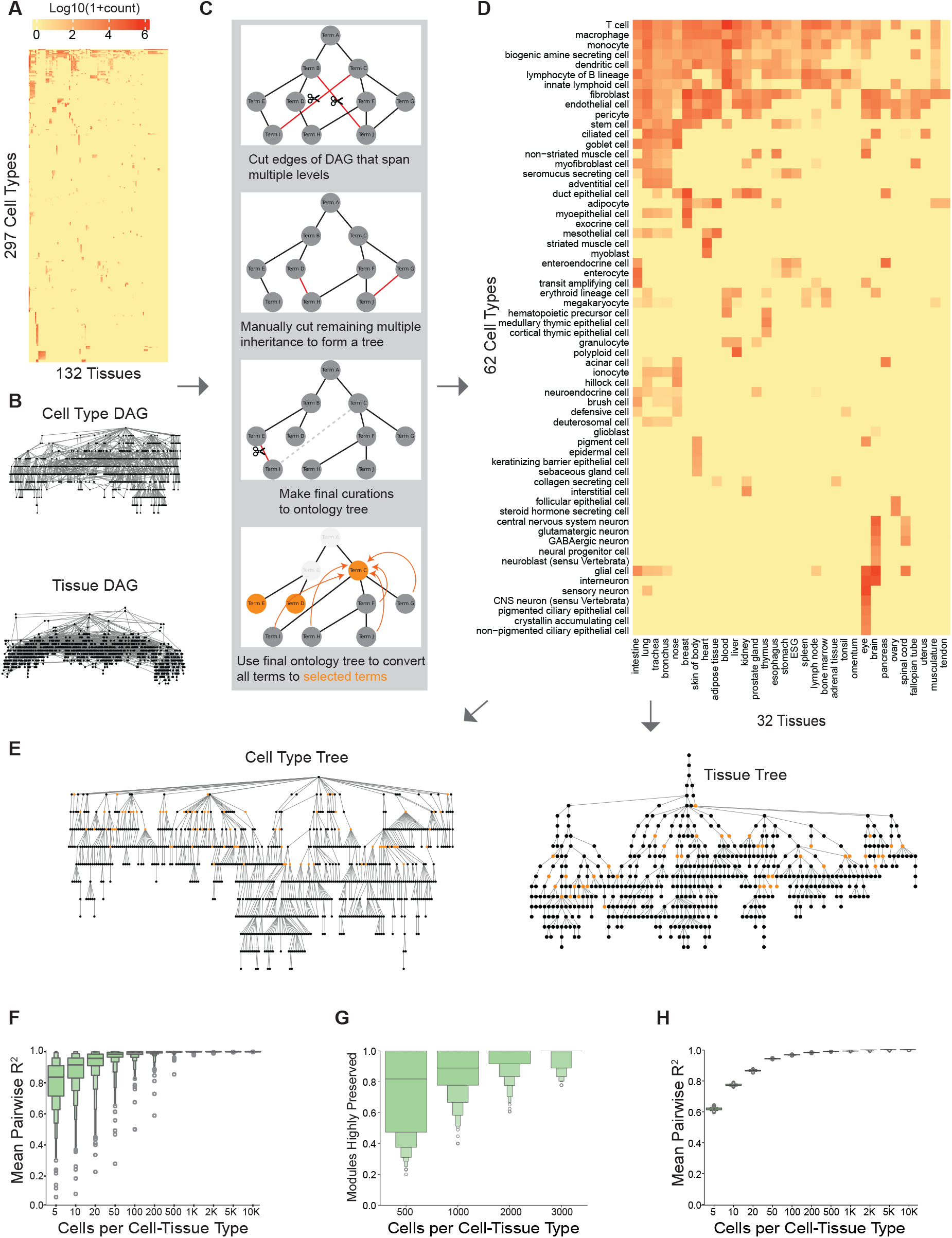
**(A)** Log10(cell counts + 1) for each cell-tissue type in the CELLxGENE subsets of human primary cells from non-diseased donors of known developmental stage profiled with 10x Genomics droplet-based assays and not containing low-quality or duplicated cells, empty droplets and doublets, as well as cells whose annotation was too vague to be harmonized. **(B)** Cell Ontology Cell Type directed acyclic graph (DAG; Cell Ontology v2024-08-16) and UBERON Tissue Ontology DAG (CELLxGENE schema version 5.2.0) corresponding to cell-tissue types in (A). **(C)** Schematic of ontology-based harmonization of cell-tissue types. **(D)** Log10(cell counts + 1) of harmonized cell-tissue types shown in (A). **(E)** Cell Ontology Cell Type Tree and UBERON Tissue Ontology based on processed DAGs from (B). **(F)** Sample size assessment for pseudobulk analysis. Each measurement is the mean of Pearson *r*^2^ for gene expression profiles for each given cell-tissue type, across all subsamples. Thus each datapoint represents one cell-tissue type. **(G)** Sample size assessment for hdWGCNA analysis based on mean fraction of highly preserved modules (module preservation *Z* > 10). **(H)** Sample size assessment for MetaNeighbor analysis. Each measurement is the mean of Pearson *r*^2^ for AUROC scores across all cell-tissue types in a subsample to subsample comparison. Thus each datapoint represents one subsample.

To enable the systematic analyses of cell types across tissue context, we harmonized cell and tissue types using the structure of the cell type and tissue ontologies (Figure 1B,C). Both are directed acyclic graphs (DAGs), in which an ontology term can inherit from several parent terms, so it is often ambiguous which broader category to assign it to. To solve the multiple inheritances for cell types, we converted the DAG into an ontology tree. Each cell type only kept its parent(s) with the greatest depth in the ontology DAG, where depth is defined as the length of the longest path to the root node. The remaining cases of multiple inheritance were resolved manually, aiming to minimize tissue specificity in cell type names. For example, ‘lung interstitial macrophage’ has three parents, ‘tissue-resident macrophage’ and ‘lung macrophage’ at depth 6 and ‘connective tissue cell’ at depth 1 (Supplementary Fig 1). The depth rule removed ‘connective tissue cell’, and we chose ‘tissue-resident macrophage’ over ‘lung macrophage’ because it is less tissue-specific. On the resulting cell type tree (Supplementary Fig 2), we selected final annotations of comparable granularity. A cut at a fixed depth would not have achieved this, because terms at the same depth can differ widely in granularity. The specific ‘ciliated cell’ and the very general ‘hematopoietic cell’, for example, both have a depth of 1. For tissues, we set the granularity with the list of organs defined by CELLxGENE and rolled every tissue up to approximately organ level (Supplementary Fig 3). Tissues that did not descend from any organ on the list were assigned to additional terms of similar granularity (Methods). For the final cell type and tissue annotation, every term was automatically assigned to the annotated ancestor level, yielding 62 cell types and 32 tissues using ontology-based annotations (Figure 1D,E, Supplementary Figs 4 and 5). We call each combination of a cell type and a tissue a cell-tissue type and use it as the unit of all downstream analyses. Lung macrophages and lung fibroblasts, for example, are two cell-tissue types.

### Reproducible subsampling at three levels of biological organization

Cell type and tissue-specific programs should be detectable in gene signatures, in groups of genes that are regulated together or in the overall transcriptional identity of a cell. We therefore compared cell types and tissues at three levels of biological organization: expression of individual genes, gene co-expression networks and identity of cells. At the gene level we used pseudobulk analysis, which sums the expression of all cells in a cell-tissue type into one profile. This averages out the sparsity of single-cell measurements and gives one profile per cell-tissue type, in which the expression of every gene can be compared across cell types and tissues. For gene networks we turned to high-dimensional WGCNA (hdWGCNA) [33], which adapts weighted gene co-expression network analysis (WGCNA) to single-cell data. WGCNA builds a network from pairwise gene correlations and splits it into modules of co-expressed genes [34]. Single-cell data are too sparse for this to work cell by cell, so hdWGCNA first pools similar cells into metacells and finds modules of correlated genes therein. At the cell level we used MetaNeighbor, a neighbor-voting algorithm designed to test whether a cell type defined in one study can be recovered in others [35]. With tissues in place of studies, it scores how well a cell type in one tissue recognizes each cell type in another tissue, as an AUROC approaches 1 for highly similar cell types.

The harmonized annotations allow these analyses in principle, but the full Census is too large to download and analyze. Our aim was therefore to subsample CELLxGENE in a way that yields reproducible results, independent of the specific subsample, while retaining the full diversity of cell and tissue types. Because the three methods summarize cells in different ways, from simple sums to correlations between genes and cells, we expected them to require different numbers of cells. To determine the numbers systematically, we drew 10 independent subsamples (5 for hdWGCNA due to its long runtime, Methods) of cell IDs from the Census by cell-tissue type at each of a range of sample sizes, downloaded the corresponding datasets and applied the three methods to every subsample. We then estimated reproducibility from pairwise comparisons of the results between subsamples, which determined for each method its minimum sample size, i.e. the smallest number of cells at which the results are reproducible. Cell-tissue types with fewer cells are excluded. For pseudobulk and MetaNeighbor, we considered results reproducible when the mean pairwise correlation *r*^2^ between subsamples exceeded 0.95. For hdWGCNA, we projected the modules of each cell type and tissue network onto the network of the same cell type or tissue in every other subsample and counted a module as highly preserved at a module preservation summary z-score *Z* > 10. We considered results reproducible when the mean fraction of highly preserved modules exceeded 0.95. Because analyzing all cells of the most abundant cell-tissue types would be computationally too costly, we also set one maximum for all three methods, large enough to give robust results with each. Cell-tissue types below it contributed all of their cells.

For pseudobulk, we correlated the expression profile of each cell-tissue type between all pairs of subsamples. These profiles were reproducible with very few cells, and we set the minimum at 50 cells (mean *r*^2^ = 0.962 across all cell-tissue types, Figure 1F). hdWGCNA was far more demanding, as every network was constructed successfully and reproducibly only with 2000 or more cells per cell-tissue type (Figure 1G). For MetaNeighbor, we computed the mean pairwise correlation of the resulting AUROC matrices. MetaNeighbor needed more cells than pseudobulk but far fewer than hdWGCNA, with a minimum of 100 cells (mean pairwise *r*^2^ = 0.969, Figure 1H).

Pseudobulk and MetaNeighbor gave robust results at 5000 cells (mean *r*^2^ = 0.999 and 0.998). hdWGCNA was tested only up to 3000 cells due to its long runtime, but its mean fraction of highly preserved modules already reached 0.977 for cell types and 0.984 for tissues. We therefore set a common maximum of 5000 cells and downloaded at most 5000 cells per cell-tissue type for all analyses. The resulting 782,356 cells, 9.6% of the Census after quality control, are a fair representation of the diversity of the full dataset (Supplementary Table 1). They cover all 236 datasets, 3,373 of the 3,433 donors (98.3%), all 132 tissues, 292 of the 297 cell types and all 62 harmonized cell types and 32 harmonized tissues. Female and male donors contributed 49.5% of cells each, compared with 50.5% and 48.2%, respectively, in the full dataset. The cap of 5000 cells per cell-tissue type shifted the composition most for abundant categories, so the share of adult cells fell from 95.5% to 90.5% and that of 10x 3’ v3 cells from 54.6% to 47.3%, while the share of 10x 5’ v1 cells rose from 6.1% to 11.8%. The three levels of biological organization thus need very different numbers of cells, and a subsample of less than a tenth of CELLxGENE kept nearly all of its diversity.

### Cell types share gene expression programs across tissues

In the pseudobulk dataset of 781,007 cells in 322 cell-tissue types from 58 cell types and 32 tissues, each with at least 50 cells, we first asked which genes follow a cell type across tissues and which follow a tissue across cell types. We focused on the 12,493 protein-coding, non-mitochondrial genes with an expression of at least 1 CP10k in at least one cell-tissue type (Methods). Because genes differ widely in their expression levels, we binarized the pseudobulk expression of each gene, marking the cell-tissue types in which it exceeded its mean across all cell-tissue types by more than two standard deviations (Figure 2A). A gene therefore counts as specific to a cell-tissue type only when it is notably higher expressed there than in most other cell-tissue types. We clustered the 12,493 genes hierarchically by these binary patterns. At a Dice distance of at most 0.5 to genes within one cluster, this gave 2,068 clusters with at least 2 genes (2,113 genes remained unclustered). We called a cluster a cell type program if more than half of its cell-tissue types belonged to one cell type, and a tissue program if more than half belonged to one tissue (Methods).

**Figure 2.**
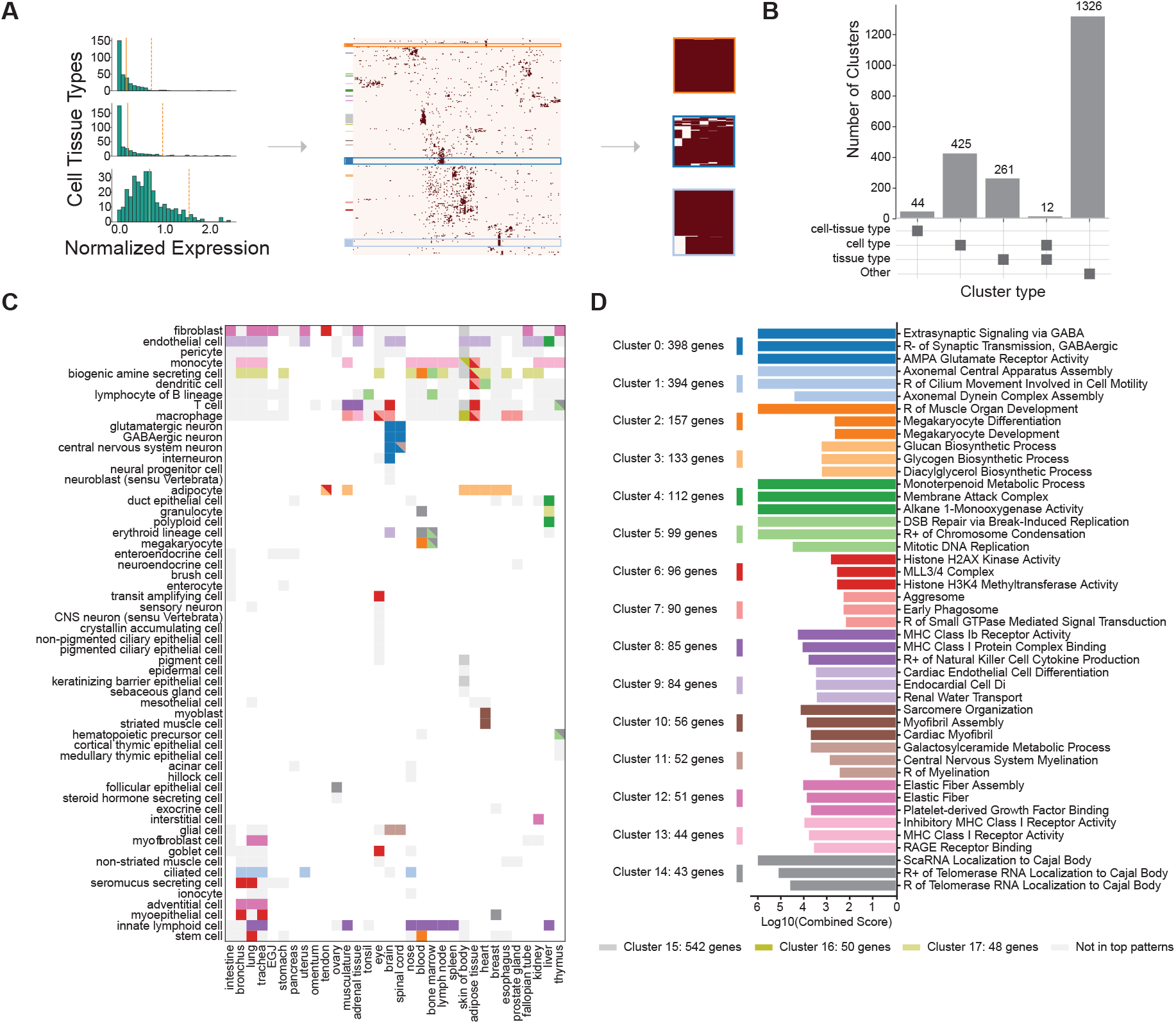
Pseudobulk binary expression patterns. **(A)** Binarization and clustering of pseudobulk expression. Normalized expression of non-mitochondrial genes in each cell-tissue type (left) is binarized at the mean plus two standard deviations, giving a binary matrix of genes (rows) by cell-tissue types (columns, middle). Clustering the genes yields sets of genes expressed in similar cell-tissue types, and the color bars mark the 18 largest clusters. Each cluster is assigned the cell-tissue types that express more than half of its genes (right). **(B)** Classification of the 2,068 gene clusters. A cluster is classed as cell-tissue type if it contains a single cell-tissue type, as cell type if more than half of its cell-tissue types belong to one cell type, as tissue if more than half belong to one tissue, as cell type and tissue if both apply, and as other if neither does. **(C)** The 18 largest gene clusters on the cell type by tissue grid, clustered using ward clustering of the binary matrix (processed in from A). Each square is a cell-tissue type with at least 50 cells in the pseudobulk dataset, and white squares are cell-tissue types not in the dataset. A color confined to one row marks a cell type-specific cluster, and a color confined to one column a tissue-specific cluster. Clusters are numbered first by whether they have significant GO terms and then by size. Squares split diagonally indicate multiple cluster membership. The 18 clusters with the most genes are referred to as the "top patterns", with cell-tissue types not present in the top patterns labeled in light grey. **(D)** Gene Ontology terms enriched in the gene clusters, shown as the log_10_ Enrichr combined score (capped at 10^6^). Bar colors match the cluster colors in (A) and (C).

Cell type programs outnumbered tissue programs, with 425 cell type programs versus 261 tissue programs (Figure 2B). To visualize these programs, we placed the 18 largest clusters (at least 40 genes), with no cell-tissue type in more than two of them, on a grid of cell types by tissues (Figure 2C). Of these, 8 were cell type programs, 6 tissue programs, 1 both and 3 neither. A cell type or tissue without a program on the grid may still have one, because only the largest clusters are shown and many cell types occur in only a few tissues (Figure 1A).

We then tested each cluster for enriched Gene Ontology (GO) terms, using all genes in the binary matrix as the background, and considered terms with an adjusted *p* < 0.05 significant (Figure 2D). Cell type programs were enriched for functions of the cell type that expressed them, and many were found in five or more tissues (Supplementary Fig 6). Ciliated cells shared a program for cilium movement in five of their six tissues (cluster 1), and adipocytes a program for diacylglycerol synthesis, the step before triglyceride storage, in all seven of their tissues (cluster 3). Immune cells formed three programs that followed lineage rather than tissue. Myeloid cells shared two of them, one in dendritic cells, macrophages and monocytes across six tissues, enriched for the aggresome and early phagosome (cluster 7, macrophages in 6 of their 26 tissues), and one restricted to macrophages and monocytes but found in 13 tissues, enriched for MHC class I receptor activity (cluster 13, monocytes in 12 of their 18 tissues). The lymphoid T cells and innate lymphoid cells formed the third, enriched for MHC class Ib receptor activity, in 10 tissues (cluster 8, innate lymphoid cells in 9 of their 14 tissues). Fibroblasts and related stromal cells likewise shared a program for elastic fiber assembly in 10 tissues (cluster 12, fibroblasts in 10 of their 24 tissues). Endothelial and erythroid lineage cells shared a program in 13 tissues, enriched for cardiac endothelial cell differentiation (cluster 9, endothelial cells in 13 of their 20 tissues), and biogenic amine secreting cells and granulocytes one in 13 tissues without significant GO terms (cluster 17, biogenic amine secreting cells in 12 of their 18 tissues). Neural cell types formed two programs, both confined to the brain and spinal cord. One, in four types of neuron, was enriched for synaptic signaling (cluster 0), and the other, in neurons and glial cells, for myelination (cluster 11).

Tissue programs were rarer, and only some fit the function of their tissue (Supplementary Fig 7). In the heart, two of its 12 cell types shared a program for sarcomere organization and myofibril assembly (cluster 10), and in blood, three of its 12 cell types shared one for megakaryocyte differentiation (cluster 2). In the liver, polyploid cells, endothelial cells and duct epithelial cells, three of its 12 cell types, shared a program enriched for alkane 1-monooxygenase activity (cluster 4). This term mainly covers CYP4 cytochrome P450 enzymes, which hydroxylate fatty acids in hepatocytes and hepatocytes fall under ‘polyploid cell’ in the Cell Ontology. The skin had the two least interpretable tissue programs. The larger one, in seven cell types, was the largest cluster overall, yet neither it (cluster 15) nor the smaller one, in two cell types (cluster 16), had significant GO terms. Three further clusters spread over four to seven tissues and seven to twelve cell types without a clear interpretation (clusters 5, 6 and 14). The most widespread of them, cluster 6, contained 96 genes expressed in 16 cell-tissue types from 12 cell types and 7 tissues. These clusters may reflect a function that their cell-tissue types share, or a batch effect.

Forty-four programs belonged to a single cell-tissue type and mark cell types specialized to one tissue (Figure 2B). The largest were in sensory neurons (33 genes) and pigment cells (20) of the eye, sebaceous gland cells (32) and keratinizing barrier epithelial cells (15) of the skin, and acinar cells of the pancreas (25).

At the gene level, cell type programs were thus more common than tissue programs and easier to interpret. The specialized functions of cell types were encoded mostly in programs they keep across tissues, such as cilium movement in ciliated cells and lipid synthesis in adipocytes, and immune cells shared such programs by lineage. Tissues added fewer programs, and only those of the heart, blood and liver reflected the function of the tissue.

### Specialized functions form cell type- and tissue-specific modules

Co-expression networks need far more cells than pseudobulk to obtain reproducible results across different subsamples, so the overall hdWGCNA dataset is smaller and less diverse. With a minimum of 2000 cells per cell-tissue type, and after requiring every tissue to contain at least two cell types and every cell type to occur in at least two tissues, it contained 540,925 cells in 120 cell-tissue types from 19 cell types and 24 tissues. For co-expression networks, we built a separate hdWGCNA network for each cell type and each tissue. Modules were interpreted by gene set enrichment analysis, with genes ranked by how strongly they belong to the module (module connectivity, Methods). To judge how specific a module is to a cell type, we correlated its gene connectivities with those of every module in the other cell types (Figure 3A) and took the highest correlation as its maximum correlation outside its cell type. A low value marks a module specific to its cell type, and a high value a general one (Figure 3B). For each cell type, we identified the pathways with the highest significant normalized enrichment scores (adjusted *p* < 0.05), both in its own modules and in modules of other cell types that correlated highly with them, with a Pearson correlation above 0.8 (Figure 3D,E and Supplementary Figs 8 to 24). We analyzed the tissue networks in the same way, comparing each module with the modules of the other tissues (Figure 3B,F–H and Supplementary Figs 25 to 45).

**Figure 3.**
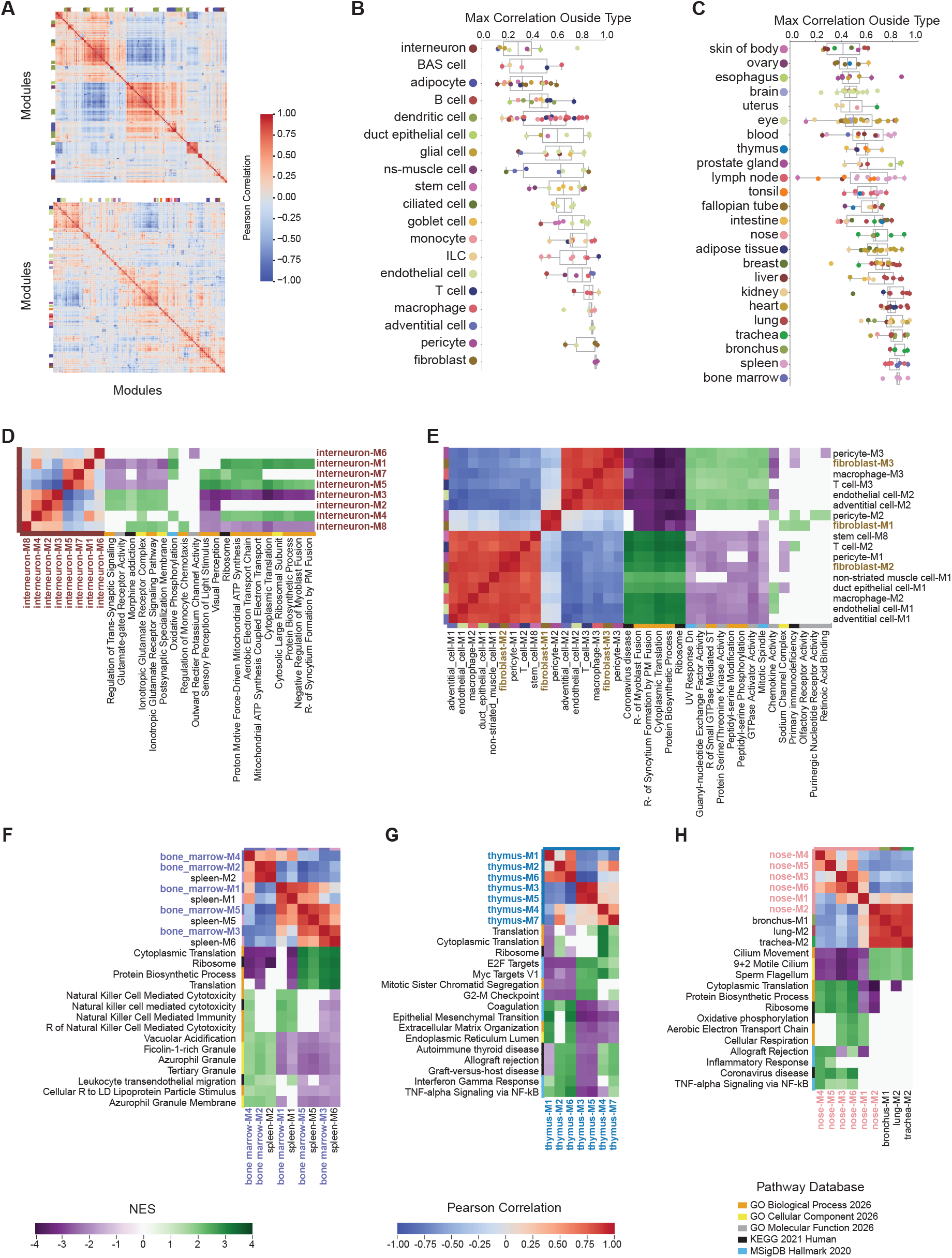
Specificity and pathway enrichment of hdWGCNA modules. **(A)** Pearson correlations between the eigengene-based connectivity (kME) scores of all pairs of modules. Top, the 153 modules of the networks built for 19 cell types. Bottom, the 249 modules of the networks built for 24 tissues. Colored bars at the edges mark runs of three or more modules from the same cell type or tissue. **(B)** Each point shows the highest correlation of a module with any module from another cell type (left) or tissue (right). Low values mark modules specific to their cell type or tissue, and high values modules shared with others. Colors give the cell type or tissue of the module it correlates with most highly. **(D, E)** Modules of interneurons (D) and fibroblasts (E), together with the modules of other cell types that correlate with one of them above 0.8. Shown are the Pearson correlations of their kME scores, as in (A) and the normalized enrichment scores (NES) from gene set enrichment analysis of the significantly enriched pathways (adjusted *p* < 0.05). **(F–H)** Modules of bone marrow (F), thymus (G) and nose (H), together with the modules of other tissues that correlate with one of them above 0.8, shown as in (D, E) with the kME correlations and the NES. The other cell types and tissues are shown in Supplementary Figs 8 to 24 and Supplementary Figs 25 to 45.

Interneurons had the most cell type-specific modules, with a median maximum correlation of 0.29 to modules outside their cell type, followed by biogenic amine secreting cells (0.32), adipocytes (0.33), lymphocytes of B lineage (0.49) and dendritic cells (0.56, Figure 3B). Interneuron modules were enriched for neuronal terms such as regulation of trans-synaptic signaling and visual perception (GO) and morphine addiction (KEGG, Figure 3D). Adipocyte modules were just as distinct, and none correlated highly with a module from another cell type. Two of them, M2 and M14, were enriched for lipid metabolism, including the GO molecular functions triacylglycerol lipase activity and acylglycerol O-acyltransferase activity and the KEGG pathways regulation of lipolysis in adipocytes and glycerolipid metabolism (Supplementary Fig 8). The 27 dendritic cell modules correlated highly only with modules of other immune cells, T cells and macrophages, and none of the 12 modules of lymphocytes of B lineage correlated highly with a module of another cell type. Modules of both were enriched for TNF-alpha signaling via NF-kB (MSigDB Hallmark), and dendritic cell modules also for JAK-STAT signaling and B and T cell receptor signaling (GO, Supplementary Figs 12 and 18). Fibroblasts formed only three modules, the second fewest after adventitial cells (two, Supplementary Fig 9). Two of them correlated highly with modules from many other cell types, while the third correlated highly only with a pericyte module (Figure 3E). Both fibroblasts and pericytes are stromal cells, but the enrichment of this module did not point to a shared function. The pseudobulk analysis, in contrast, did find a shared stromal function, as fibroblasts and related stromal cells shared a gene program for elastic fiber assembly across 10 tissues (cluster 12).

Among the networks built for each tissue, the median maximum correlation with modules from other tissues was lowest in skin (0.41), ovary (0.45), esophagus (0.45), brain (0.46) and uterus (0.47, Figure 3B). None of the eight skin modules correlated highly with a module from another tissue, and they were enriched for retinol metabolism (KEGG) and genes downregulated after UV exposure (MSigDB Hallmark, Supplementary Fig 41). The similarly specific ovary modules were enriched for blood vessel morphogenesis (GO), in line with endothelial cells and pericytes being the only cell-tissue types in the ovary with enough cells, but also for immune terms such as interferon alpha response (MSigDB Hallmark) and antigen presentation (GO, Supplementary Fig 39). The esophagus had modules with close matches in other tissues, but the two without were enriched for regulation of muscle contraction and the actin cytoskeleton (GO, Supplementary Fig 30). As in the skin, no brain module correlated highly with a module from another tissue, and brain modules were enriched for myelination and synapse assembly (GO, Supplementary Fig 27). The four uterus modules had no close match either, and one of them was enriched for cilium movement (GO), which reflects the ciliated cells of the uterus (Supplementary Fig 45).

In contrast, bone marrow had the highest median maximum correlation of all tissues of 0.84 (Figure 3B), but its modules correlated highly only with modules of the spleen. They were enriched for immune cell functions such as natural killer cell mediated cytotoxicity (GO, KEGG), azurophil and ficolin-1-rich granules (GO) and leukocyte transendothelial migration (KEGG, Figure 3F).

The thymus is also a primary lymphoid organ but, unlike the bone marrow, had no module that correlated highly with a module from another tissue. Thymus modules were enriched for cell division, with E2F targets, MYC targets and the G2-M checkpoint (MSigDB Hallmark), which matches the proliferation of maturing T cells in the thymus, and for immune terms such as interferon gamma response and allograft rejection (MSigDB Hallmark) and autoimmune thyroid disease (KEGG, Figure 3G). Combining these distinct patterns, the nose formed modules of its own, enriched for oxidative phosphorylation (KEGG), inflammatory response (MSigDB Hallmark) and coronavirus disease (KEGG), and shared others with the related respiratory tissues bronchus, lung and trachea (Figure 3H).

At the network level, the most cell type-specific modules thus came from cell types with specialized functions such as adipocytes and interneurons, and the most tissue-specific modules from tissues such as skin. Genes for specialized functions, such as lipid metabolism in adipocytes, synaptic signaling in interneurons and retinol metabolism in the skin, formed modules without a close counterpart elsewhere, whereas the equally specific ovary modules had no clear function.

### Cell types keep their identity across tissues

Pseudobulk gene signatures and co-expression modules capture sets of genes that are expressed or regulated together, but not the overall transcriptional identity of a cell. We compared this identity by asking two questions: can a cell type be recognized across tissues, and can a tissue be recognized across its cell types? For the first, MetaNeighbor treated tissues as studies and cell types as labels (Figure 4A). For the second, we swapped the roles, so that cell types became the studies and tissues the labels (Figure 4B). We ran both analyses on the MetaNeighbor dataset of 710,658 cells in 279 cell-tissue types from 36 cell types and 31 tissues, each with at least 100 cells and filtered as for hdWGCNA. Both result in AUROC matrices with one row and one column for each cell-tissue type.

**Figure 4.**
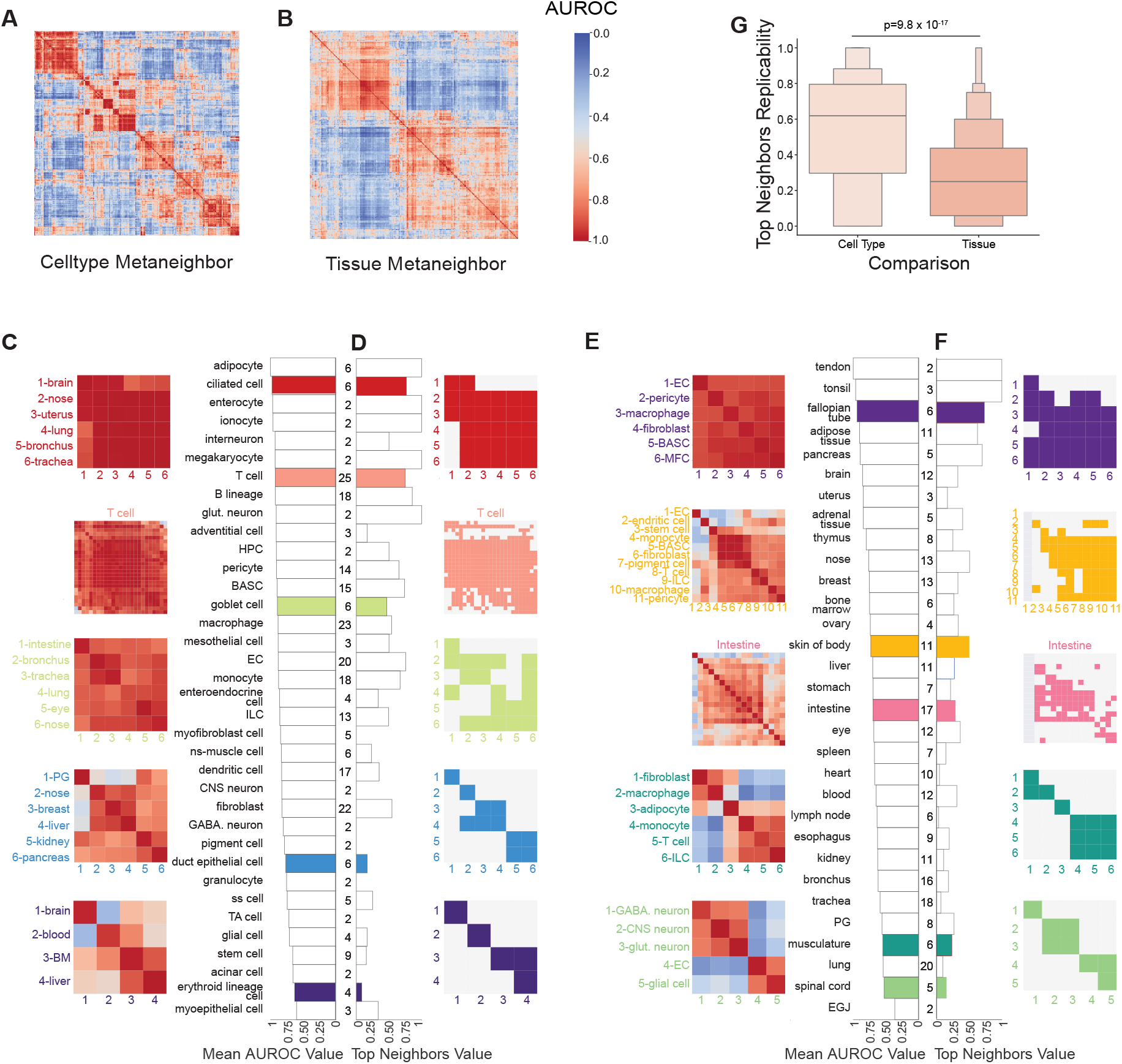
Replicability of Cell Type and Tissue Signatures with MetaNeighbor. **(A)** Cell type MetaNeighbor AUROC matrix. AUROC values indicate the similarity of cell types across different tissues. Rows and columns of this matrix correspond to cell-tissue types. **(B)** Tissue MetaNeighbor AUROC matrix. AUROC values indicate the similarity of tissue signatures across different cell types. Rows and columns of this matrix also correspond to cell-tissue types. **(C)** Cell type AUROC slices. Bars show the mean AUROC value within each cell type for the cell type AUROC matrix. Heatmaps show, for example cell types, the slice of the AUROC matrix that holds the comparisons among the tissues a cell type occurs in. **(D)** Cell type Top Neighbors. Bars show the value of the Top Neighbors replicability statistic for each cell type, obtained by taking the mean of Top Neighbors binarizations of the cell type slices (ordered as in C by mean AUROC value). Numbers indicate the number of tissues a cell type occurs in. Binary heatmaps show examples of Top Neighbors binarization of cell type AUROC slices, where the mean value of the heatmap, excluding the diagonal, corresponds to the Top Neighbors value. **(E)** Tissue AUROC slices. Bars show the mean AUROC value within each tissue for the tissue AUROC matrix. Heatmaps show, for example tissues, the slice of the AUROC matrix that holds the comparisons among the cell types of a tissue. **(F)** Tissue Top Neighbors. Bars show the value of the Top Neighbors replicability statistic for each tissue (ordered as in E by mean AUROC value). Numbers indicate the number of cell types per tissue. Heatmaps show examples of Top Neighbors binarization of each tissue. **(G)** Comparison of cell type and tissue replicability. Distribution of the Top Neighbors statistic for each cell-tissue type for both cell type and tissue MetaNeighbor.

We summarized these matrices with two statistics, computed for each cell type across its tissues and for each tissue across its cell types. The mean AUROC is the mean of the slice of a cell type or tissue, that is, of the AUROC values with which its cell-tissue types recognize each other against all other cell-tissue types (Figure 4C,E). Top Neighbors, a statistic we introduce here, measures how often they are among each other’s highest AUROC values (Figure 4D,F). Consider a cell type found in five tissues. If it is recognized across tissues, each of its five cell-tissue types should match the other four better than any other cell-tissue type in the dataset. For each of the five, we therefore marked its five highest AUROC values, which ideally are its match with itself and with the other four. Top Neighbors is the fraction of the 20 comparisons among the five cell-tissue types that were marked. It is 1 when every cell-tissue type finds all the others among its closest matches, and 0 when it finds none of them. A cell type can have a high mean AUROC and still a Top Neighbors value of 0 if its cell-tissue types match other cell types better than they match each other. Acinar cells and pigment cells, for example, had mean AUROC values of 0.65 and 0.78 but Top Neighbors values of 0, whereas ciliated cells had both a high mean AUROC (0.97) and a high Top Neighbors value (0.77). Because both analyses contain the same cell-tissue types, the values per cell-tissue type compare cell type and tissue replicability directly.

Cell types replicated significantly better across tissues than tissue signatures did across cell types (Figure 4G). The median Top Neighbors value per cell-tissue type was 0.62 for cell types and 0.25 for tissues (Wilcoxon signed-rank *p* = 9.8 × 10^−17^). For both, values spanned the full range from 0 to 1.

Cell types that shared gene programs across tissues in the pseudobulk analyses also kept their overall identity. Enterocytes, adipocytes, ionocytes and glutamatergic neurons replicated perfectly, with Top Neighbors values of 1. Endothelial cells (0.76) and ciliated cells (0.77) also replicated well, in line with the programs they shared across tissues at the gene level (Figure 2C). Ciliated cells replicated in all their tissues except the brain, the only one of their tissues without their gene program for cilium movement. Adipocytes also had the highest mean AUROC of all cell types (1.00). Their co-expression modules had no close match in other cell types, so their specialized lipid metabolism held at the network level as well as in their overall identity.

Blood and immune cells shared gene programs by lineage, but their overall identity replicated unevenly (Figure 4D). Megakaryocytes (Top Neighbors value 1) and B cells (0.86) replicated well, whereas dendritic cells (0.35) and granulocytes (0) did not, although all of them circulate or migrate between tissues. Even cell types that shared a lineage program at the gene level differed, such as monocytes (0.67) and macrophages (0.54) or T cells (0.75) and innate lymphoid cells (0.49). The mean AUROC also separated dendritic cells (0.83) from lymphocytes of B lineage (0.92). This matches the co-expression networks, in which dendritic cell modules correlated highly with modules of T cells and macrophages, whereas no module of lymphocytes of B lineage had a close match in another cell type.

Interneurons, which had the most cell type-specific modules, had a high mean AUROC (0.93) but a Top Neighbors value of only 0.5. Brain interneurons matched eye interneurons best (AUROC 0.93), but eye interneurons matched enteroendocrine cells of the esophagogastric junction more closely (0.96), possibly through the secretory machinery they share with neurons [36, 37]. Central nervous system neurons, GABAergic neurons, pigment cells, myofibroblast cells, granulocytes, transit amplifying cells and acinar cells did not replicate across tissues, each with a Top Neighbors value of 0. Acinar and pigment cells each occur in only two tissues of the MetaNeighbor dataset, acinar cells in the pancreas and the nose and pigment cells in the eye and the skin. In the pancreas and the eye, each also had a gene program of its own. Their closest matches were other cell types, not the same cell type in the other tissue. Such low replicability fits cell types that specialize to their tissue.

Among tissues, tonsil and tendon replicated perfectly (Top Neighbors value 1), but contained only three and two cell types. Tissues with more cell types also replicated well, such as the fallopian tube (six cell types, Top Neighbors value 0.73, mean AUROC 0.93) and adipose tissue (11 cell types, Top Neighbors value 0.63, mean AUROC 0.90). The skin ranked seventh of the 31 tissues (Top Neighbors value 0.50), in line with its large tissue program at the gene level and with its co-expression modules, the most tissue-specific of all tissues. Heart (0.04), blood (0.31) and liver (0.27) also had tissue programs at the gene level but lower Top Neighbors values. These programs included only some of the cell types of each tissue and therefore do not mark an expression pattern of the whole tissue.

The mean AUROC of the thymus (0.80) was higher than that of the bone marrow (0.74) and the spleen (0.67). This matches the co-expression networks, in which thymus modules had no close match in other tissues, whereas bone marrow modules correlated highly with spleen modules. Likewise, the nose (0.76) had a higher mean AUROC than the bronchus (0.61), trachea (0.58) and lung (0.54), with which it shared modules.

At the cell level, as at the gene and network levels, cell type thus outweighed tissue. Cell types that shared a gene program across tissues also kept their identity across them. Cell types found in only a few tissues replicated poorly and may adapt to them. A tissue was recognized across its cell types mainly when most of them shared a gene program.

### Cell types stay replicable at coarser annotation

Because the cell type tree comes directly from the Cell Ontology, cells can be regrouped along any of its branches without repeating the harmonization. We can therefore move easily between levels of the tree, and we used this to ask two biological questions: do epithelial cells that derive from the same germ layer share gene signatures across tissues? And do cell types remain more replicable than tissues when we coarse-grain them to broader terms of the cell type tree (Figure 5)?

**Figure 5.**
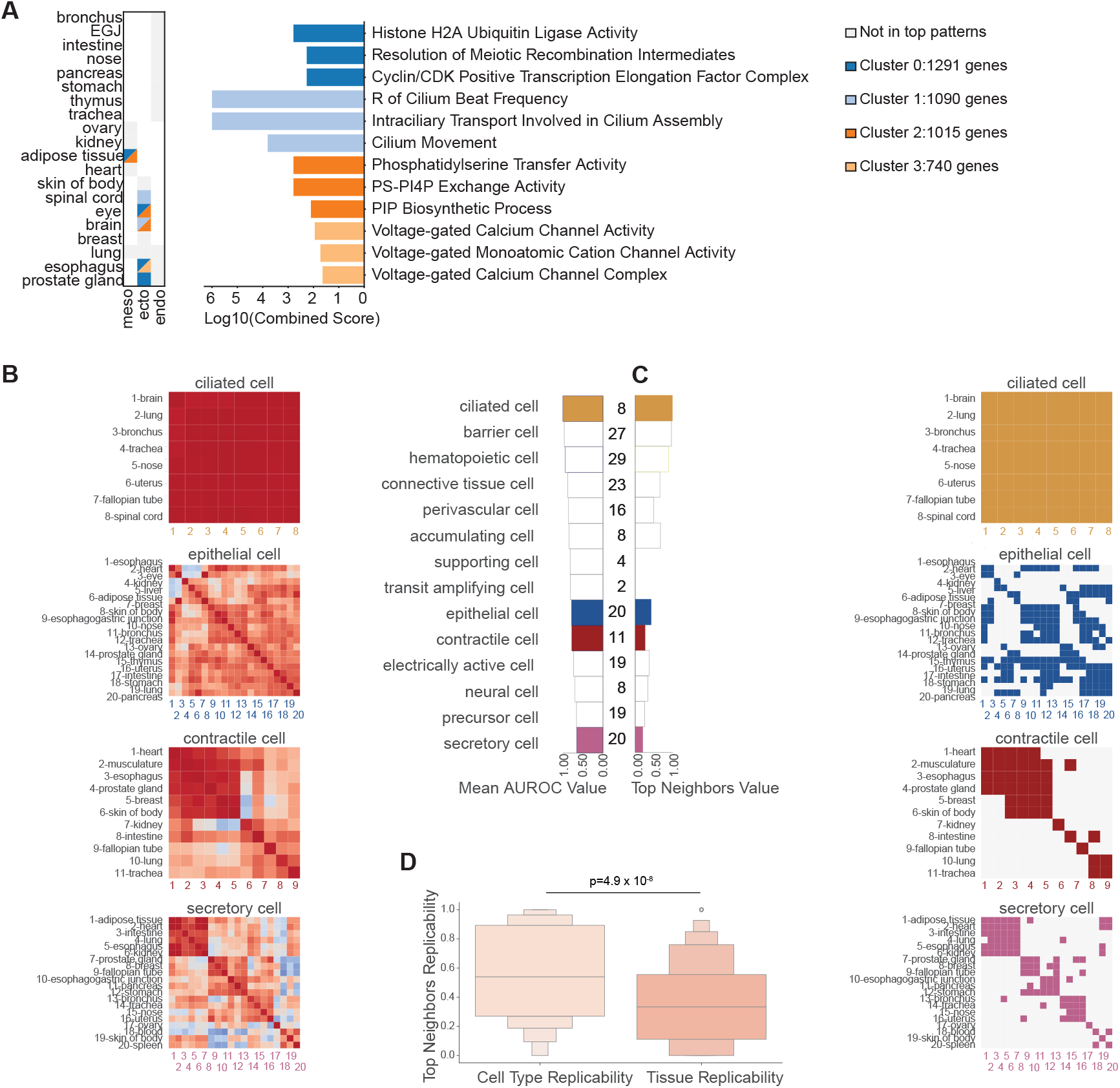
Gene programs and replicability at coarser levels of the cell type tree. **(A)** Gene clusters of epithelial cells grouped by germ layer. Squares are germ layer-tissue types on a grid of germ layers by tissues, colored by the largest gene clusters they express, and white squares are combinations without cells. As for the full dataset, only germ layer-tissue types with at least 50 cells are included, which leaves 20 of the 23 tissues. Bars show the Gene Ontology terms enriched in each cluster as the log_10_ Enrichr combined score, in the colors of the clusters on the grid. **(B)** Mean AUROC of each coarse cell type in the cell type AUROC matrix of the coarse-grained data, with the number of its tissues. Heatmaps show the AUROC values among the tissues of example coarse cell types. **(C)** Top Neighbors value of each coarse cell type, in the order of (B). Binary heatmaps mark the top neighbors in the slices of the example coarse cell types in (B). **(D)** Distribution of Top Neighbors values per coarse cell-tissue type for cell type and for tissue replicability.

To compare germ layers, we restricted the data to epithelial cells and grouped them by germ layer into endo-, meso- and ecto-epithelial cells (Supplementary Fig 46). This dataset comprised 89,494 cells from 102 datasets and 568 donors, with the three germ layers in 23 tissues forming 34 germ layer-tissue types (Supplementary Table 2). At the gene level, the largest binary patterns were shared by epithelial cells of the ectoderm across spinal cord, eye, brain, esophagus and prostate gland (Figure 5A). The four largest clusters contained between 740 and 1291 genes. Cluster 0, in four tissues, was enriched for chromatin modification and transcription elongation, and cluster 1 (1090 genes) for cilium movement. Clusters 2 and 3 were both enriched for voltage-gated calcium channels, cluster 2 in three tissues and cluster 3 (740 genes) in the esophagus only.

To coarse-grain cell types, we replaced every cell type with a broader term from the cell type tree, such as ‘epithelial cell’ or ‘contractile cell’ (Supplementary Fig 47). This dataset comprised 759,195 cells from 251 datasets and 3,370 donors, in 267 cell-tissue types from 23 coarse cell types and 33 tissues (Supplementary Table 2). Fewer annotations were too vague for a coarse cell type than for a harmonized one, so it kept 15 more datasets and one more tissue than the full dataset (Supplementary Table 1). After filtering for MetaNeighbor, 14 coarse cell types remained (Figure 5B). As in the full dataset, most cells in both datasets came from adults (92.6% and 88.5%) and were profiled with 10x 3’ chemistry (81.1% and 77.7%). Some cell types kept their original annotation, such as ‘ciliated cell’, which already sits at depth 1 of the cell type tree despite its specialized function. At the cell level, these coarse cell types were again more replicable across tissues than tissues were across cell types (Wilcoxon signed-rank *p* = 4.9 × 10^−8^, Figure 5D). Our main MetaNeighbor result therefore does not depend on the granularity of the cell type annotation. Ciliated cells were the most replicable coarse cell type, and every pair of their tissues was marked as top neighbors (Figure 5B,C). Even ‘connective tissue cell’, a very broad category, was similar across many tissues (mean AUROC 0.87, Top Neighbors value 0.66, Figure 5B,C).

Cell identity across tissues thus held at a coarser level of the cell type tree, where even connective tissue cells as one broad category were recognized across tissues. Epithelial cells of the same germ layer shared gene programs, but germ layer coincides partly with tissue and with cell types such as ciliated cells, so these programs do not yet show a shared developmental origin.

## Discussion

We developed a framework for quantitative comparisons of cell types and tissues across consortium-scale single-cell data. Within this framework, we first derived cell type and tissue trees from their ontologies to harmonize annotations across hundreds of datasets at chosen levels of granularity. We then determined the number of cells each analysis needs for reproducible results, which makes atlas-scale comparisons feasible with standard tools. Applying this framework to the large standardized collection of human single-cell data in the CELLxGENE Census [30], we showed that a cell type is more consistent across tissues than a tissue is across its cell types. We measured this for the expression of single genes, for co-expression networks and for the identity of cells across up to 58 cell types and 32 tissues. Cell types carried the programs for their specialized functions across tissues, such as cilium movement in ciliated cells and lipid metabolism in adipocytes, whereas programs shared by the cell types of one tissue were rare, and only those in the heart and blood were enriched for functions of their tissue, sarcomere organization and megakaryocyte differentiation. Because the cell type tree comes directly from the Cell Ontology, the same cells can be regrouped at broader levels without new annotation, which makes it easy to address different biological questions, such as whether epithelial cells from the same germ layer share gene programs across tissues.

Our results fit a hierarchical model of gene regulation, in which a cell type program persists across tissues and the tissue adds programs on top of it. The model was proposed for tissue-resident macrophages, which share a common set of enhancers across tissues and gain tissue-specific enhancers from their local environment [2, 3]. Tissue-resident memory and regulatory T cells [13, 14, 38–42], endothelial cells [18, 43, 44], mast cells [16, 45], NK cells [15] and fibroblasts and smooth muscle cells [19, 20, 46] also combine a core program with tissue-specific ones when each is followed across tissues. By comparing many cell types within the same tissues, we could ask the reverse question, whether a tissue imprints a common program on its different cell types. A cell type can form tissue-specific subclusters [21] and still be recognized across tissues, so tissue imprinting and a shared identity do not exclude each other. In our analyses, even endothelial cells and macrophages, two cell types known for strong tissue imprinting, kept a shared core across tissues, as endothelial cells replicated well and macrophages shared a lineage program with monocytes. Innate lymphoid cells and granulocytes, in contrast, replicated less well across tissues than most cell types, in line with their known adaptation to the tissue they reside in or enter [17, 47].

Adaptation of single cell types to their tissue may also explain why tissue programs were rare. Macrophages answer the signals of each tissue with their own combination of transcription factors [3]. Other cell types that respond in the same way would form programs that belong to single cell-tissue types rather than to whole tissues. At the gene level, we found such programs restricted to a single cell-tissue type, for example in sebaceous gland cells of the skin and acinar cells of the pancreas. Although its sebaceous gland cells had their own program, the skin as a whole had the largest tissue program and the most tissue-specific co-expression modules. Similar programs shared by the cell types of an organ have been found in the regulation of immune genes across mouse organs [23] and in the chromatin accessibility of broadly distributed fetal cell types [22]. Among the lymphoid organs in our analyses, the bone marrow and the spleen, which host similar immune cells, shared co-expression modules for immune functions such as natural killer cell mediated cytotoxicity. In contrast, the cell types of the thymus shared a signature that set them apart from the same cell types in other tissues, and none of its co-expression modules had a close match in another tissue. To educate developing T cells, thymic epithelial cells express most protein-coding genes, including genes otherwise restricted to peripheral tissues [48, 49], and this promiscuous gene expression may explain why thymic cell types shared a signature found in no other tissue. Tissues at the junction of two organs may mix the signatures of both. For instance, the cell types of the esophagogastric junction, at the transition between esophagus and stomach, each resembled cell types of other tissues more than they resembled one another.

The resolution of the annotation also affects how well a cell type replicates across tissues. The depth of a term in the Cell Ontology does not reflect its granularity, as the specialized ‘ciliated cell’ and the broad ‘hematopoietic cell’ both sit at depth 1. We therefore chose the 62 harmonized cell types by hand on the cell type tree, at a granularity closer to the 38 broad types of Tabula Sapiens 2.0 than to its 182 cell types [27]. Labels that are too coarse could explain why central nervous system neurons and dendritic cells replicated poorly. Each of these labels covers several distinct cell types, such as neurons of many subtypes or conventional and plasmacytoid dendritic cells, which need not match one another across tissues. Fibroblasts include universal subtypes as well as tissue-specialized ones [19, 50], so a single label may mix them, which could also explain why fibroblasts formed only three co-expression modules. Coarse-graining is further limited by broad Cell Ontology terms that are defined by a vague shared property rather than by lineage or function. ‘Stuff accumulating cell’, for example, groups adipocytes, pigment cells and crystallin accumulating cells, so coarse-graining to this term joins cell types with little in common.

Beyond harmonizing the annotations, we determined how many cells each analysis needs and found that less than a tenth of the Census was enough for all three levels of biological organization while keeping nearly all of its datasets, donors, cell types and tissues. The number of cells needed per cell-tissue type, however, differed 40-fold between methods. Pseudobulk, which sums expression over cells and is the most reliable approach for differential expression between conditions [51], needed few cells. Co-expression networks needed far more, because correlations between genes are hard to estimate in sparse single-cell data [52, 53]. Atlas-scale analyses can therefore use subsamples matched to the method instead of the full data, similar to power analyses that weigh the number of cells against the number of samples when designing single-cell experiments [54]. Single-cell foundation models also reach a performance plateau with a fraction of the available pre-training data [55].

Because the subsample keeps nearly all datasets of the Census, it also keeps their technical differences. Tissue often coincides with dataset in CELLxGENE, so batch effects would inflate tissue replicability, and the better replicability of cell types across tissues than of tissues across cell types is likely conservative. A batch effect can, however, appear as a tissue program at the gene level. Ambient RNA can create a tissue program in the same way, when an abundant cell type releases RNA that contaminates the other cells of its tissue [56, 57]. In our analyses, endothelial and duct epithelial cells of the liver shared a program of hepatocyte fatty acid enzymes, which may come from ambient hepatocyte RNA. Endothelial and erythroid lineage cells shared a program in 13 tissues, possibly from ambient blood RNA or a common origin in hemogenic endothelium (reviewed in ref. 58). Tissue networks pool all cell types of a tissue, so modules of a cell type found only in that tissue, such as keratinocytes in the skin, appear tissue-specific and may contribute to the specificity of the skin modules. Replicability is easier to reach for a tissue with few cell types or a cell type found in few tissues. We guarded against this by defining both Top Neighbors and the gene programs relative to the number of cell-tissue types involved. Finally, differences in sample preparation and dissociation protocols can bias cell type proportions and lose rare populations [59]. Because dissociation can induce the same stress genes in many cell types [60], it could also create programs shared across cell types, although none of the programs we found at our level of granularity pointed to a stress response.

Future work can extend our framework beyond the healthy tissues we selected. We chose primary cells from non-diseased donors so that the tissue would be the main microenvironment. Our analyses therefore capture tissue programs but not programs that depend on other signals such as inflammation. Inflammatory stimuli act mostly through pre-existing enhancers and can unveil latent ones [6, 7, 11], and they leave a memory in the chromatin of epithelial stem cells [8, 61] (reviewed in ref. 62). With this framework, we can extend the analysis to the disease states in CELLxGENE, which would add a further level to each cell-tissue type. Developmental stage and species could each add a level in the same way. The fetal data in CELLxGENE would let us follow when cell type and tissue programs arise during development. The Cell Ontology and UBERON also cover mouse, so the same harmonization would let us test whether the cell type and tissue programs we found in human cells are conserved in mouse. Harmonized atlases thus make it possible to compare how cell type, tissue, disease and development shape gene expression across the body.

## Methods

### Software and code

We wrote the analysis code in R (v4.2.0 or later) and Python (v3.11 or later) and ran all analyses in a snakemake (v7.25.0) pipeline. The code will be available on GitHub at time of publication. Python analyses used `numpy` (v2.2.5), `pandas` (v2.3.0), `anndata` (v0.11.4), `scanpy` (v1.11.2), `matplotlib` (v3.10.6) and `seaborn` (v0.13.2).

### CELLxGENE data processing

#### Ontology-based harmonization of cell types and tissues

We built a directed acyclic graph (DAG), a `networkx` (v3.5) ontology graph, of the annotated cell types (data column: `cell_type_ontology_term_id`) from the Cell Ontology [31] (version 2024-08-16) with `nxontology` (v0.5.0), rooted at the term ‘cell’ (CL:0000000), and retrieved term names with `pronto` (v2.7.0). Many terms in the DAG have several parents, so it is ambiguous which broader term a cell type belongs to. We first removed all edges except those to the parents with the greatest depth, where the depth of a term is the length of its longest path to the root. We then resolved the remaining cases of multiple inheritance by hand, aiming to minimize the tissue specificity of cell types, which turned the DAG into a preliminary tree. On this tree, we manually selected the final annotation for each term. Some final annotations were ancestors of a term in the DAG but not in the preliminary tree. For these terms, we edited the tree automatically, using only edges present in the DAG and choosing paths that first maximized path length and then minimized the deviation from the preliminary tree, so that each term descended from its final annotation. We assigned every cell type in CELLxGENE to the final annotation it descended from. Cell types annotated only with terms above the final annotations were too vague, and we marked them as ‘qc_fail’. The final cell type tree contained 77 final annotations.

We harmonized tissues in the same way. We built a DAG of UBERON [32] terms from version 5.2.0 of the CELLxGENE schema, which corresponds to UBERON version 2024-08-07, with `cellxgene-ontology-guide` (v1.4.2), rooted at the term ‘anatomical entity’ (UBERON:0001062). We added one edge that is missing from this UBERON version, which makes ‘White Matter of the Cerebellum’ a child of ‘Cerebellum’. To set the tissue granularity and simplify manual annotation, we started from a list of 22 organ terms provided by CELLxGENE. For tissues that did not descend from any of these organs, we selected an ancestor of approximately organ-level granularity. We merged one organ on the list, ‘tongue’, into the more general ‘mouth’ to include tissues that did not descend from other organs on the list. As for cell types, we kept only the edges to the parents with the greatest depth and resolved tissues that still descended from several final annotations by hand. We then resolved all remaining multiple inheritance by hand into a preliminary tree and edited it automatically so that each tissue descended from its final annotation. We marked vague tissues as ‘qc_fail’. The final tissue tree contained 43 final annotations.

#### Data selection and quality control

CZ CELLxGENE collects and curates single-cell transcriptomic datasets and requires their metadata on genes, cells, assays and donors to follow a common schema [30]. For human, the CELLxGENE Census (version 2025-01-30) contains non-spatial single-cell RNA-seq data from 479 datasets with 61,888 genes and 62,634,126 cells. Before downloading any data, we queried the cell-level metadata through the Census API [30] and kept cells that i) were not duplicates, ii) were profiled with 10x 3’ transcription profiling (10x 3’ v1, 10x 3’ v2, 10x 3’ v3) and 10x 5’ transcription profiling (10x 5’ v1 or 10x 5’ v2), iii) came from non-diseased donors, iv) were primary cells, v) came from donors of known developmental stage and vi) expressed at least 200 genes. These filters retained 715 of the 793 cell types and 276 of the 365 tissues in the Census. We then removed empty droplets and doublets with `cellnexuspy` (v2.3.0), which limited the data to cells in the CellNexus release at the time of study, and removed cells with high mitochondrial counts based on an outlier identification strategy performed per sample and cell type as described in [63]. Finally, we removed cells whose cell type or tissue was marked as ‘qc_fail’ during harmonization. The final dataset contained 62 harmonized cell types and 32 harmonized tissues, drawn from 297 of the original cell types and 132 of the original tissues. We subsetted the cell type and tissue trees to the same cell types and tissues.

### Subsampling

#### Download of subsamples

We drew subsamples for testing sample sizes from CELLxGENE with the filters described above, using `cellxgene-census` (v1.17.0), `somacore` (v1.0.28) and `tiledbsoma` (v1.16.2) and Census version 2025-01-30. For pseudobulk and MetaNeighbor, we tested 5, 10, 20, 50, 100, 200, 500, 1000, 2000, 5000 and 10000 cells per cell-tissue type and drew 10 independent random subsamples at each size. Because hdWGCNA is computationally intensive, we tested only 500, 1000, 2000 and 3000 cells, with 5 independent random subsamples at each size.

#### Evaluation of sample sizes

At each tested sample size, we ran each analysis on every subsample and compared the outputs of all pairs of subsamples. The mean pairwise similarity measured how consistent the analysis was at that sample size, and we used it to set the minimum number of cells per cell-tissue type for each analysis and one maximum for the full dataset. The similarity measure for each analysis is described in its section below.

#### Download of the full dataset

Based on the sample sizes, we drew a random subset of up to 5000 cells per cell-tissue type from CELLxGENE by their `soma_joinid` and downloaded their gene expression data through the Census API. The final dataset contained 782,356 cells with 61,888 genes in 402 cell-tissue types from 32 tissues and 62 cell types.

### Pseudobulk binary patterns

#### Pseudobulk profiles

We summed the expression of each cell-tissue type (scanpy.get.aggregate) into a pseudobulk profile and normalized each profile to a total of 10,000 with `scanpy.pp.normalize_total`.

#### Pseudobulk sample size

For each subsample, we computed pseudobulk profiles, which gave 10 replicate profiles per sample size and cell-tissue type. The mean pairwise *r*^2^ between these replicates scored how consistent a cell-tissue type was at a given sample size, and the mean of these scores summarized the consistency of pseudobulk analysis at that sample size. We selected a minimum sample size of 50 cells (mean *r*^2^ = 0.962). At the maximum of 5000 cells, the mean *r*^2^ was 0.999.

#### Pseudobulk binary patterns analysis

We removed cell-tissue types with fewer than 50 cells from the full dataset and computed pseudobulk profiles of the remaining cell-tissue types as above. We kept the protein-coding genes in Ensembl Release 115 via `pyensembl` (v2.10.1) and removed mitochondrial genes. We then normalized the expression a second time to a sum of 10,000 for each cell-tissue type (counts per 10k, CP10k), removed genes which were not expressed at a level greater than 1 CP10k for any cell-tissue type and binarized the expression of each gene at a threshold of its mean across all cell-tissue types plus two standard deviations. We clustered the genes of the binary matrix by hierarchical clustering with average linkage (`scipy.cluster.hierarchy`) and the Dice distance and cut the tree at a maximum pairwise distance for genes within a cluster of 0.5 (scipy v1.8.8). We assigned a cell-tissue type to a gene cluster if it expressed more than half of the genes in the cluster. We classified clusters with a single cell-tissue type separately. We called each other cluster a cell type cluster if more than half of its cell-tissue types belonged to one cell type, and a tissue cluster if more than half belonged to one tissue. Clusters that met both criteria formed their own category, and the remaining clusters were classed as other. We showed the 18 largest clusters, the most that could be displayed with no cell-tissue type in more than two of them, on a grid of cell types by tissues, in which each square is a cell-tissue type and white squares mark cell-tissue types absent from the dataset. Finally, we tested each cluster for enriched GO terms with the `enrichr` function of `gseapy` (v1.3.1) and the 2026 GO Biological Process, GO Cellular Component and GO Molecular Function libraries, using all genes in the binary matrix as the background, and considered terms with an adjusted *p* < 0.05 significant. We ranked significant terms by their Enrichr combined score, which we capped at 10^6^ for display.

### hdWGCNA network construction

#### Network construction

We used `hdWGCNA` (commit 0aad03c of https://github.com/smorabit/hdWGCNA/) with Seurat (v5.0.3) and `WGCNA` (v1.73) and built networks at three levels, for each cell type, each tissue, and each cell-tissue type. From the data downloaded from CELLxGENE, we removed cell-tissue types with fewer than 2000 cells and cells expressing fewer than 200 genes, kept the protein-coding genes in Ensembl Release 115 and split the data into one dataset per cell type, tissue and cell-tissue type.

For each dataset, we normalized and scaled the raw counts with the Seurat functions `NormalizeData` and `ScaleData`, ran a PCA on all genes and used all 20,057 protein-coding genes for network construction. We grouped cells into metacells on the PCA embeddings with `MetacellsByGroups` (*k* = 25, at most 10 shared cells between metacells), without merging cells from different cell-tissue types, and normalized the metacells with `NormalizeMetacells`. We selected the expression data of all cells, grouped by cell-tissue type, with `SetDatExpr`. `TestSoftPower` determined the lowest soft power that gave a scale-free topology for a signed network, and `ConstructNetwork` built the network with this soft power and the default minimum module size of 50 genes. We computed module eigengenes with `ModuleEigengenes` and module connectivity with `ModuleConnectivity`, both grouped by cell-tissue type.

#### Failure modes

Our pipeline checked for several ways in which `hdWGCNA` can fail. `TestSoftPower` selects the soft power to which all edge weights are raised to give a network with scale-free topology. When no reasonable soft power achieves this, it returns an infinite or invalid value. The WGCNA dependency can also raise an error, sometimes at lower sample sizes. Finally, hdWGCNA fails if it can construct only one module, which we did not track in the sample size analysis.

#### hdWGCNA sample size

For each subsample, we restricted the data to cell types present in at least two tissues and tissues containing at least two cell types and built a network for each cell type and each tissue. We compared the networks of all pairs among the 5 subsamples by module preservation. Module preservation is not symmetric, so we compared each pair in both directions. We projected the modules of a query network onto a reference network with `ProjectModules`. Projecting modules allows a module from one dataset, the reference, to be used in a new dataset, the query, without running a full WGCNA pipeline on the new dataset. The modules in the reference are used to calculate module eigengenes, which are the first principal component of a module’s expression matrix, for the query dataset. Having projected the modules, next we tested their preservation with `ModulePreservation`, using the summary *Z*-score as the measure and *Z* > 10 to mark a highly preserved module. We averaged the fraction of highly preserved modules over all pairwise comparisons between subsamples and over all networks of a level (cell types, tissues or cell-tissue types), and used a cutoff of 0.95 on this mean to set the sample size. We selected a minimum sample size of 2000 cells, at which the mean fraction of highly preserved modules was 0.951 for cell types and 0.967 for tissues. However for networks constructed for single cell-tissue types and for the sample sizes tested, none yielded a mean fraction of highly preserved modules above 0.95, with the highest value of 0.864 achieved at 3000 cells per cell-tissue type. Because of this hdWGCNA analysis results ae not reported for individual cell-tissue types.

#### hdWGCNA analysis

At a minimum of 2000 cells per cell-tissue type, the dataset comprised 19 cell types, 24 tissues and 120 cell-tissue types. We built a network for each cell type and each tissue as described above and checked for networks without modules. For each module, we took the eigengene-based connectivity (kME) of every gene, the correlation of its expression with the module eigengene, which is the first principal component of the module’s genes. kME scores reflecting how strongly a gene belongs to the module were calculated using `ModuleConnectivity`. To interpret the modules, we ran gene set enrichment analysis on the genes ranked by kME with the prerank function of gseapy (v1.3.1) and the GO Biological Process 2026, GO Cellular Component 2026, GO Molecular Function 2026, KEGG 2021 Human and MSigDB Hallmark 2020 libraries. To compare modules between cell types, we calculated the Pearson correlations between the kME values of all pairs of modules across cell types. For each module, we took its highest correlation with a module from another cell type as its maximum correlation outside its cell type. We compared modules between tissues in the same way.

### MetaNeighbor analysis

#### Running MetaNeighbor

We ran MetaNeighbor with the `MetaNeighborUS` function of `pyMetaNeighbor` (v1.0.0) [35]. MetaNeighbor holds out one study at a time and predicts the identity of the held-out cells from their correlations with the cells of the remaining studies. For every pair of labels from different studies, it returns an AUROC, the probability that the cells of one label rank the cells of the other as more similar to themselves than all other cells in that study. Values near 1 indicate high similarity and values near 0 dissimilarity. Before running MetaNeighbor, we normalized the raw counts with `scanpy.pp.normalize_total` and log(1 + *x*)-transformed them with scanpy.

#### MetaNeighbor sample size

For each subsample, we computed a MetaNeighbor AUROC matrix with tissues as studies and cell types as labels. At each sample size, we turned each of the 10 AUROC matrices into a single vector, calculated the *r*^2^ between all pairs of vectors and took their mean as the consistency of MetaNeighbor at that sample size. We selected a minimum sample size of 100 cells (mean *r*^2^ = 0.969).

#### MetaNeighbor replicability analysis

We removed cell-tissue types with fewer than 100 cells from the full dataset and kept cell types present in at least two tissues and tissues containing at least two cell types, because MetaNeighbor requires every study to contain at least two labels. For cell type replicability, we used tissues as studies and cell types as labels. For tissue replicability, we swapped the roles. To avoid bias from class imbalance between cell-tissue types of different sizes, we computed the AUROC matrices for 1000 independent subsamples of 100 cells per cell-tissue type and averaged them. These subsamples were drawn from the full dataset and are independent of the subsamples used to determine the sample size. For each cell type, we took the slice of the cell type AUROC matrix that holds the comparisons among its cell-tissue types and computed its mean AUROC over the comparisons between different cell-tissue types, excluding the self-matches. We computed the mean AUROC of each tissue from the tissue AUROC matrix in the same way.

#### Top Neighbors

For a cell type found in *n* tissues, we binarized the AUROC matrix by marking the *n* highest AUROC values of each of its *n* cell-tissue types, including the match of each cell-tissue type with itself. Top Neighbors is the fraction of the *n*(*n* − 1) comparisons between different cell-tissue types that were marked, which excludes the self-matches. For each cell-tissue type on its own, it is the fraction of its *n* − 1 comparisons that were marked. We computed Top Neighbors for each tissue across its cell types in the same way.

### Coarse-graining

#### Epithelial cells by germ layer

We restricted the full dataset to epithelial cells, that is, all final annotations that descend from ‘epithelial cell’ (CL:0000066) in the cell type tree, and grouped them by the germ layer they derive from, endoderm, mesoderm or ectoderm, corresponding to the Cell Ontology terms ‘endo-epithelial cell’ (CL:0002076), ‘meso-epithelial cell’ (CL:0002078) and ‘ecto-epithelial cell’ (CL:0002077) (Supplementary Fig 46). Each combination of a germ layer and a tissue formed a coarse cell-tissue type. On these coarse cell-tissue types, we repeated the pseudobulk binary pattern analysis as described above. Due to the smaller number of cell-tissue types, we set the threshold at 1 standard deviation.

#### Higher levels of the cell type tree

We annotated each cell with its ancestor at depth 1 of the cell type tree, the coarsest level of cell types, for example ‘ciliated cell’, ‘epithelial cell’ or ‘contractile cell’ (Supplementary Fig 47), yielding 23 coarse cell types. With these coarse cell types, we repeated the MetaNeighbor replicability and Top Neighbors analyses as described above.

## Author contributions

DP, SRC and HVM conceptualized the work, supported by RKP; DP conducted the formal analyses, supported by SRC and MS; DP and HVM wrote the original draft; all authors reviewed & edited the final draft; SRC and HVM supervised the work.

## Data availability

Data will be available on Zenodo at time of publication.

