## Supplementary Figures for "Cell type identity across human tissues at the gene, network and cell level"

**Supplementary Table 1. Donor and dataset metadata.** Numbers of cells, datasets and donors in the CELLxGENE Census after filtering and quality control, and in the downsampled dataset of up to 5000 cells per cell-tissue type used for all analyses. A donor that contributed to several datasets is counted once per dataset. Age groups are infant (younger than 1 year), child (1 to 4 years), juvenile (5 to 14 years) and adult (15 years or older). The CELLxGENE terms ‘pediatric stage’ and ‘postnatal stage’ are too general for these groups and are listed separately. Percentages are relative to the total number of cells or donors in each dataset.

| | After quality control | | Downsampled | |
| --- | --- | --- | --- | --- |
| | $n$ | % | $n$ | % |
| **Overview** | | | | |
| Cells | 8,181,466 | | 782,356 | |
| Datasets | 236 | | 236 | |
| Donors | 3,433 | | 3,373 | |
| Cell types (CELLxGENE) | 297 | | 292 | |
| Tissues (CELLxGENE) | 132 | | 132 | |
| Harmonized cell types | 62 | | 62 | |
| Harmonized tissues | 32 | | 32 | |
| **Cells by sex** | | | | |
| female | 4,128,002 | 50.5 | 386,944 | 49.5 |
| male | 3,941,191 | 48.2 | 387,196 | 49.5 |
| unknown | 112,273 | 1.4 | 8,216 | 1.1 |
| **Cells by age group** | | | | |
| infant | 84,181 | 1.0 | 17,716 | 2.3 |
| child | 117,234 | 1.4 | 25,018 | 3.2 |
| juvenile | 85,473 | 1.0 | 18,474 | 2.4 |
| adult | 7,812,747 | 95.5 | 708,049 | 90.5 |
| pediatric stage | 46,857 | 0.6 | 8,135 | 1.0 |
| postnatal stage | 34,974 | 0.4 | 4,964 | 0.6 |
| **Cells by assay** | | | | |
| 10x 3’ v1 | 27,561 | 0.3 | 5,406 | 0.7 |
| 10x 3’ v2 | 2,128,341 | 26.0 | 234,668 | 30.0 |
| 10x 3’ v3 | 4,465,303 | 54.6 | 369,980 | 47.3 |
| 10x 3’ transcription profiling | 80,027 | 1.0 | 1,839 | 0.2 |
| 10x 5’ v1 | 501,663 | 6.1 | 92,639 | 11.8 |
| 10x 5’ v2 | 862,905 | 10.5 | 43,812 | 5.6 |
| 10x 5’ transcription profiling | 115,666 | 1.4 | 34,012 | 4.3 |
| **Donors by sex** | | | | |
| female | 1,797 | 52.3 | 1,760 | 52.2 |
| male | 1,597 | 46.5 | 1,574 | 46.7 |
| unknown | 39 | 1.1 | 39 | 1.2 |
| **Donors by age group** | | | | |
| infant | 43 | 1.3 | 39 | 1.2 |
| child | 55 | 1.6 | 45 | 1.3 |
| juvenile | 54 | 1.6 | 51 | 1.5 |
| adult | 3,254 | 94.8 | 3,211 | 95.2 |
| pediatric stage | 17 | 0.5 | 17 | 0.5 |
| postnatal stage | 10 | 0.3 | 10 | 0.3 |

**Supplementary Table 2. Donor and dataset metadata of the coarse-grained datasets.** Numbers of cells, datasets and donors in the dataset with coarse cell types and in the dataset of epithelial cells grouped by germ layer (Figure 5). Donors, age groups and percentages are defined as in Supplementary Table 1.

| | Coarse cell types | | Epithelial cells by germ layer | |
|---|---|---|---|---|
| | $n$ | % | $n$ | % |
| **Overview** | | | | |
| Cells | 759,195 | | 89,494 | |
| Datasets | 251 | | 102 | |
| Donors | 3,370 | | 568 | |
| Cell types (CELLxGENE) | 490 | | 88 | |
| Tissues (CELLxGENE) | 148 | | 78 | |
| Coarse cell types or germ layers | 23 | | 3 | |
| Harmonized tissues | 33 | | 23 | |
| Coarse cell-tissue types | 267 | | 34 | |
| **Cells by sex** | | | | |
| female | 392,548 | 51.7 | 41,419 | 46.3 |
| male | 361,403 | 47.6 | 47,313 | 52.9 |
| unknown | 5,244 | 0.7 | 762 | 0.9 |
| **Cells by age group** | | | | |
| infant | 8,167 | 1.1 | 2,071 | 2.3 |
| child | 20,854 | 2.7 | 3,930 | 4.4 |
| juvenile | 14,314 | 1.9 | 2,419 | 2.7 |
| adult | 703,130 | 92.6 | 79,217 | 88.5 |
| pediatric stage | 8,323 | 1.1 | 988 | 1.1 |
| postnatal stage | 4,407 | 0.6 | 869 | 1.0 |
| **Cells by assay** | | | | |
| 10x 3’ v1 | 3,572 | 0.5 | 754 | 0.8 |
| 10x 3’ v2 | 240,972 | 31.7 | 41,784 | 46.7 |
| 10x 3’ v3 | 370,405 | 48.8 | 26,965 | 30.1 |
| 10x 3’ transcription profiling | 814 | 0.1 | 0 | 0.0 |
| 10x 5’ v1 | 76,626 | 10.1 | 13,876 | 15.5 |
| 10x 5’ v2 | 26,353 | 3.5 | 2,741 | 3.1 |
| 10x 5’ transcription profiling | 40,453 | 5.3 | 3,374 | 3.8 |
| **Donors by sex** | | | | |
| female | 1,755 | 52.1 | 228 | 40.1 |
| male | 1,578 | 46.8 | 338 | 59.5 |
| unknown | 37 | 1.1 | 2 | 0.4 |
| **Donors by age group** | | | | |
| infant | 48 | 1.4 | 15 | 2.6 |
| child | 55 | 1.6 | 22 | 3.9 |
| juvenile | 54 | 1.6 | 20 | 3.5 |
| adult | 3,187 | 94.6 | 498 | 87.7 |
| pediatric stage | 16 | 0.5 | 8 | 1.4 |
| postnatal stage | 10 | 0.3 | 5 | 0.9 |

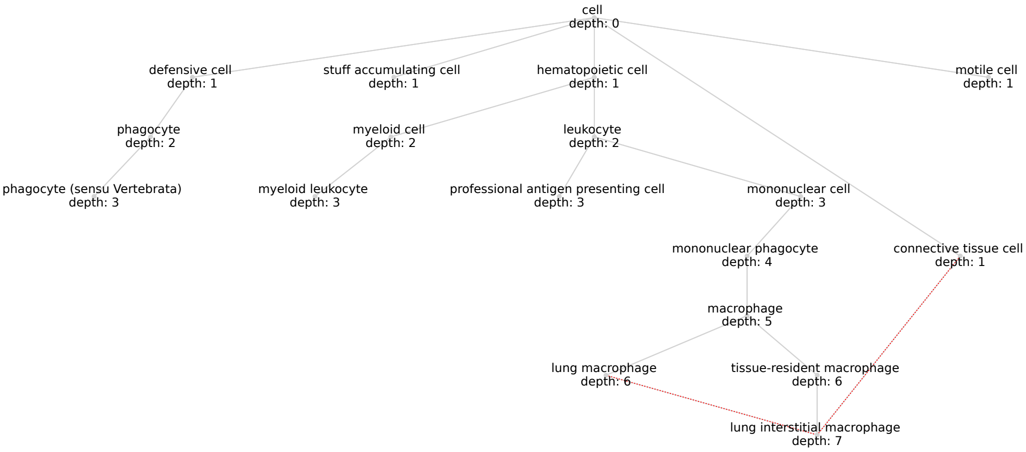


**Supplementary Figure 1. Resolving multiple inheritance in the Cell Ontology.** Ancestors of ‘lung interstitial macrophage’ in the Cell Ontology DAG, with the depth of each term, defined as the length of the longest path to the root ‘cell’. Red dashed edges mark the parent links that were removed. The depth rule removed the link to ‘connective tissue cell’, and manual curation removed the link to ‘lung macrophage’ in favor of the less tissue-specific ‘tissue-resident macrophage’.

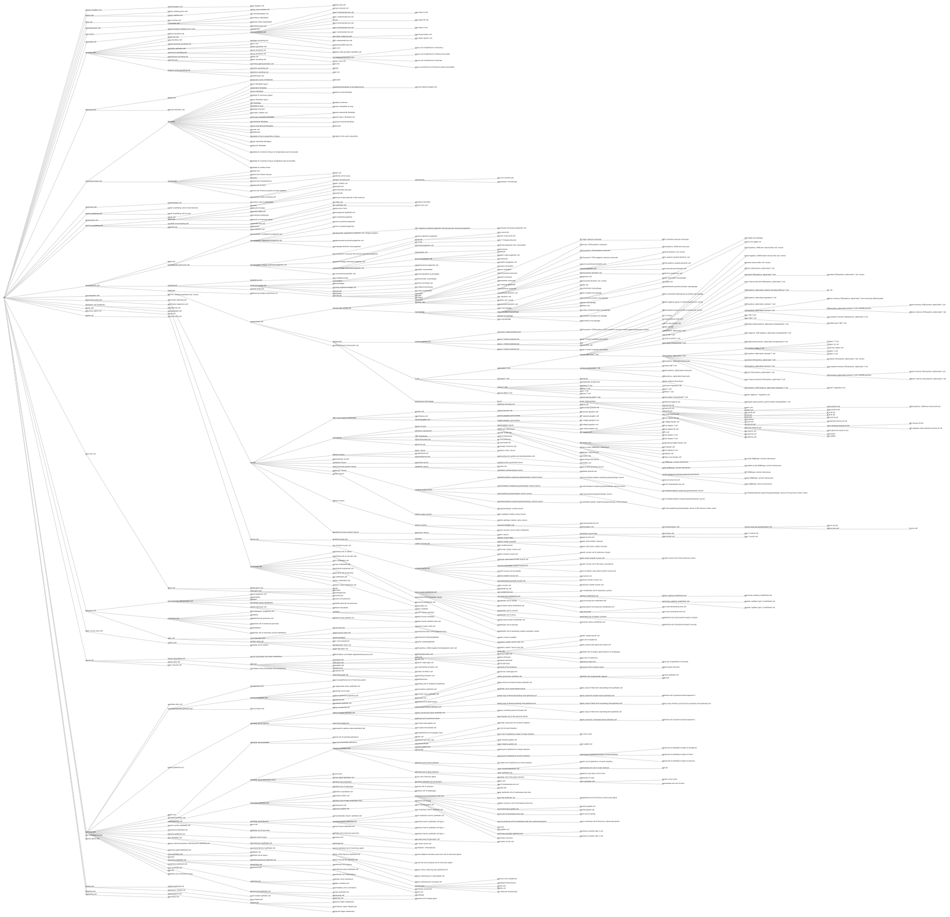


**Supplementary Figure 2. Full cell type tree.** Tree of all cell types in the CELLxGENE data, derived from the Cell Ontology DAG by keeping for each cell type only its deepest parent and resolving the remaining multiple inheritance manually.

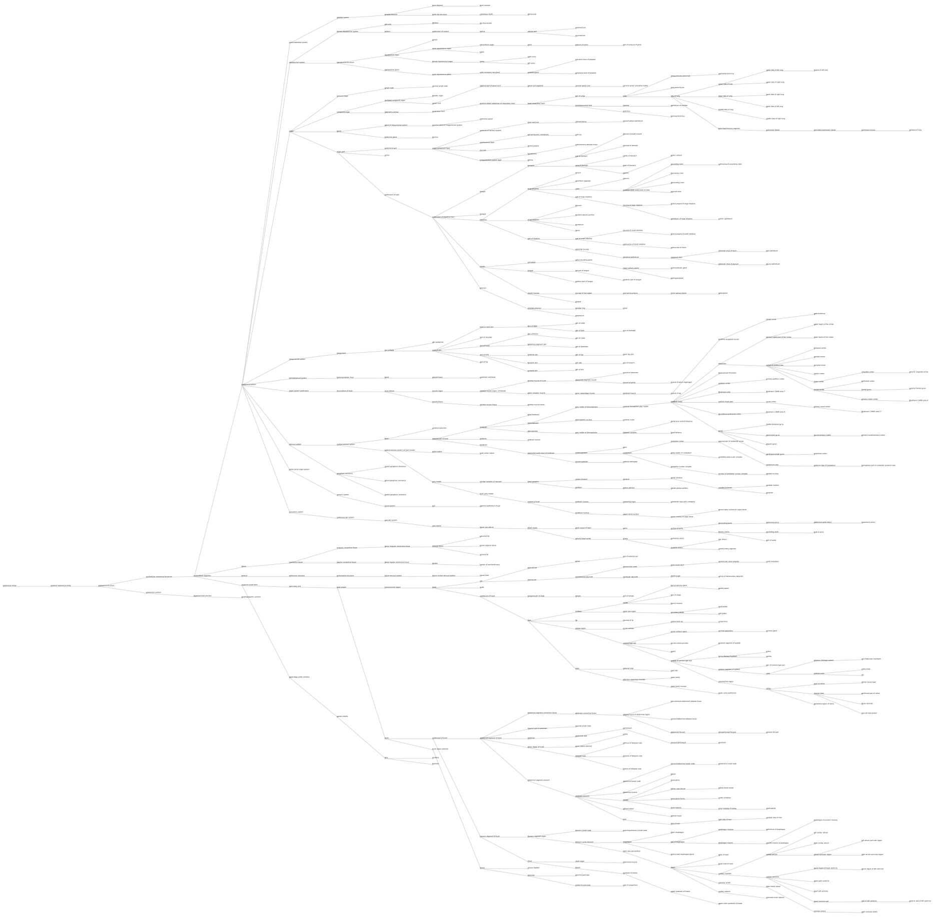



**Supplementary Figure 3. Full tissue tree.** Tree of all tissues in the CELLxGENE data, derived from the UBERON DAG.

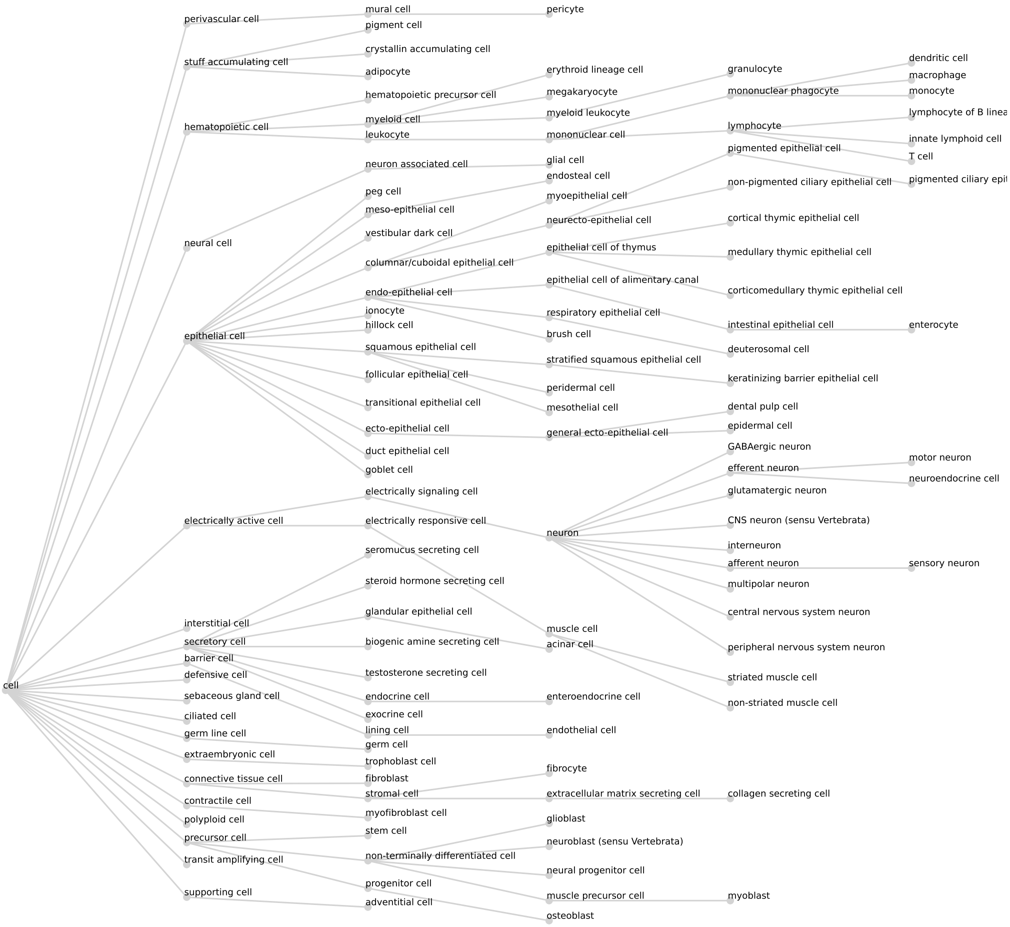


**Supplementary Figure 4. Harmonized cell type tree.** The harmonized cell types and their ancestors in the cell type tree (Supplementary Fig 2).

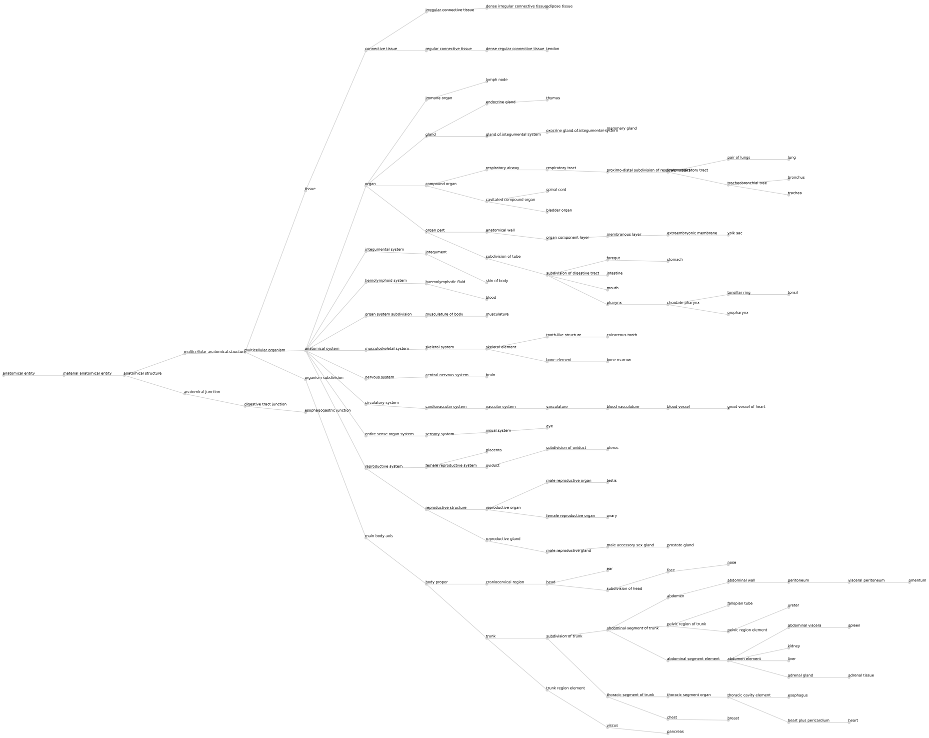


**Supplementary Figure 5. Harmonized tissue tree.** The harmonized tissues and their ancestors in the tissue tree (Supplementary Fig 3).

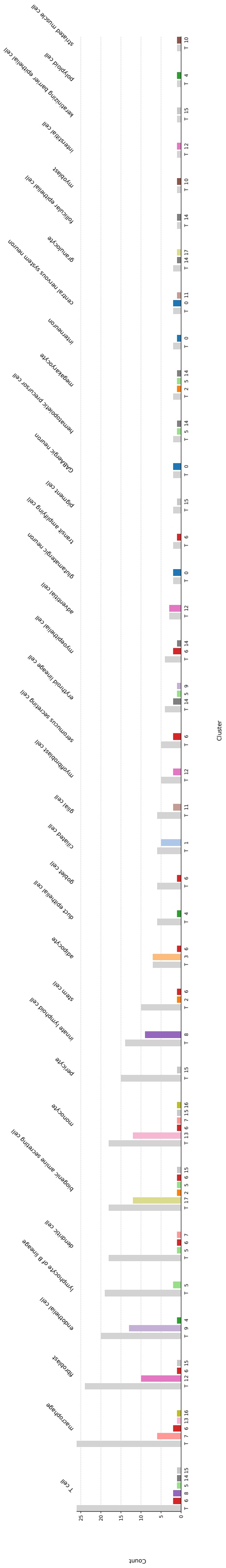


**Supplementary Figure 6. Tissue coverage of cell types in the pseudobulk gene clusters.** For each cell type, the grey bar (T) gives the number of its tissues in the pseudobulk dataset, and the colored bars give the number of these tissues in which its cell-tissue type is assigned to each of the 18 largest gene clusters, in the cluster colors of Figure 2C. A cluster that covers most tissues of a cell type marks a program shared across nearly all of them.

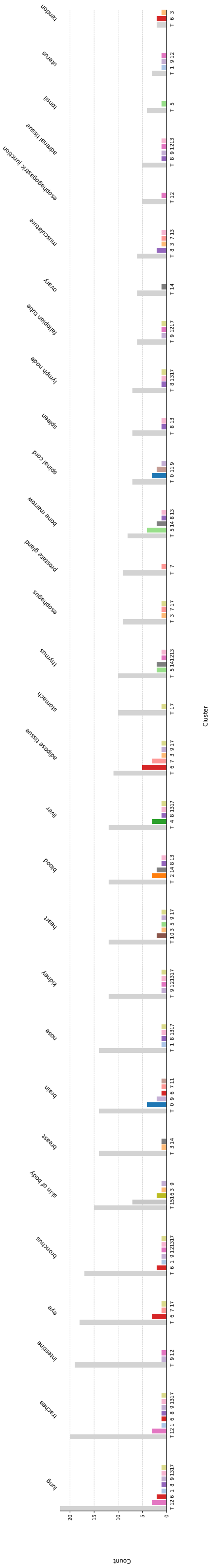


**Supplementary Figure 7. Cell type coverage of tissues in the pseudobulk gene clusters.** For each tissue, the grey bar (T) gives the number of cell types it contains in the pseudobulk dataset, and the colored bars give the number of these cell types whose cell-tissue type is assigned to each of the 18 largest gene clusters, in the cluster colors of Figure 2C.

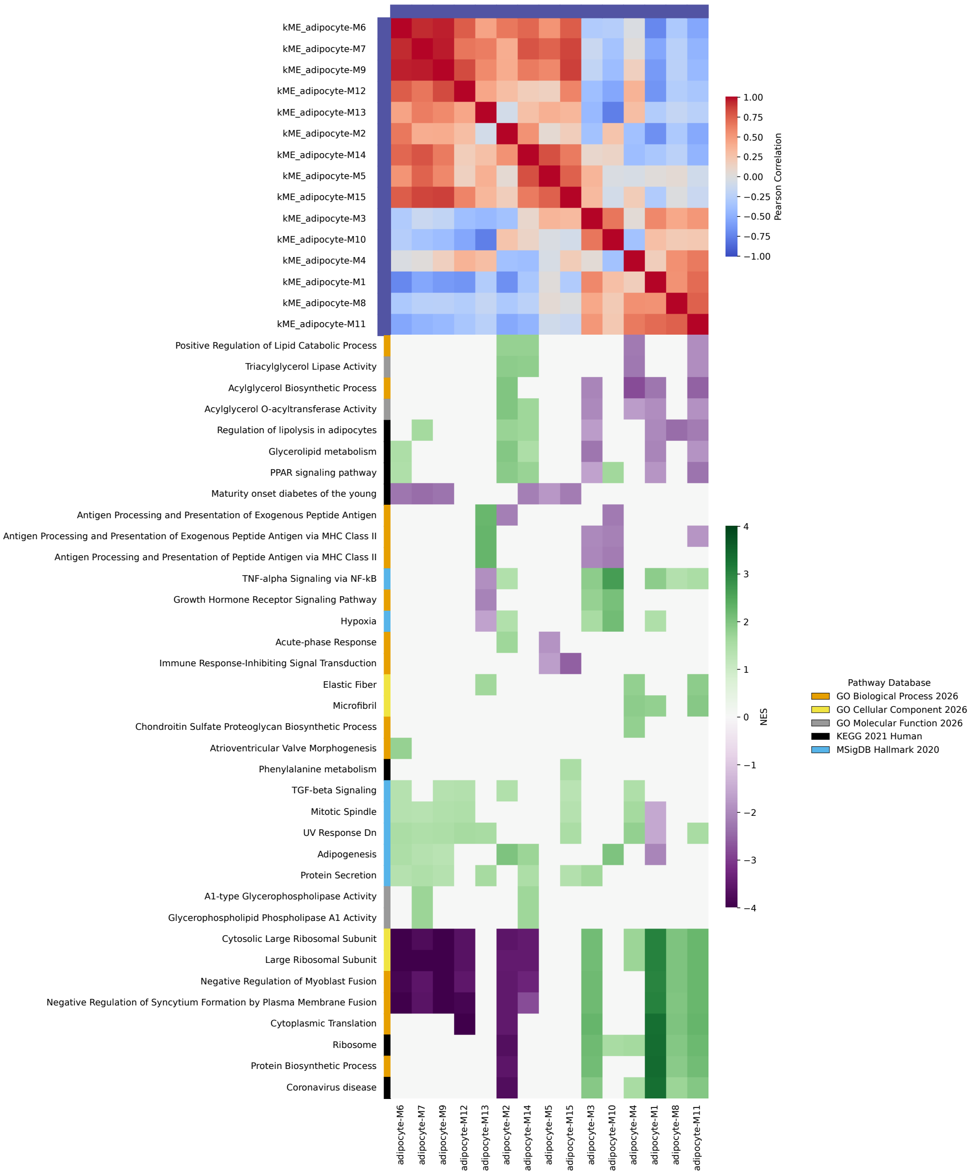


**Supplementary Figure 8. hdWGCNA modules of adipocytes.** Modules of adipocytes, together with the modules of other cell types that correlate with one of them above 0.8, shown as in Figure 3D,E. Top, Pearson correlations of their kME scores. Bottom, normalized enrichment scores (NES) of the significantly enriched pathways (adjusted $p < 0.05$). The bar on the left marks the pathway database.

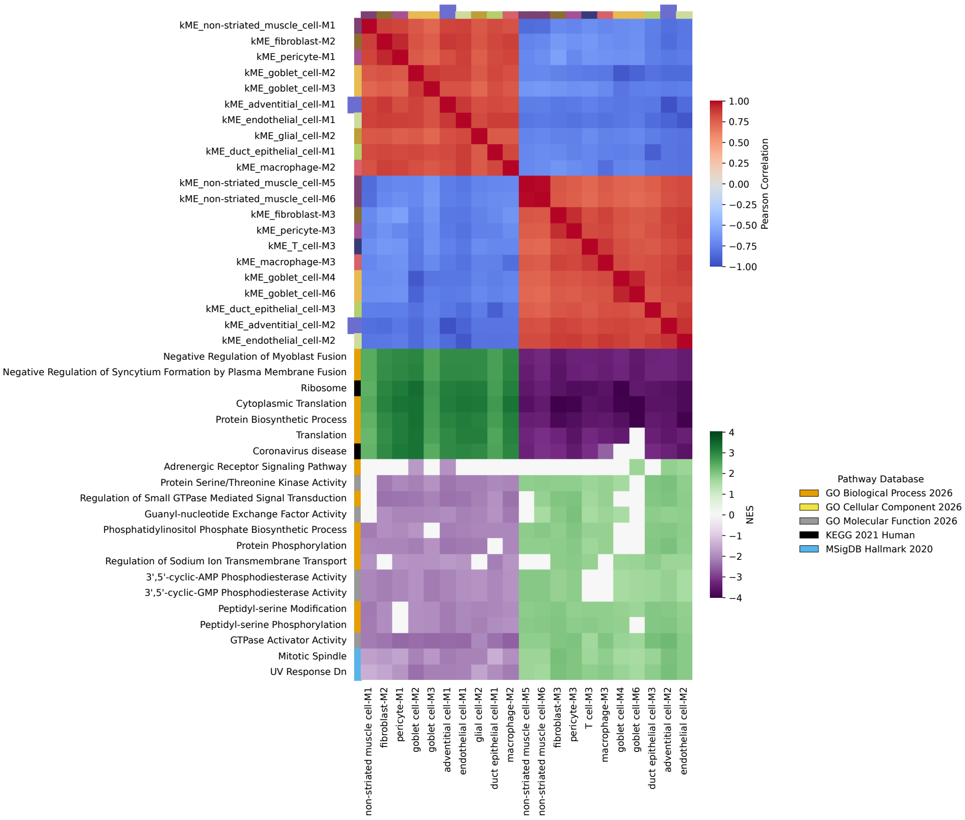


**Supplementary Figure 9. hdWGCNA modules of adventitial cells.** Modules of adventitial cells, together with the modules of other cell types that correlate with one of them above 0.8, shown as in Figure 3D,E. Top, Pearson correlations of their kME scores. Bottom, normalized enrichment scores (NES) of the significantly enriched pathways (adjusted $p < 0.05$). The bar on the left marks the pathway database.

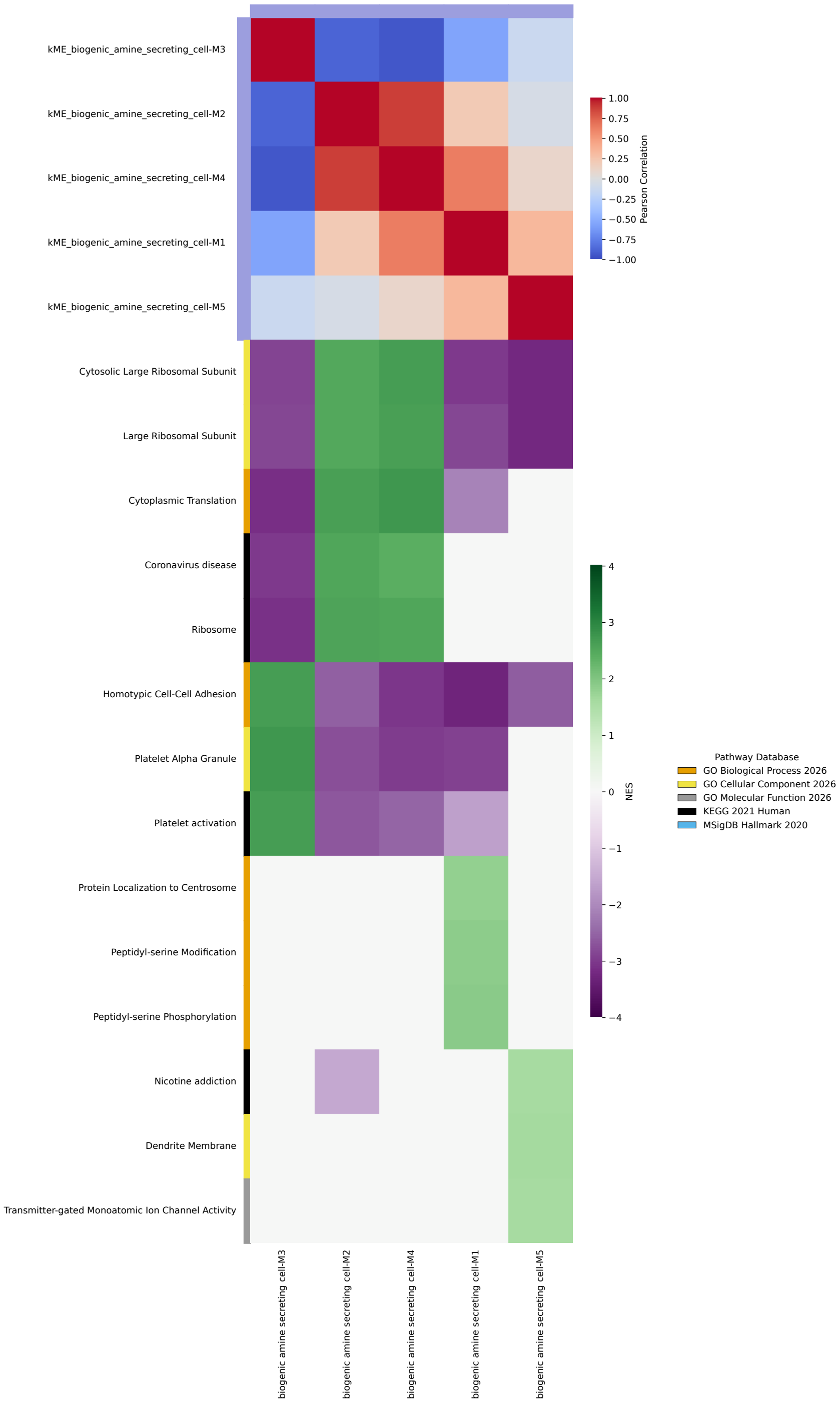


**Supplementary Figure 10. hdWGCNA modules of biogenic amine secreting cells.** Modules of biogenic amine secreting cells, together with the modules of other cell types that correlate with one of them above 0.8, shown as in Figure 3D,E. Top, Pearson correlations of their kME scores. Bottom, normalized enrichment scores (NES) of the significantly enriched pathways (adjusted $p < 0.05$). The bar on the left marks the pathway database.

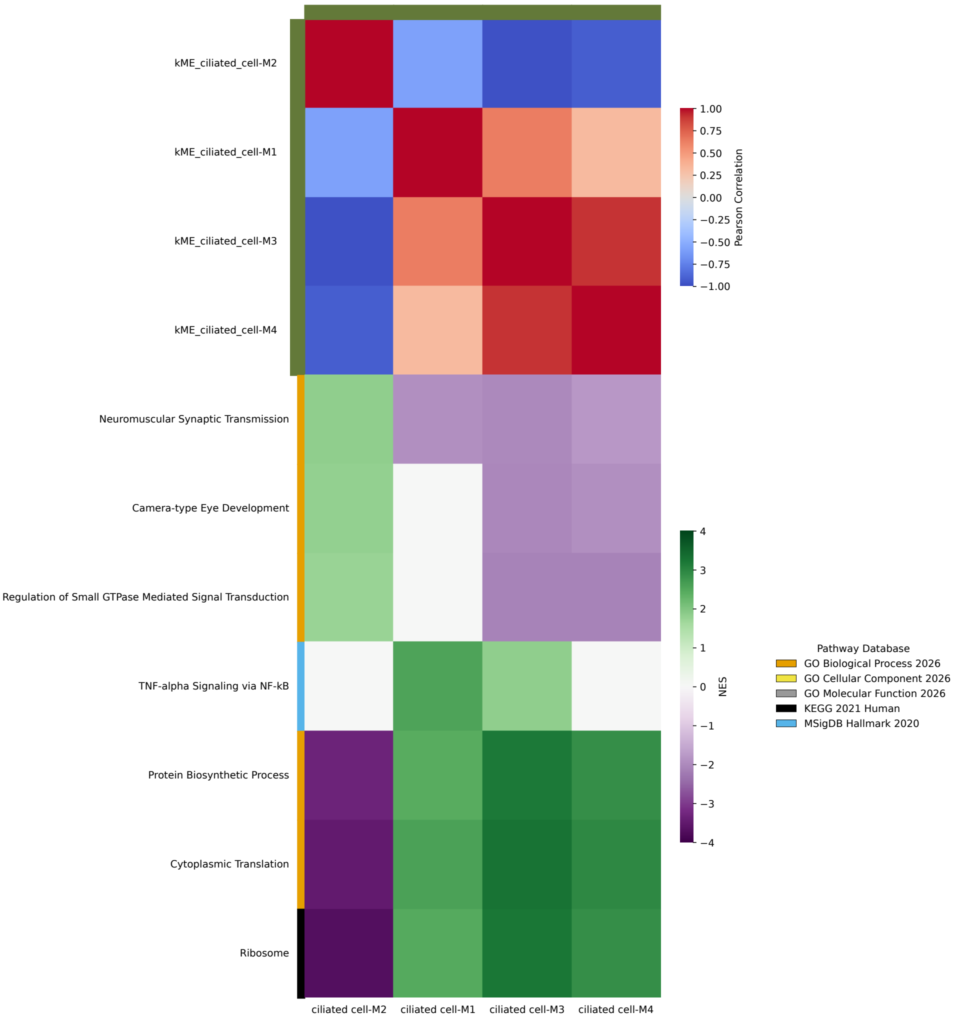


**Supplementary Figure 11. hdWGCNA modules of ciliated cells.** Modules of ciliated cells, together with the modules of other cell types that correlate with one of them above 0.8, shown as in Figure 3D,E. Top, Pearson correlations of their kME scores. Bottom, normalized enrichment scores (NES) of the significantly enriched pathways (adjusted $p < 0.05$). The bar on the left marks the pathway database.

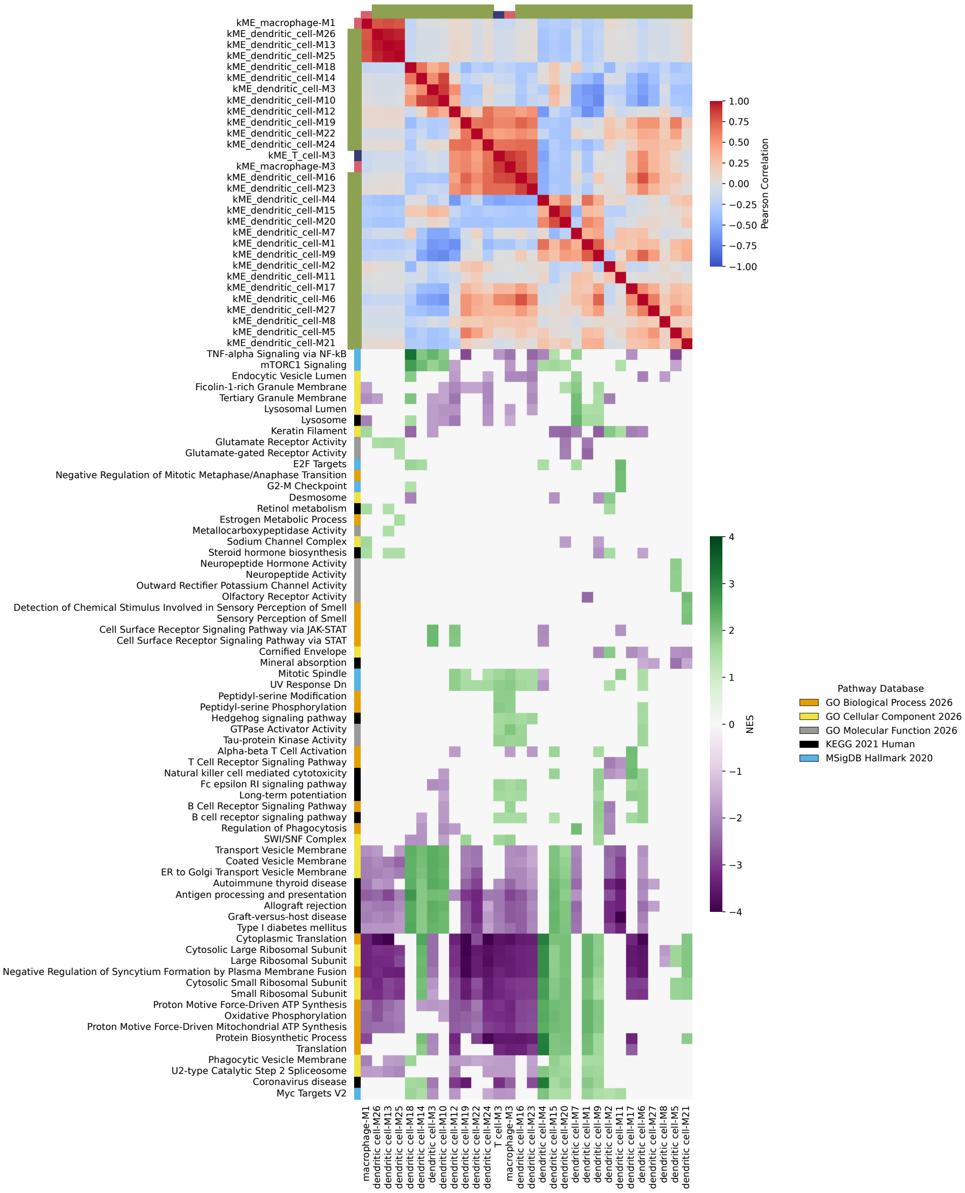


**Supplementary Figure 12. hdWGCNA modules of dendritic cells.** Modules of dendritic cells, together with the modules of other cell types that correlate with one of them above 0.8, shown as in Figure 3D,E. Top, Pearson correlations of their kME scores. Bottom, normalized enrichment scores (NES) of the significantly enriched pathways (adjusted $p < 0.05$). The bar on the left marks the pathway database.

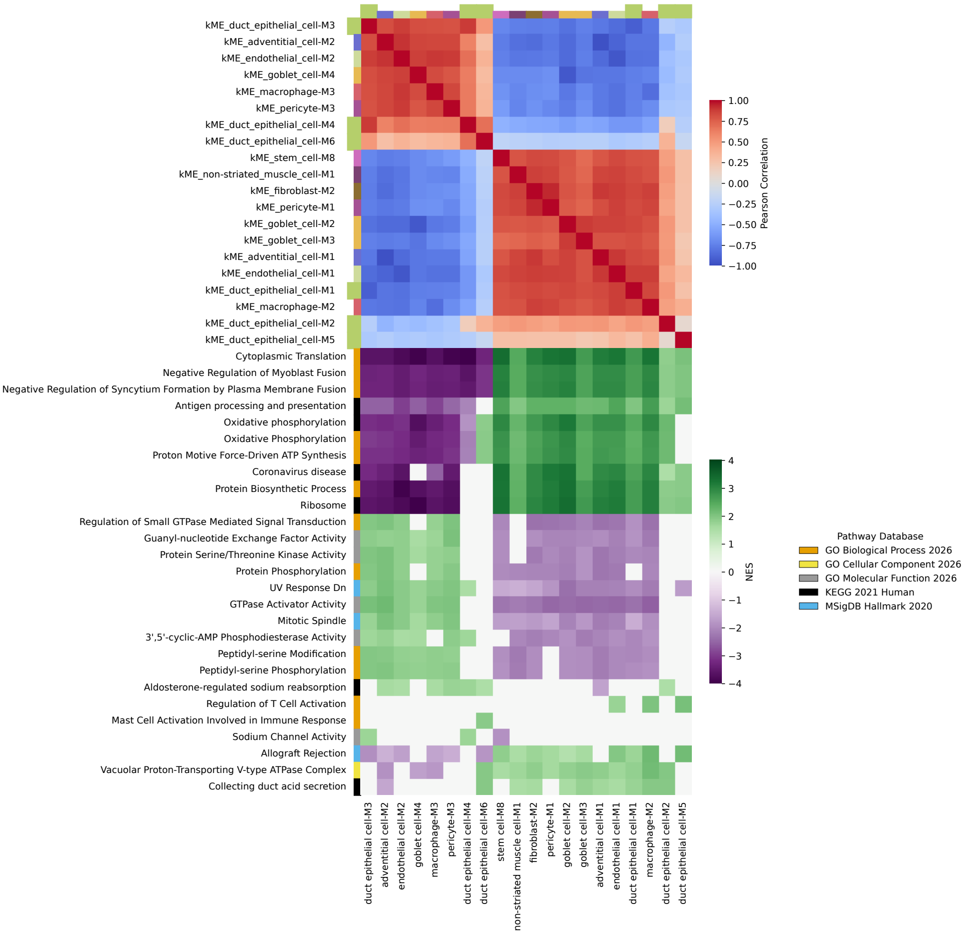


**Supplementary Figure 13. hdWGCNA modules of duct epithelial cells.** Modules of duct epithelial cells, together with the modules of other cell types that correlate with one of them above 0.8, shown as in Figure 3D,E. Top, Pearson correlations of their kME scores. Bottom, normalized enrichment scores (NES) of the significantly enriched pathways (adjusted $p < 0.05$). The bar on the left marks the pathway database.

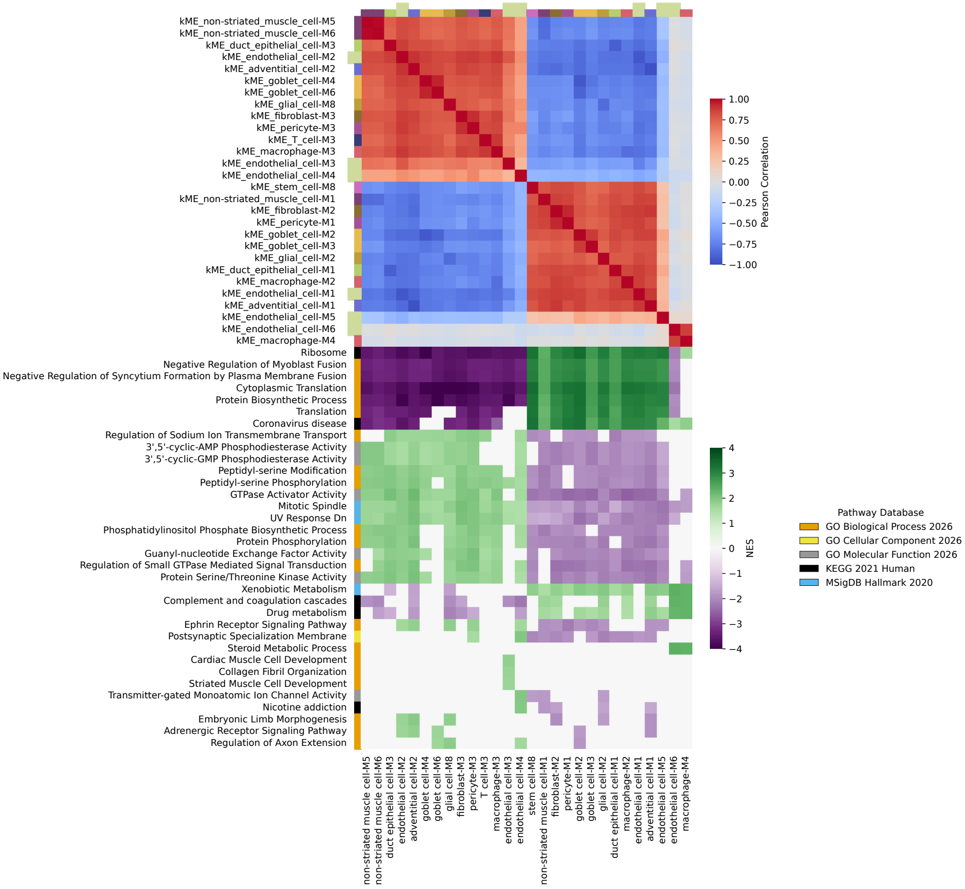


**Supplementary Figure 14. hdWGCNA modules of endothelial cells.** Modules of endothelial cells, together with the modules of other cell types that correlate with one of them above 0.8, shown as in Figure 3D,E. Top, Pearson correlations of their kME scores. Bottom, normalized enrichment scores (NES) of the significantly enriched pathways (adjusted $p < 0.05$). The bar on the left marks the pathway database.

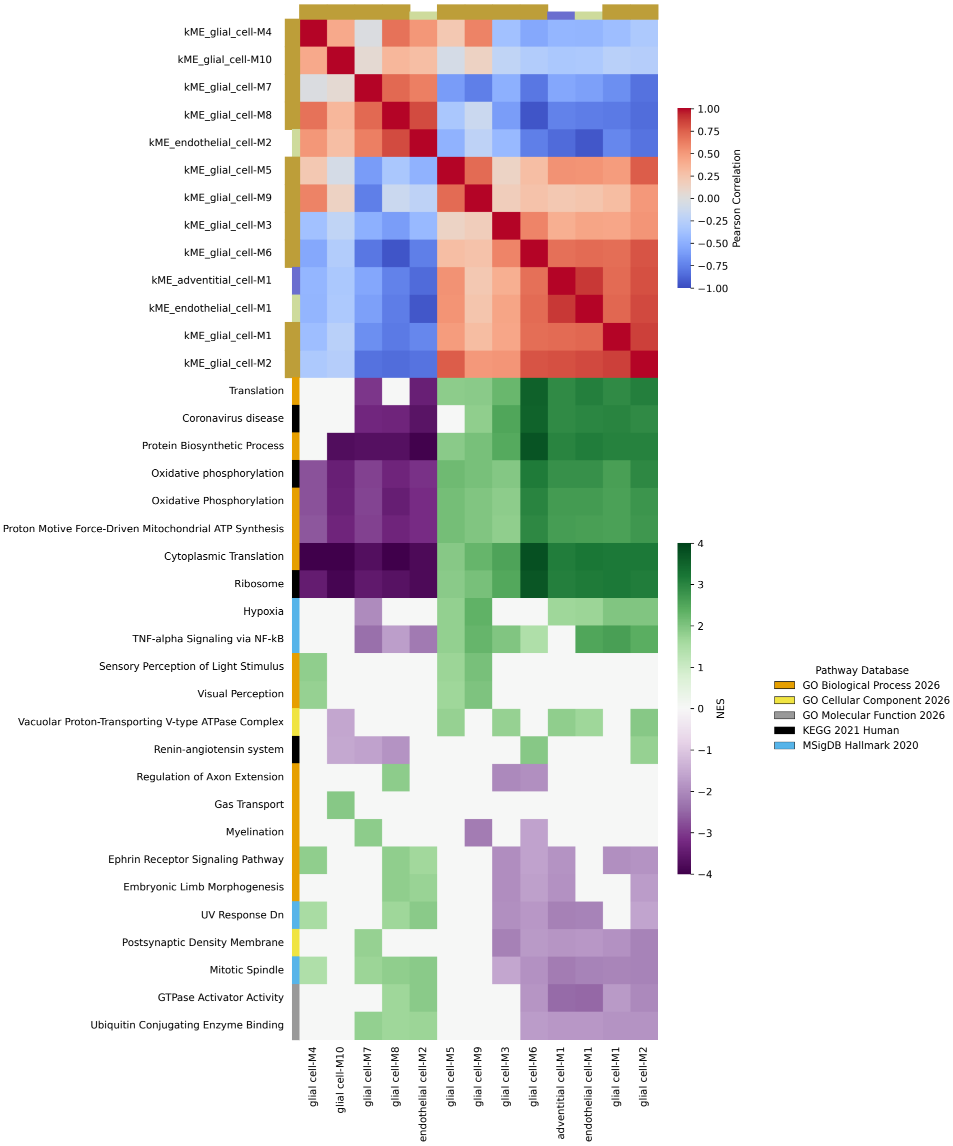


**Supplementary Figure 15. hdWGCNA modules of glial cells.** Modules of glial cells, together with the modules of other cell types that correlate with one of them above 0.8, shown as in Figure 3D,E. Top, Pearson correlations of their kME scores. Bottom, normalized enrichment scores (NES) of the significantly enriched pathways (adjusted $p < 0.05$). The bar on the left marks the pathway database.

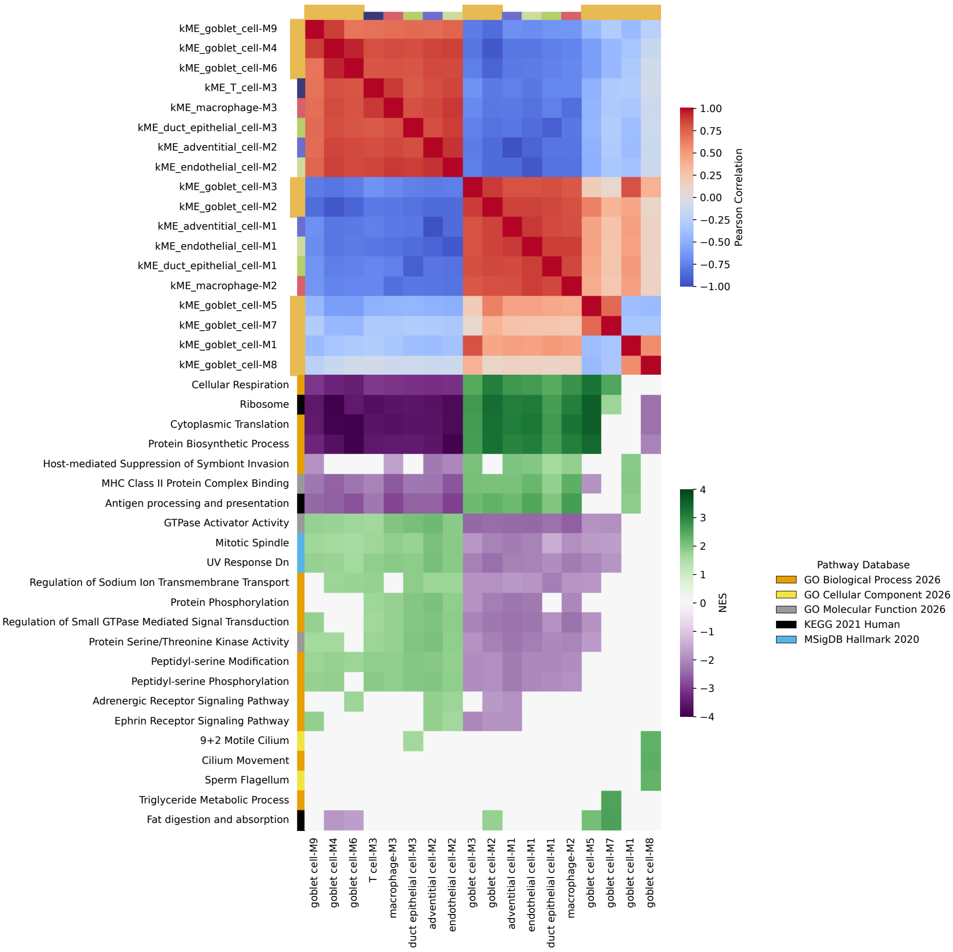



**Supplementary Figure 16. hdWGCNA modules of goblet cells.** Modules of goblet cells, together with the modules of other cell types that correlate with one of them above 0.8, shown as in Figure 3D,E. Top, Pearson correlations of their kME scores. Bottom, normalized enrichment scores (NES) of the significantly enriched pathways (adjusted $p < 0.05$). The bar on the left marks the pathway database.

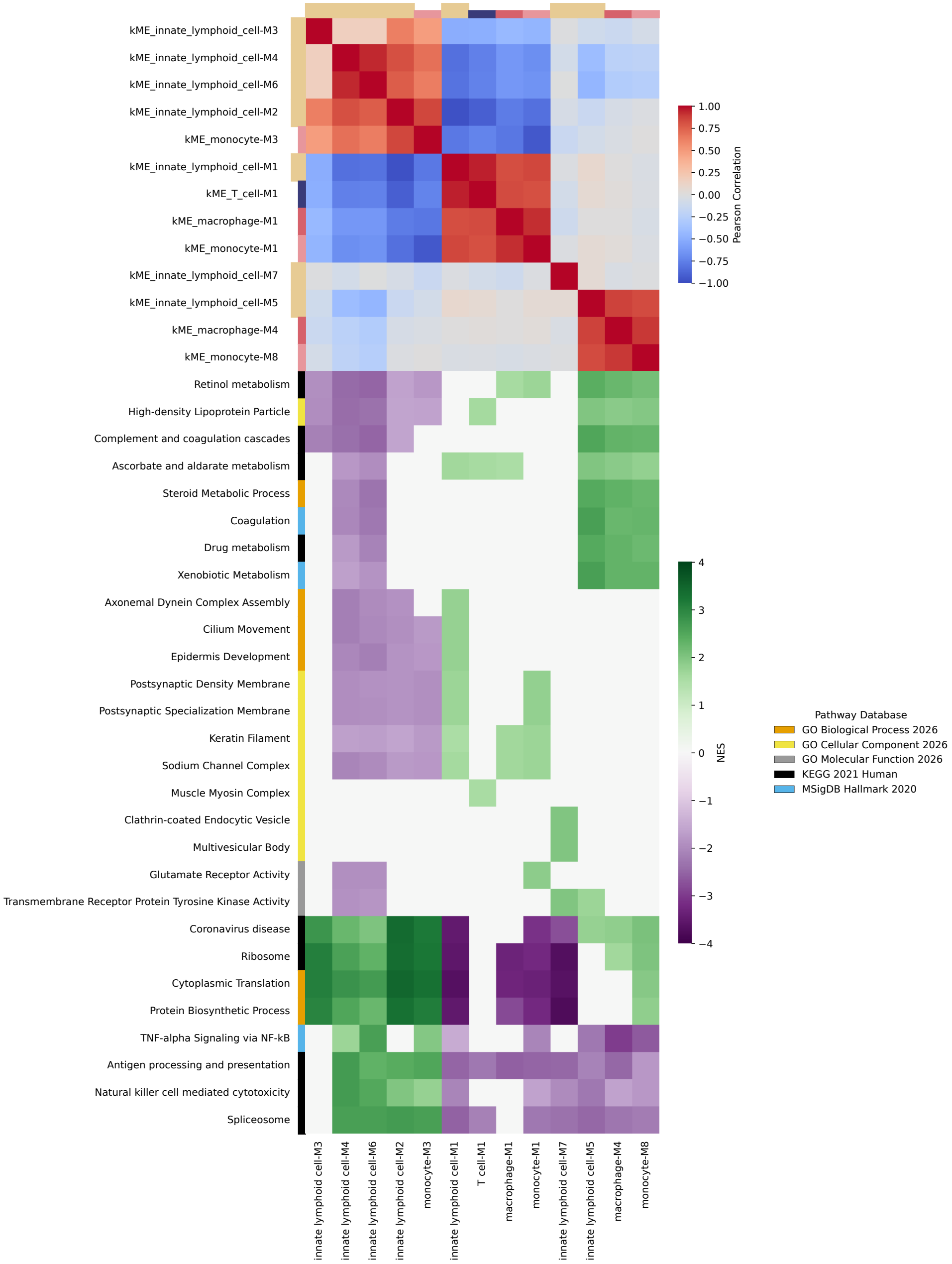


**Supplementary Figure 17. hdWGCNA modules of innate lymphoid cells.** Modules of innate lymphoid cells, together with the modules of other cell types that correlate with one of them above 0.8, shown as in Figure 3D,E. Top, Pearson correlations of their kME scores. Bottom, normalized enrichment scores (NES) of the significantly enriched pathways (adjusted $p < 0.05$). The bar on the left marks the pathway database.

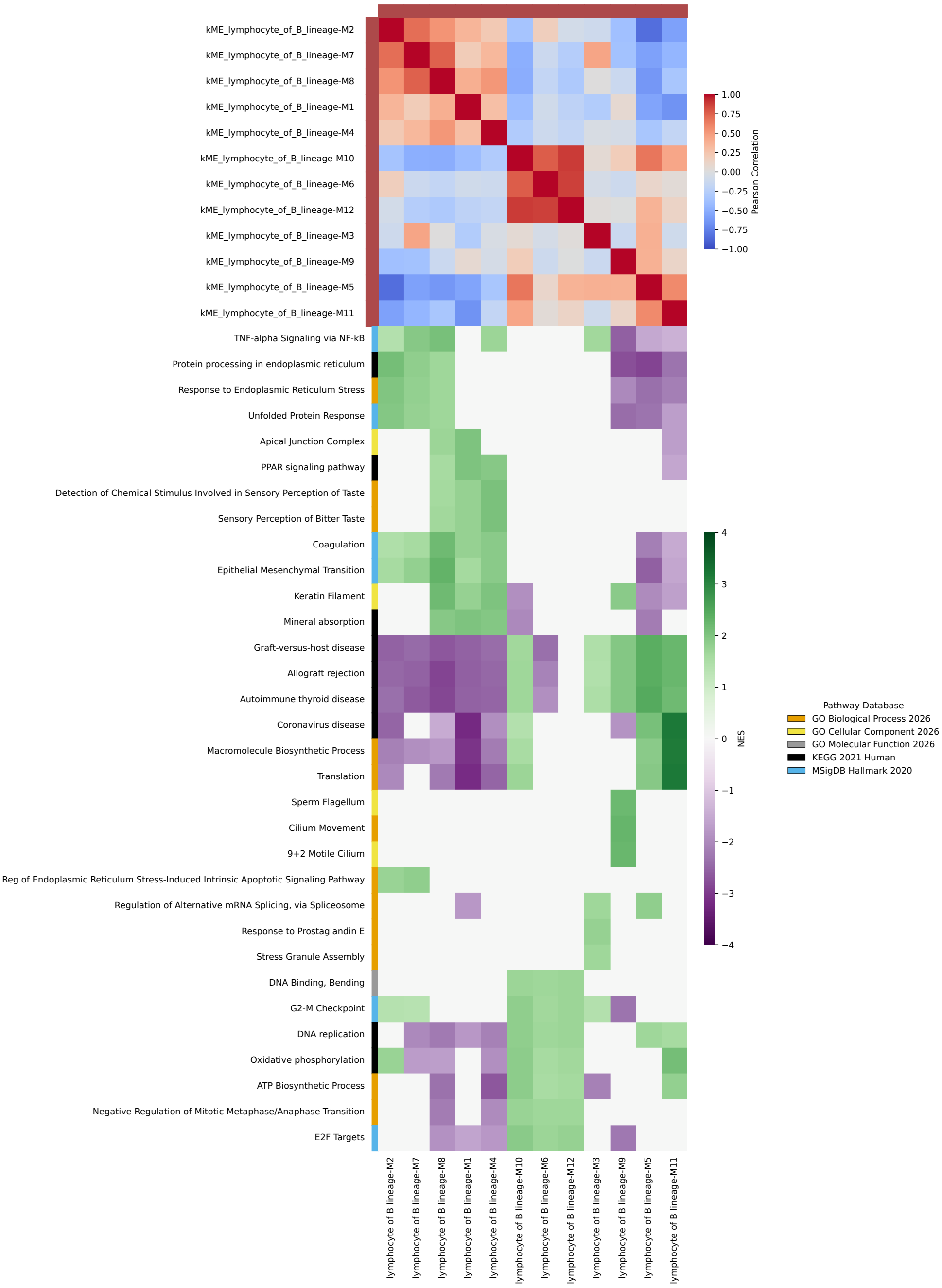


**Supplementary Figure 18. hdWGCNA modules of lymphocytes of B lineage.** Modules of lymphocytes of B lineage, together with the modules of other cell types that correlate with one of them above 0.8, shown as in Figure 3D,E. Top, Pearson correlations of their kME scores. Bottom, normalized enrichment scores (NES) of the significantly enriched pathways (adjusted $p < 0.05$). The bar on the left marks the pathway database.

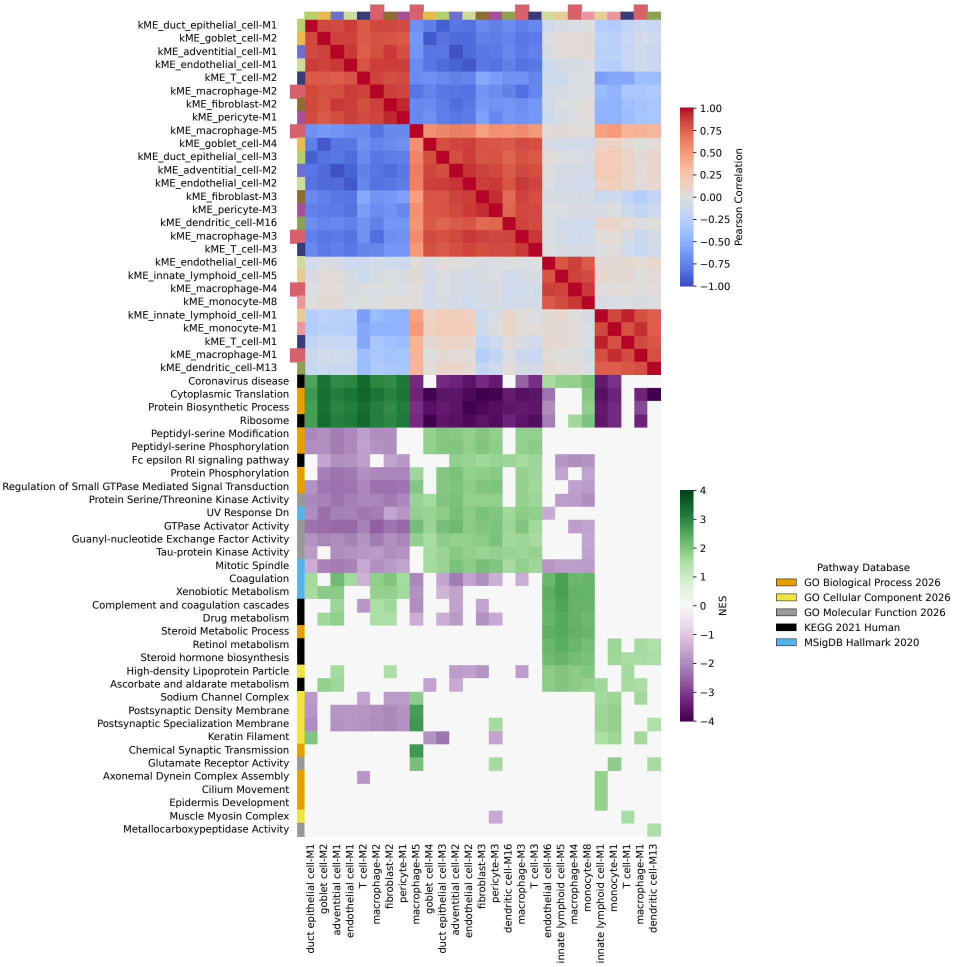


**Supplementary Figure 19. hdWGCNA modules of macrophages.** Modules of macrophages, together with the modules of other cell types that correlate with one of them above 0.8, shown as in Figure 3D,E. Top, Pearson correlations of their kME scores. Bottom, normalized enrichment scores (NES) of the significantly enriched pathways (adjusted $p < 0.05$). The bar on the left marks the pathway database.

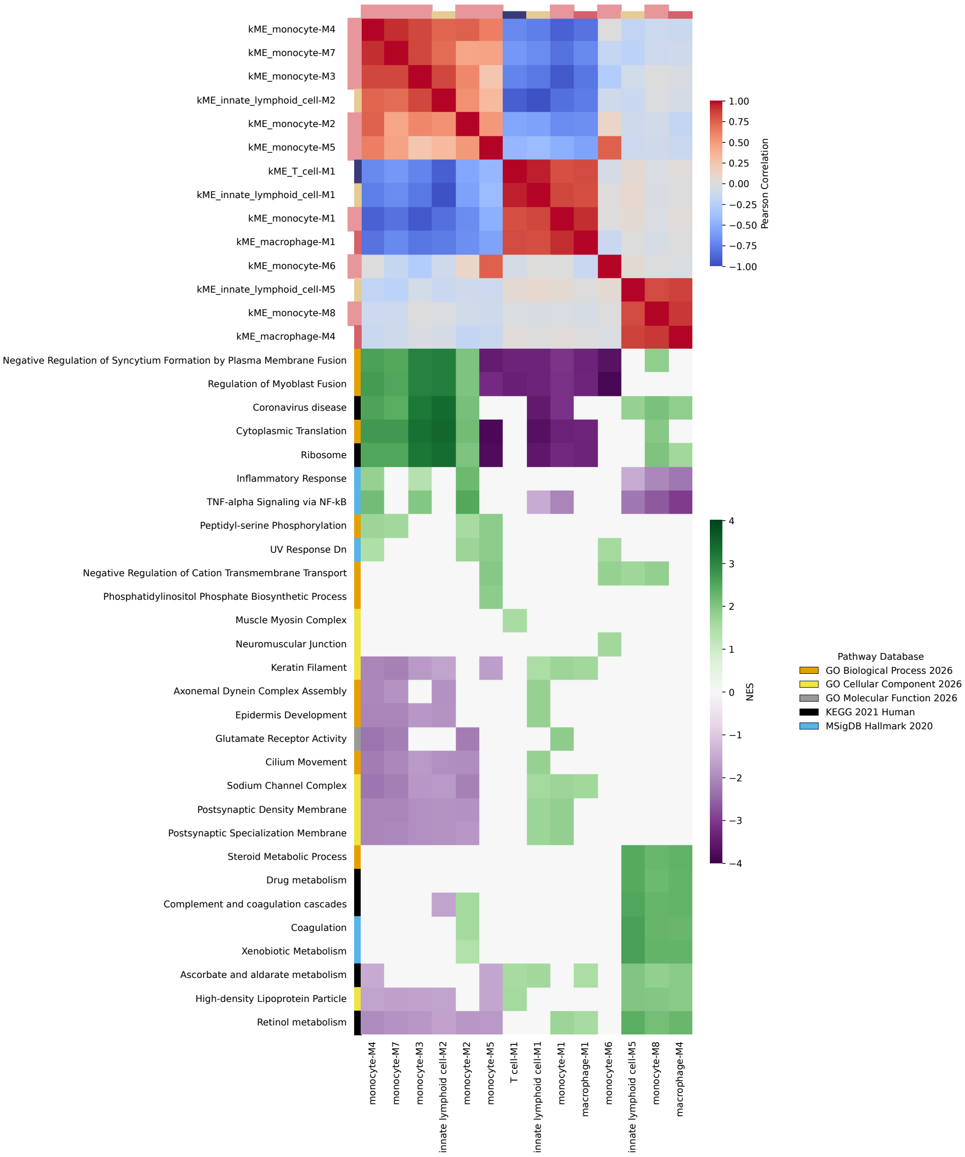


**Supplementary Figure 20. hdWGCNA modules of monocytes.** Modules of monocytes, together with the modules of other cell types that correlate with one of them above 0.8, shown as in Figure 3D,E. Top, Pearson correlations of their kME scores. Bottom, normalized enrichment scores (NES) of the significantly enriched pathways (adjusted $p < 0.05$). The bar on the left marks the pathway database.

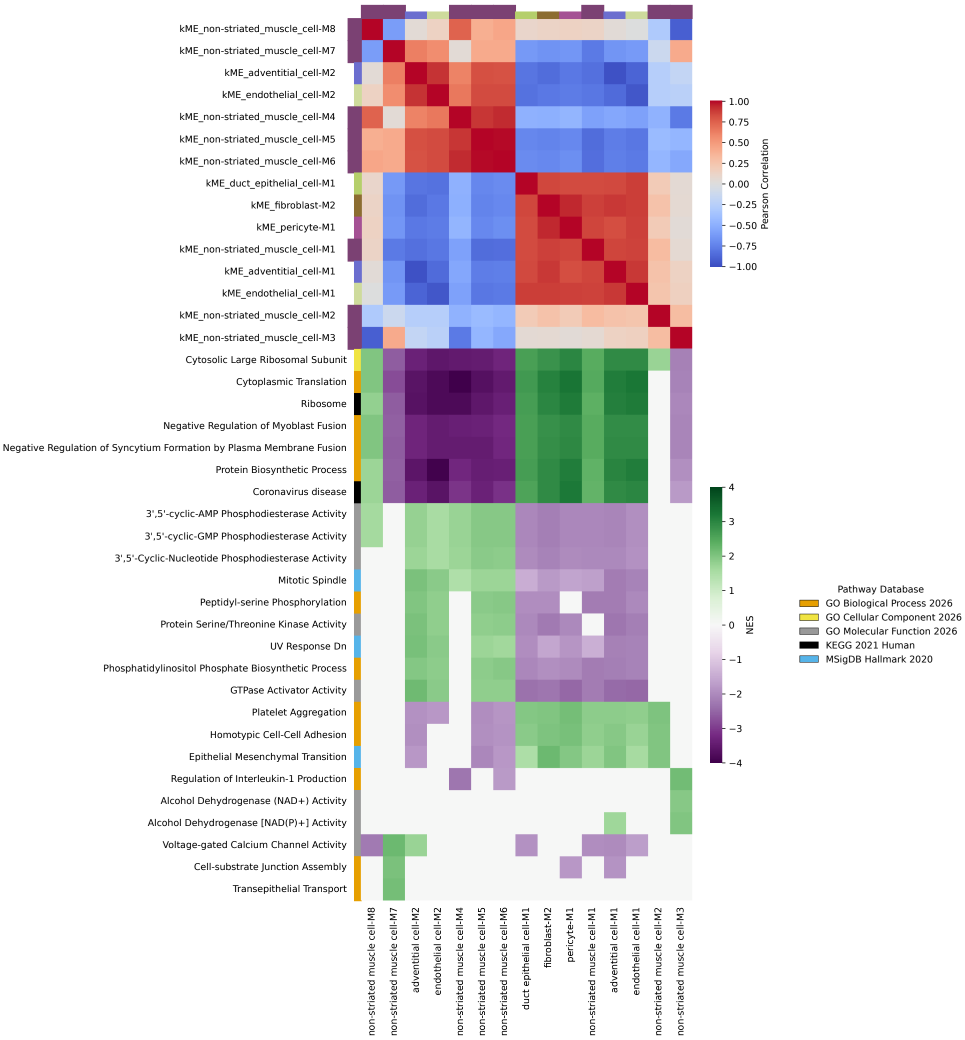


**Supplementary Figure 21. hdWGCNA modules of non-striated muscle cells.** Modules of non-striated muscle cells, together with the modules of other cell types that correlate with one of them above 0.8, shown as in Figure 3D,E. Top, Pearson correlations of their kME scores. Bottom, normalized enrichment scores (NES) of the significantly enriched pathways (adjusted $p < 0.05$). The bar on the left marks the pathway database.

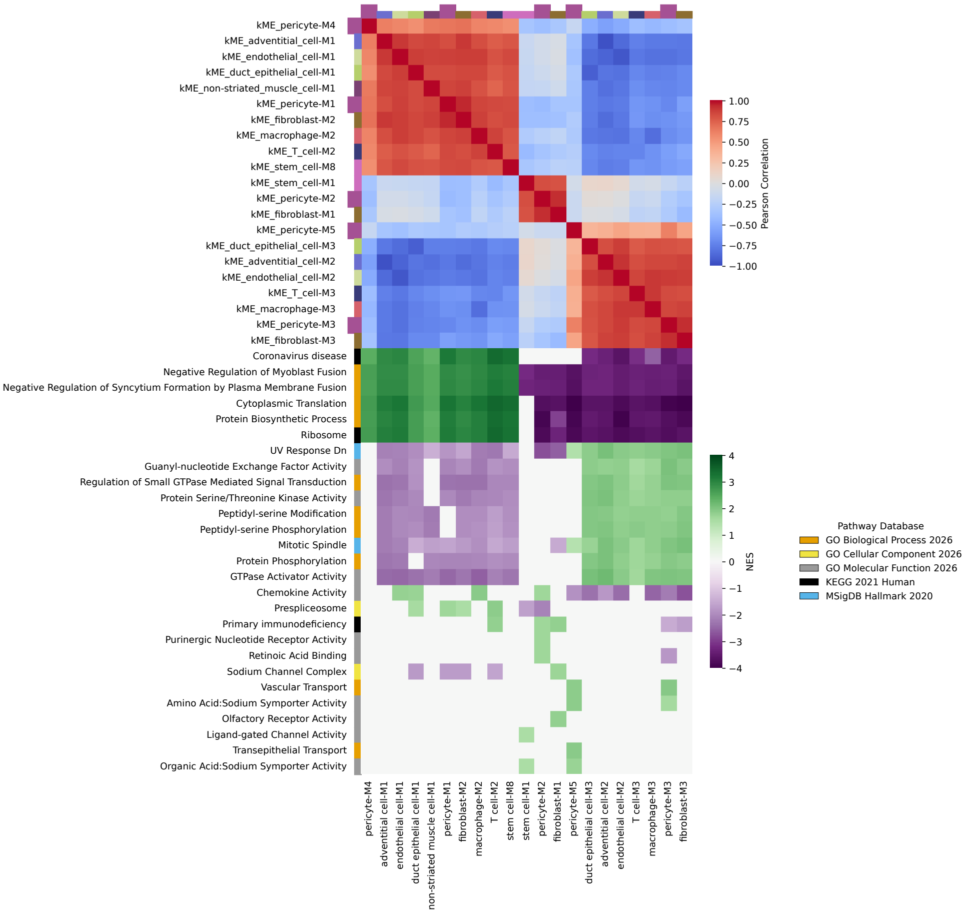


**Supplementary Figure 22. hdWGCNA modules of pericytes.** Modules of pericytes, together with the modules of other cell types that correlate with one of them above 0.8, shown as in Figure 3D,E. Top, Pearson correlations of their kME scores. Bottom, normalized enrichment scores (NES) of the significantly enriched pathways (adjusted $p < 0.05$). The bar on the left marks the pathway database.

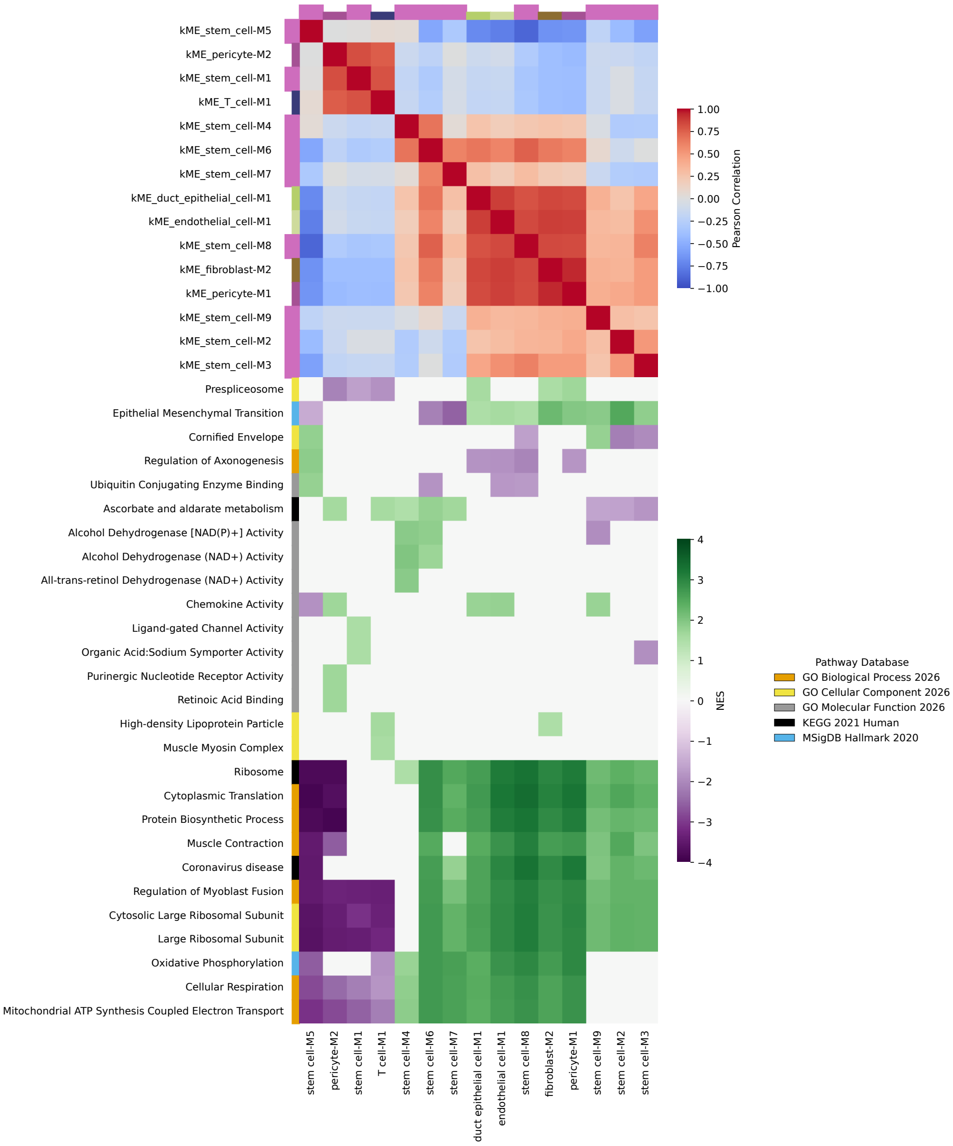


**Supplementary Figure 23. hdWGCNA modules of stem cells.** Modules of stem cells, together with the modules of other cell types that correlate with one of them above 0.8, shown as in Figure 3D,E. Top, Pearson correlations of their kME scores. Bottom, normalized enrichment scores (NES) of the significantly enriched pathways (adjusted $p < 0.05$). The bar on the left marks the pathway database.

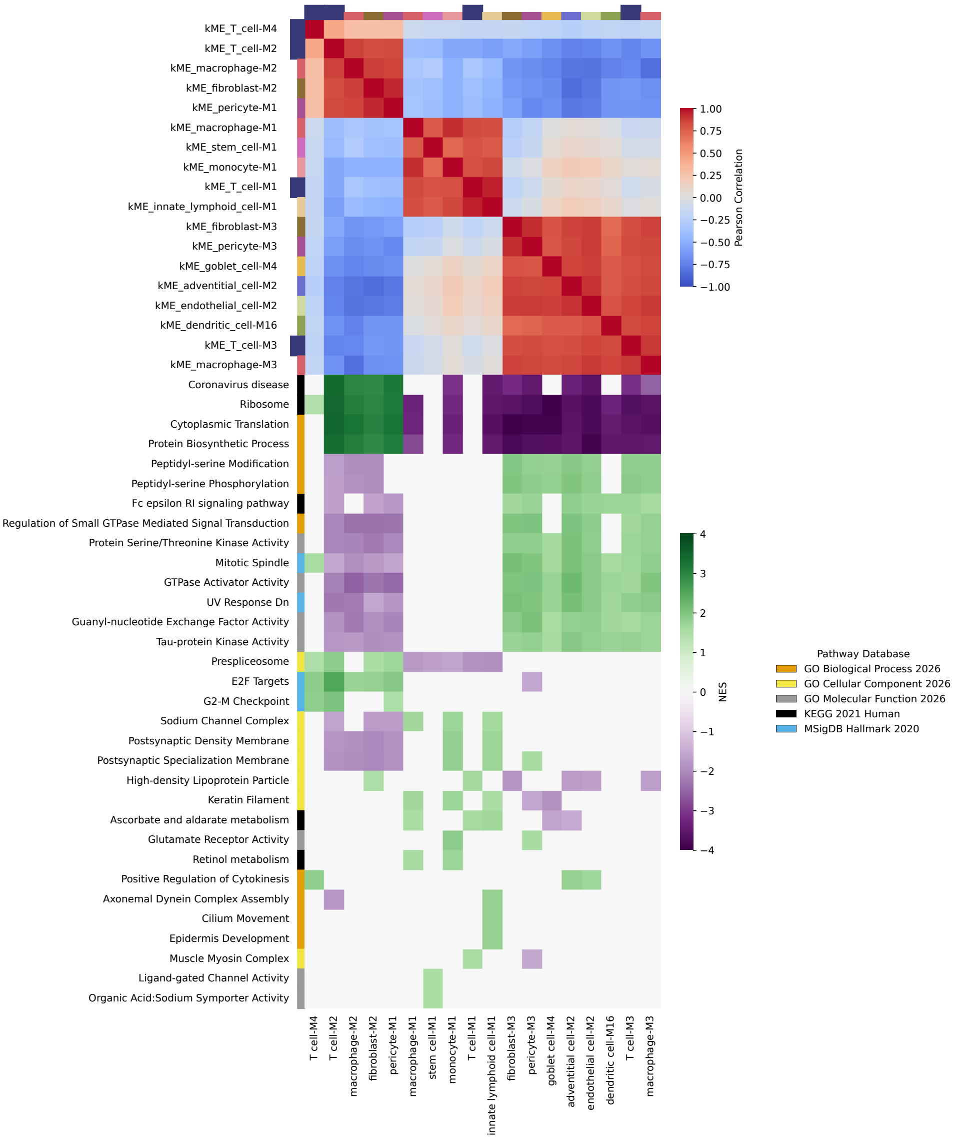


**Supplementary Figure 24. hdWGCNA modules of T cells.** Modules of T cells, together with the modules of other cell types that correlate with one of them above 0.8, shown as in Figure 3D,E. Top, Pearson correlations of their kME scores. Bottom, normalized enrichment scores (NES) of the significantly enriched pathways (adjusted $p < 0.05$). The bar on the left marks the pathway database.

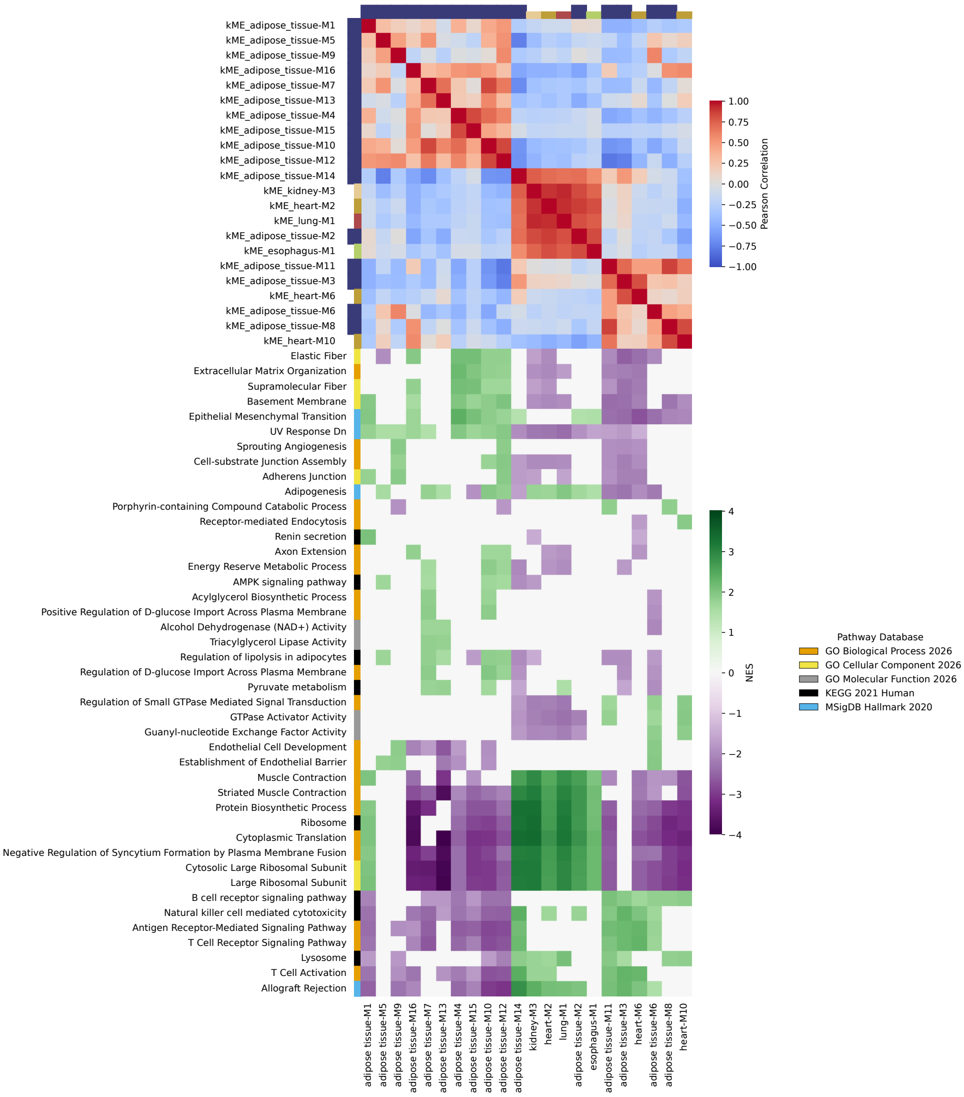



**Supplementary Figure 25. hdWGCNA modules of adipose tissue.** Modules of adipose tissue, together with the modules of other tissues that correlate with one of them above 0.8, shown as in Figure 3F–H. Top, Pearson correlations of their kME scores. Bottom, normalized enrichment scores (NES) of the significantly enriched pathways (adjusted $p < 0.05$). The bar on the left marks the pathway database.

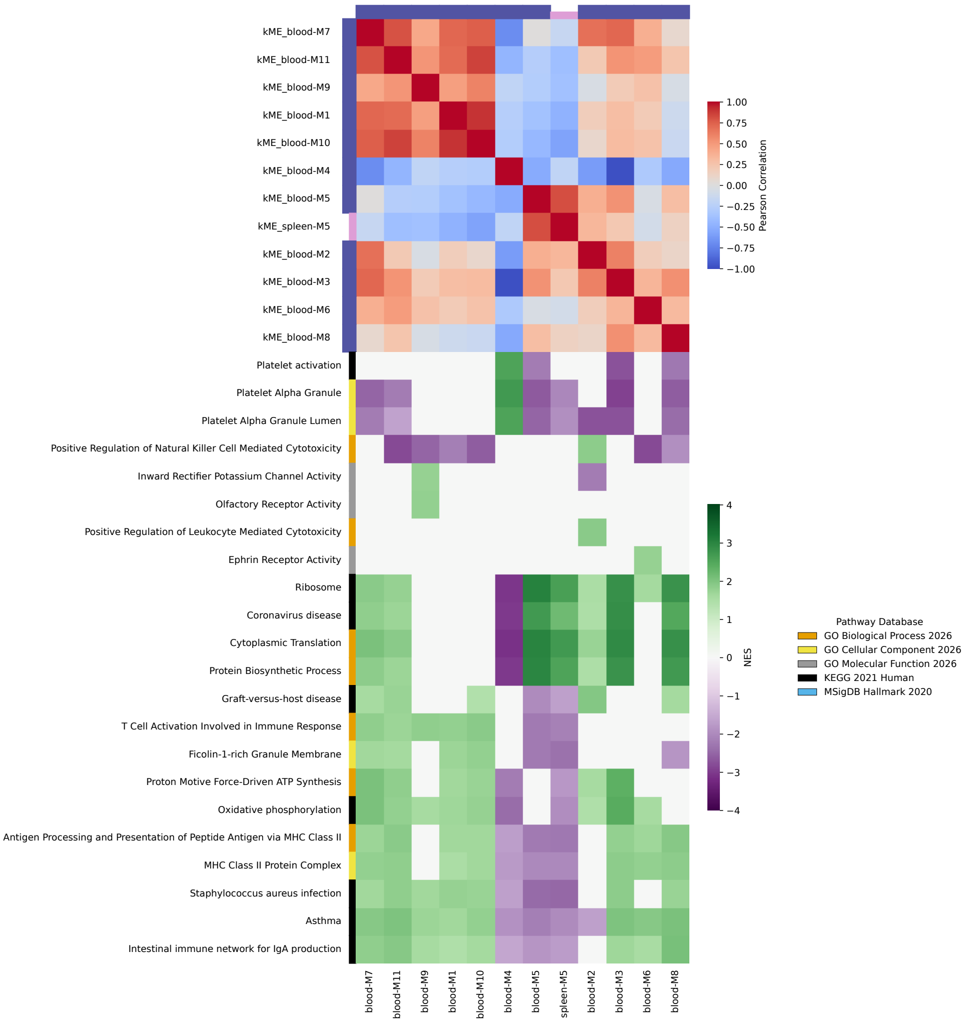


**Supplementary Figure 26. hdWGCNA modules of blood.** Modules of blood, together with the modules of other tissues that correlate with one of them above 0.8, shown as in Figure 3F–H. Top, Pearson correlations of their kME scores. Bottom, normalized enrichment scores (NES) of the significantly enriched pathways (adjusted $p < 0.05$). The bar on the left marks the pathway database.

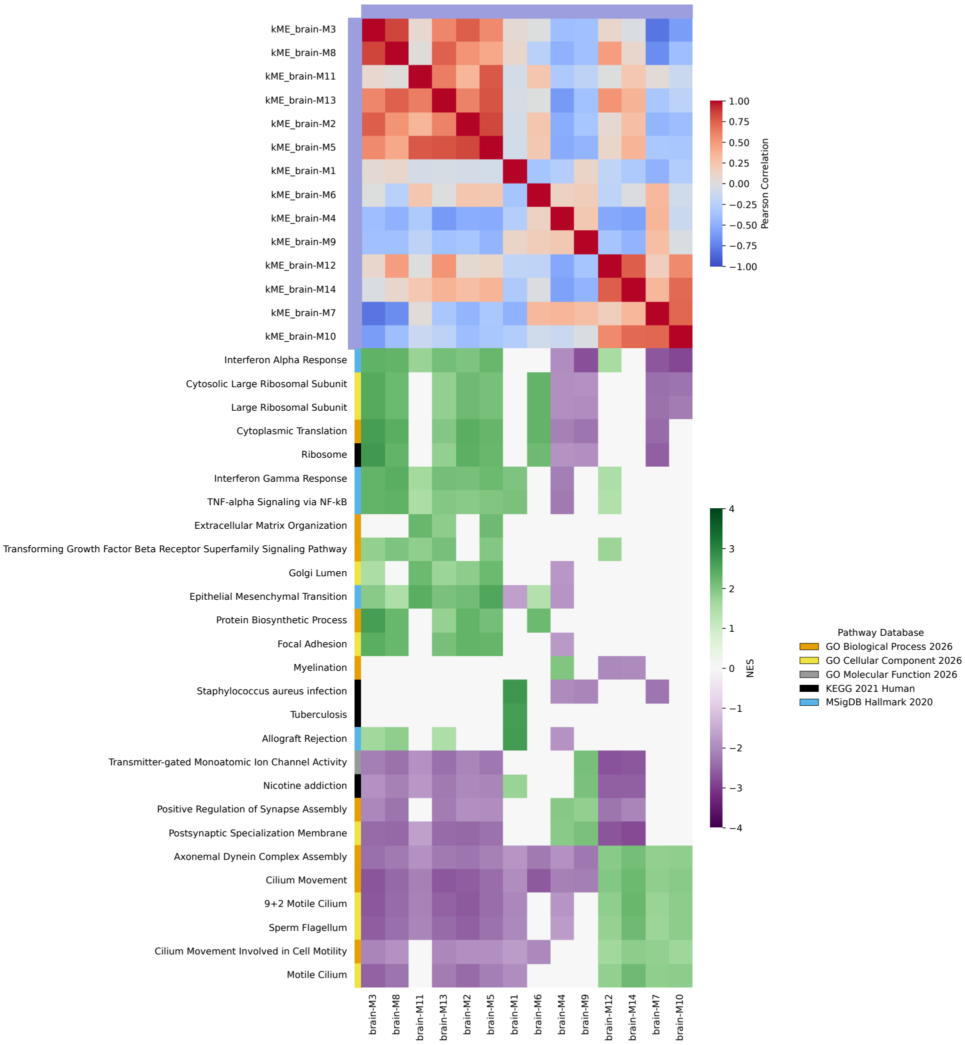



**Supplementary Figure 27. hdWGCNA modules of brain.** Modules of brain, together with the modules of other tissues that correlate with one of them above 0.8, shown as in Figure 3F–H. Top, Pearson correlations of their kME scores. Bottom, normalized enrichment scores (NES) of the significantly enriched pathways (adjusted $p < 0.05$). The bar on the left marks the pathway database.

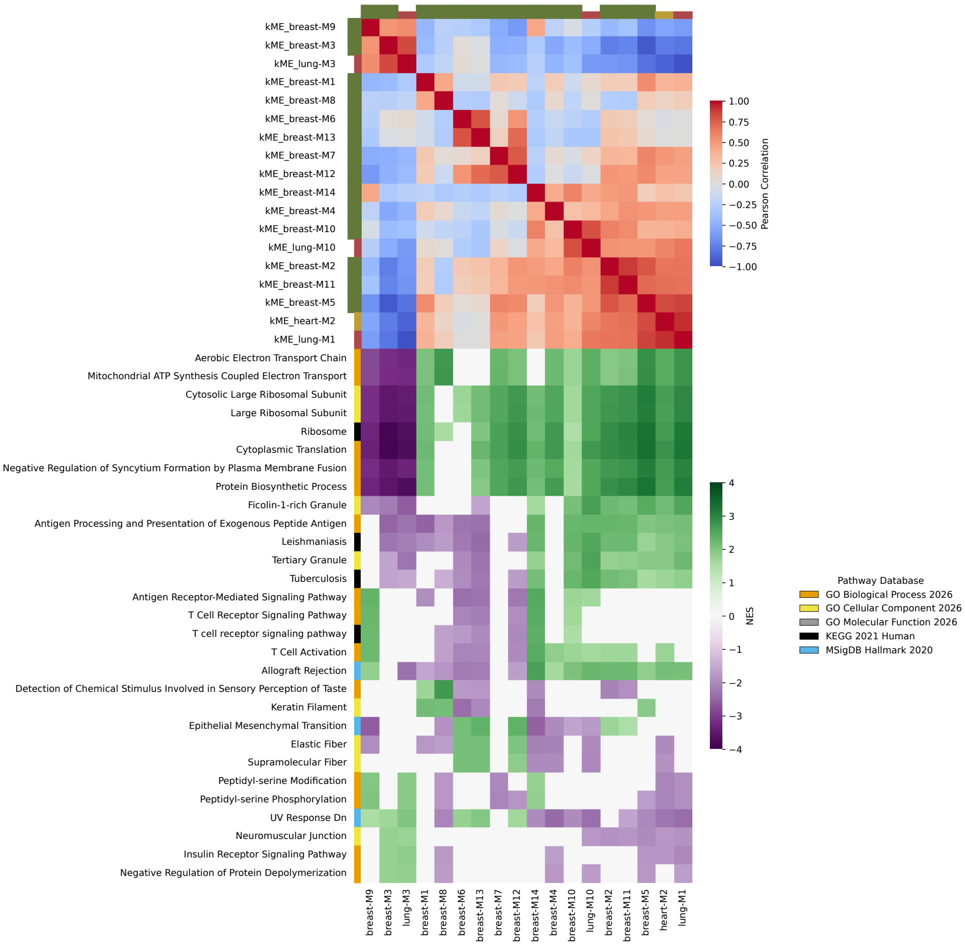


**Supplementary Figure 28. hdWGCNA modules of breast.** Modules of breast, together with the modules of other tissues that correlate with one of them above 0.8, shown as in Figure 3F–H. Top, Pearson correlations of their kME scores. Bottom, normalized enrichment scores (NES) of the significantly enriched pathways (adjusted $p < 0.05$). The bar on the left marks the pathway database.

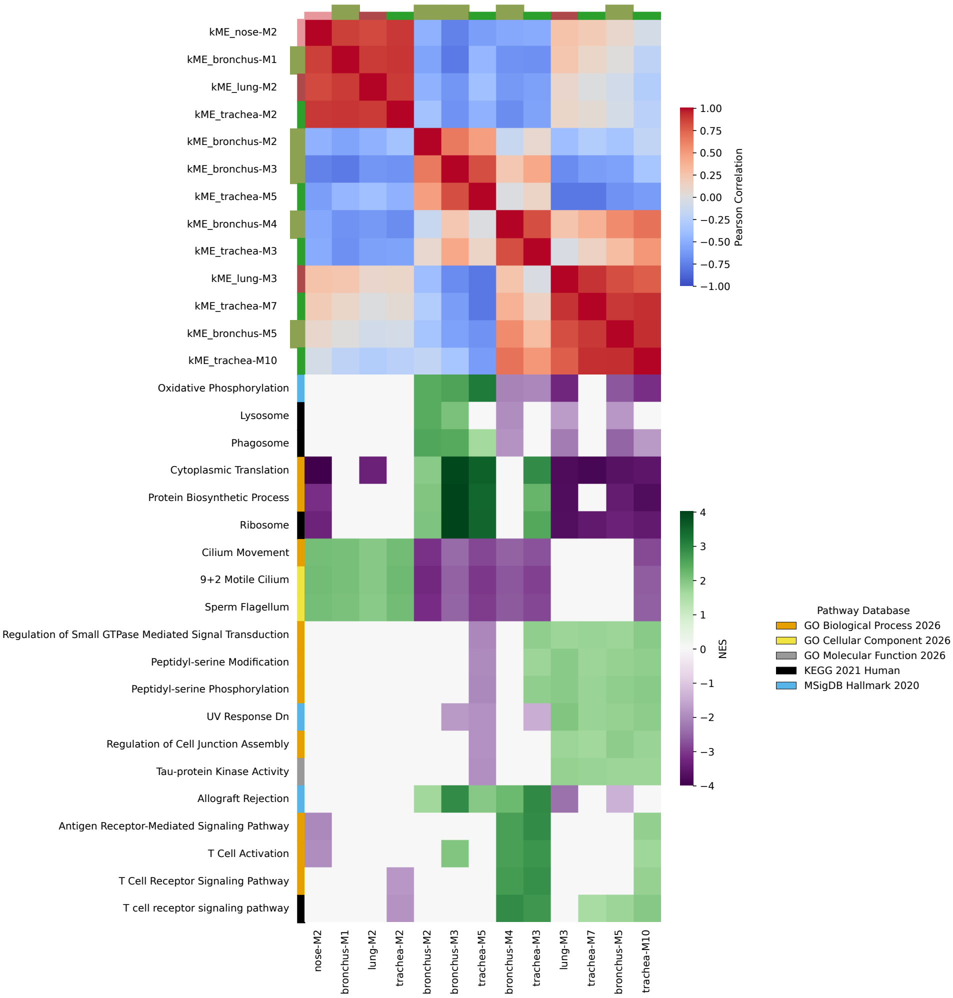



**Supplementary Figure 29. hdWGCNA modules of bronchus.** Modules of bronchus, together with the modules of other tissues that correlate with one of them above 0.8, shown as in Figure 3F–H. Top, Pearson correlations of their kME scores. Bottom, normalized enrichment scores (NES) of the significantly enriched pathways (adjusted $p < 0.05$). The bar on the left marks the pathway database.

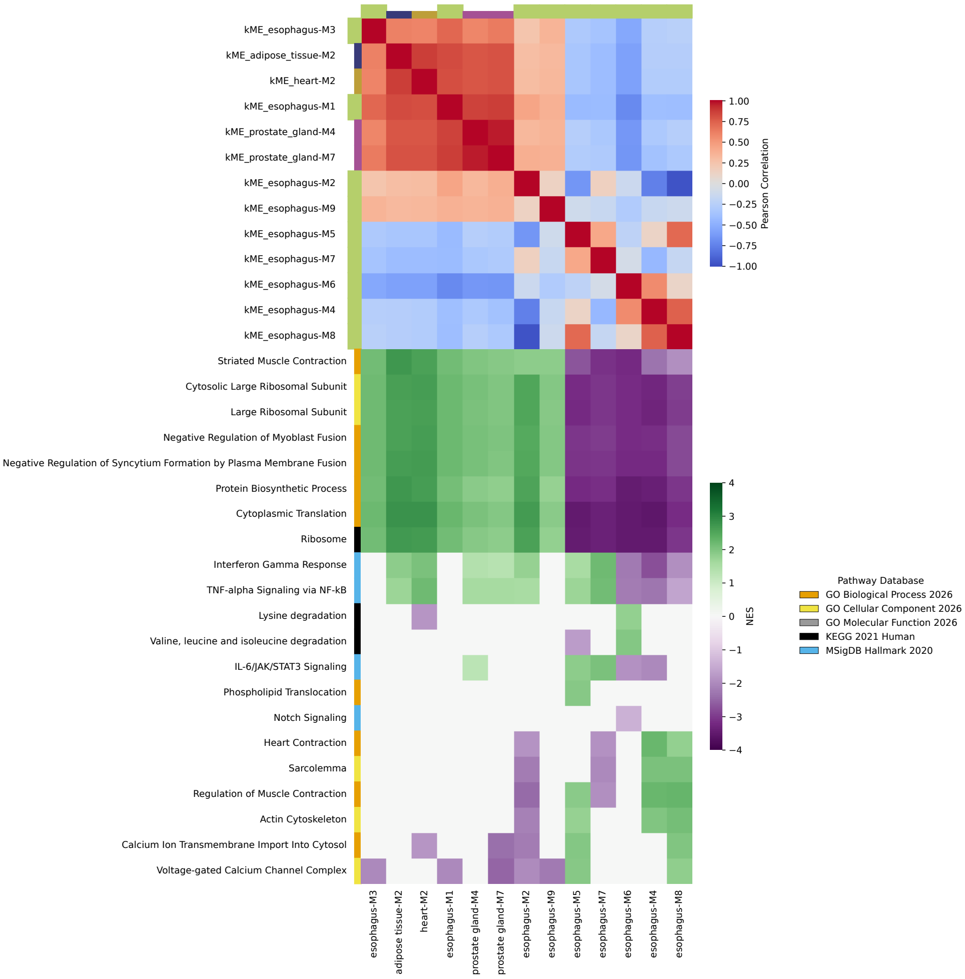


**Supplementary Figure 30. hdWGCNA modules of esophagus.** Modules of esophagus, together with the modules of other tissues that correlate with one of them above 0.8, shown as in Figure 3F–H. Top, Pearson correlations of their kME scores. Bottom, normalized enrichment scores (NES) of the significantly enriched pathways (adjusted $p < 0.05$). The bar on the left marks the pathway database.

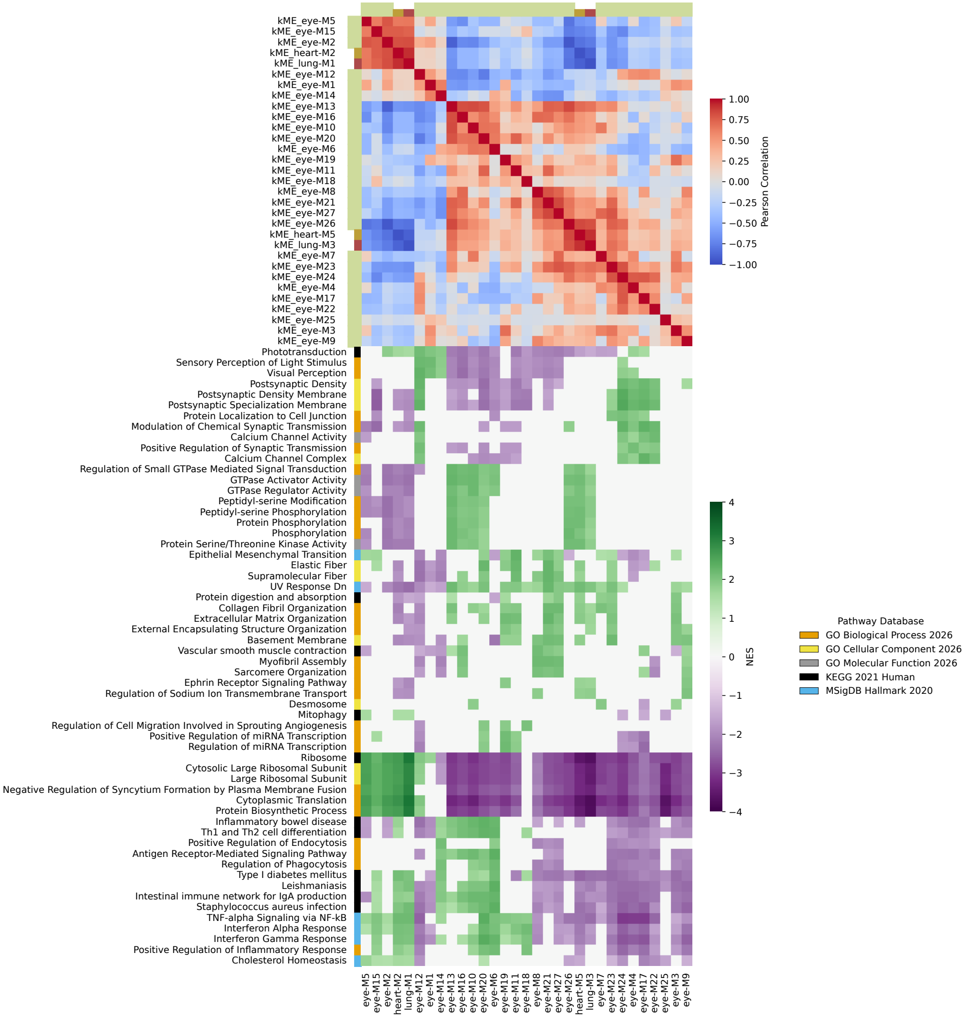


**Supplementary Figure 31. hdWGCNA modules of eye.** Modules of eye, together with the modules of other tissues that correlate with one of them above 0.8, shown as in Figure 3F–H. Top, Pearson correlations of their kME scores. Bottom, normalized enrichment scores (NES) of the significantly enriched pathways (adjusted $p < 0.05$). The bar on the left marks the pathway database.

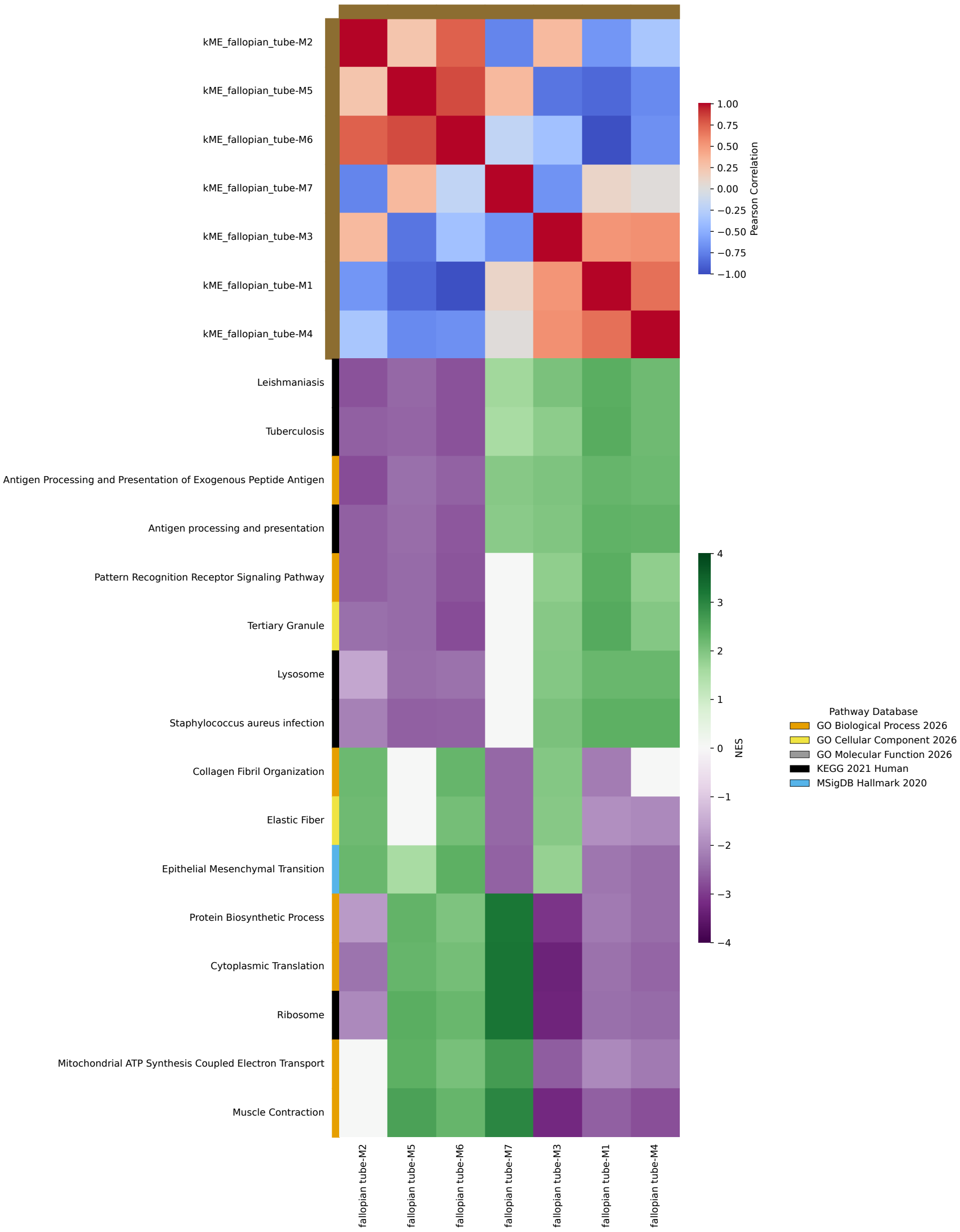


**Supplementary Figure 32. hdWGCNA modules of fallopian tube.** Modules of fallopian tube, together with the modules of other tissues that correlate with one of them above 0.8, shown as in Figure 3F–H. Top, Pearson correlations of their kME scores. Bottom, normalized enrichment scores (NES) of the significantly enriched pathways (adjusted $p < 0.05$). The bar on the left marks the pathway database.

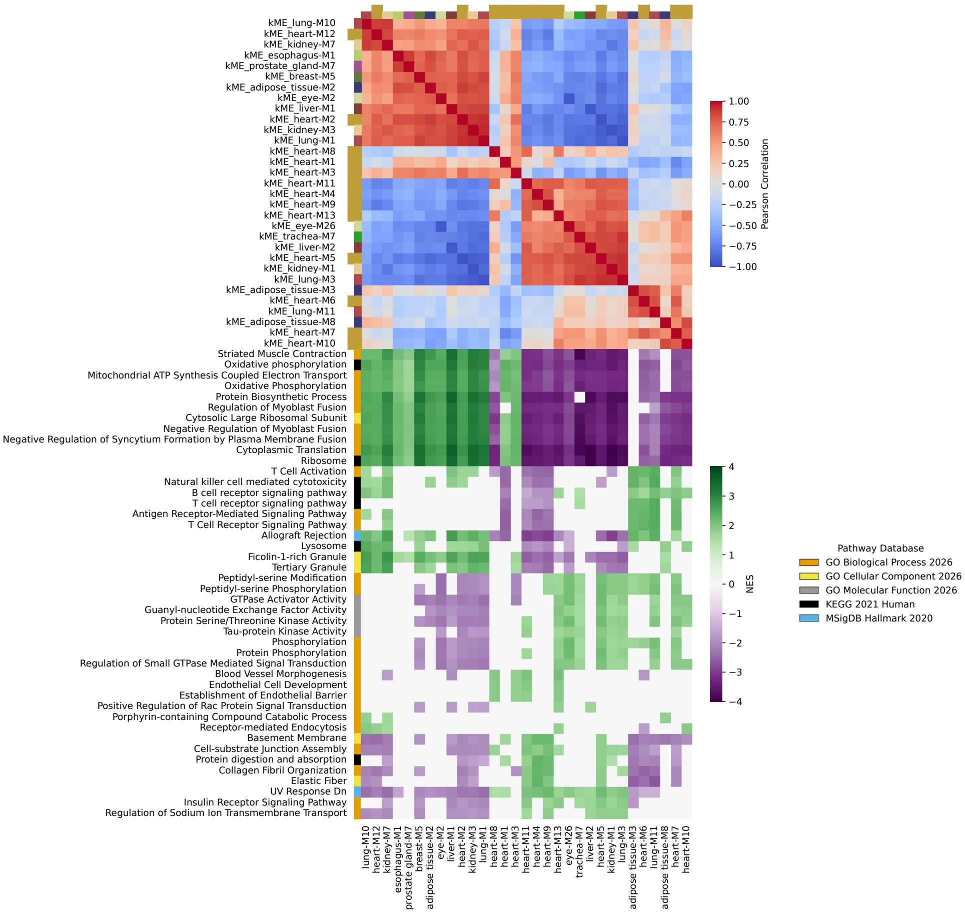


**Supplementary Figure 33. hdWGCNA modules of heart.** Modules of heart, together with the modules of other tissues that correlate with one of them above 0.8, shown as in Figure 3F–H. Top, Pearson correlations of their kME scores. Bottom, normalized enrichment scores (NES) of the significantly enriched pathways (adjusted $p < 0.05$). The bar on the left marks the pathway database.

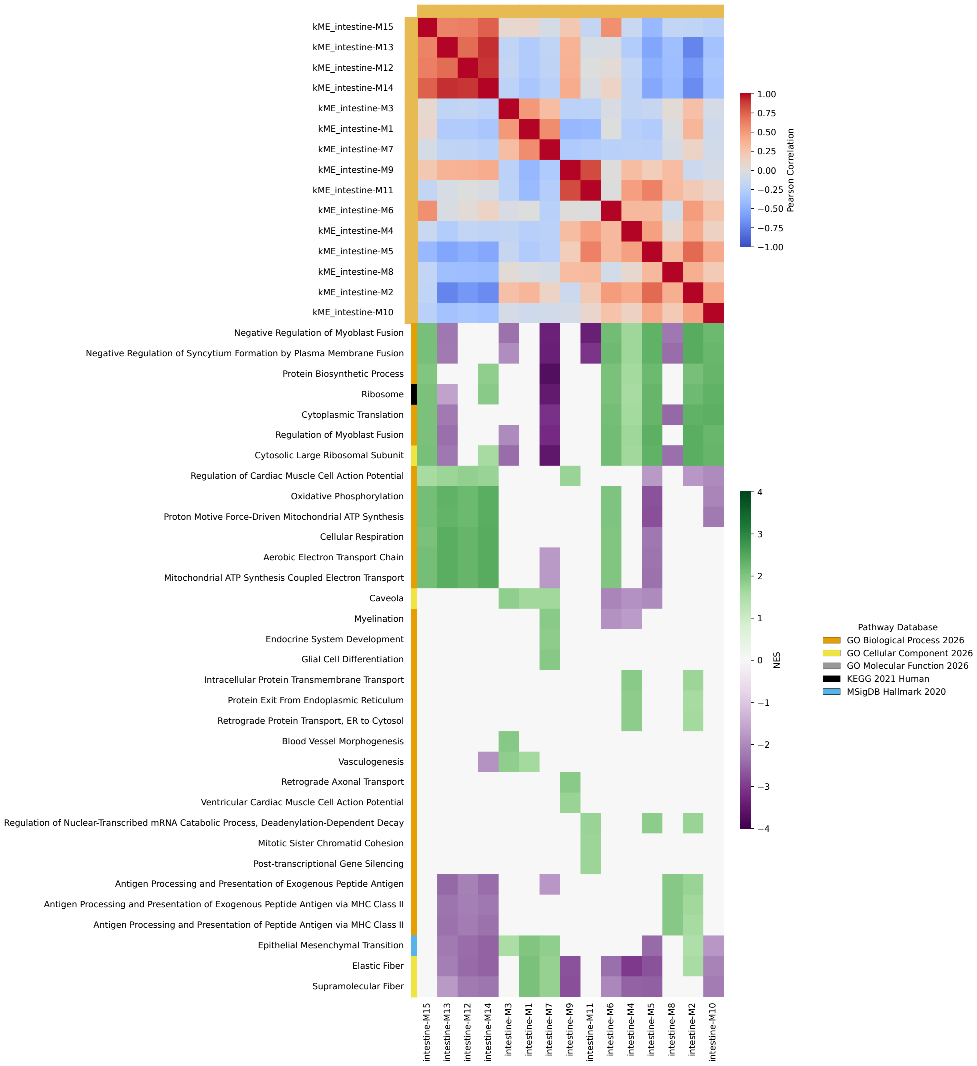



**Supplementary Figure 34. hdWGCNA modules of intestine.** Modules of intestine, together with the modules of other tissues that correlate with one of them above 0.8, shown as in Figure 3F–H. Top, Pearson correlations of their kME scores. Bottom, normalized enrichment scores (NES) of the significantly enriched pathways (adjusted $p < 0.05$). The bar on the left marks the pathway database.

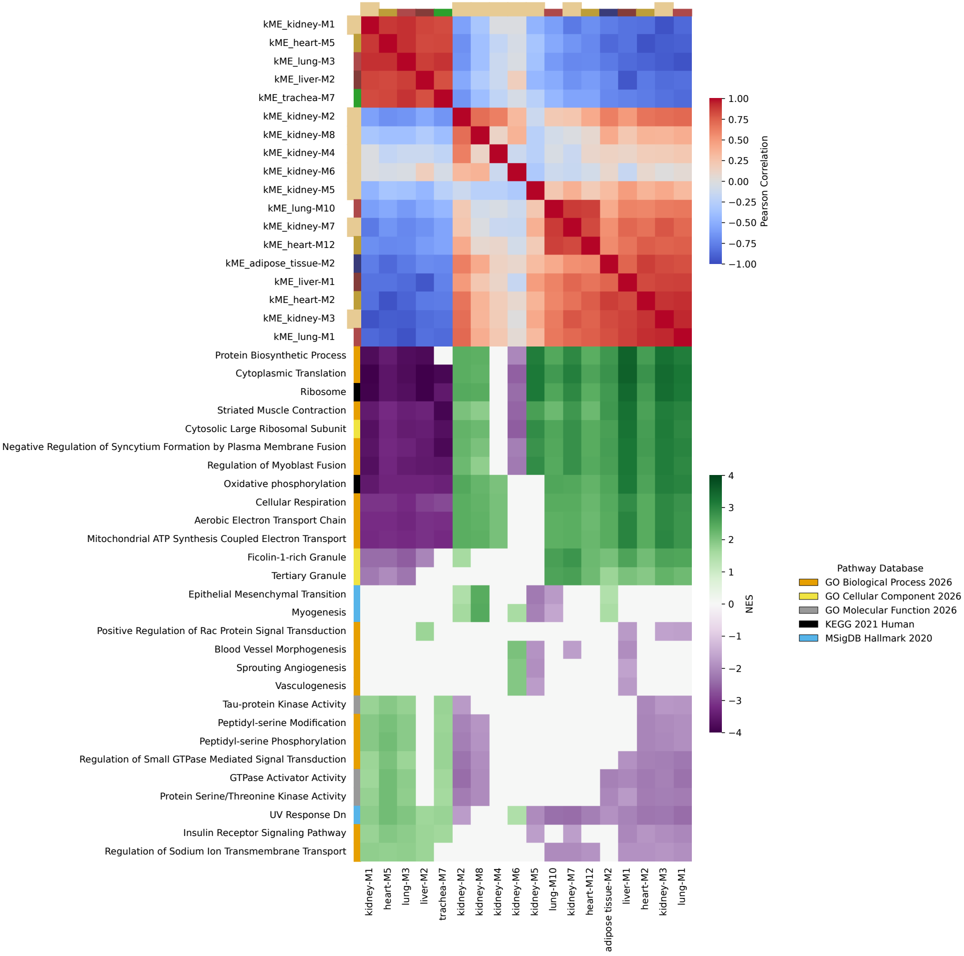


**Supplementary Figure 35. hdWGCNA modules of kidney.** Modules of kidney, together with the modules of other tissues that correlate with one of them above 0.8, shown as in Figure 3F–H. Top, Pearson correlations of their kME scores. Bottom, normalized enrichment scores (NES) of the significantly enriched pathways (adjusted $p < 0.05$). The bar on the left marks the pathway database.

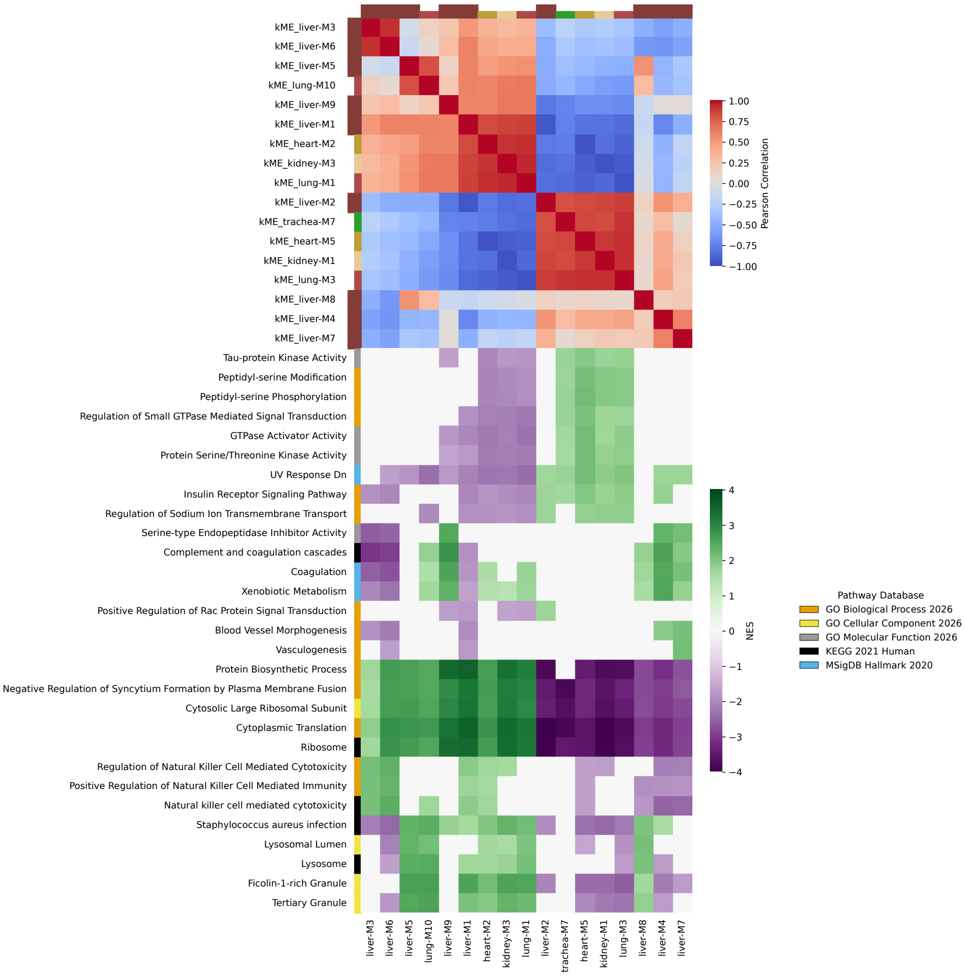


**Supplementary Figure 36. hdWGCNA modules of liver.** Modules of liver, together with the modules of other tissues that correlate with one of them above 0.8, shown as in Figure 3F–H. Top, Pearson correlations of their kME scores. Bottom, normalized enrichment scores (NES) of the significantly enriched pathways (adjusted $p < 0.05$). The bar on the left marks the pathway database.

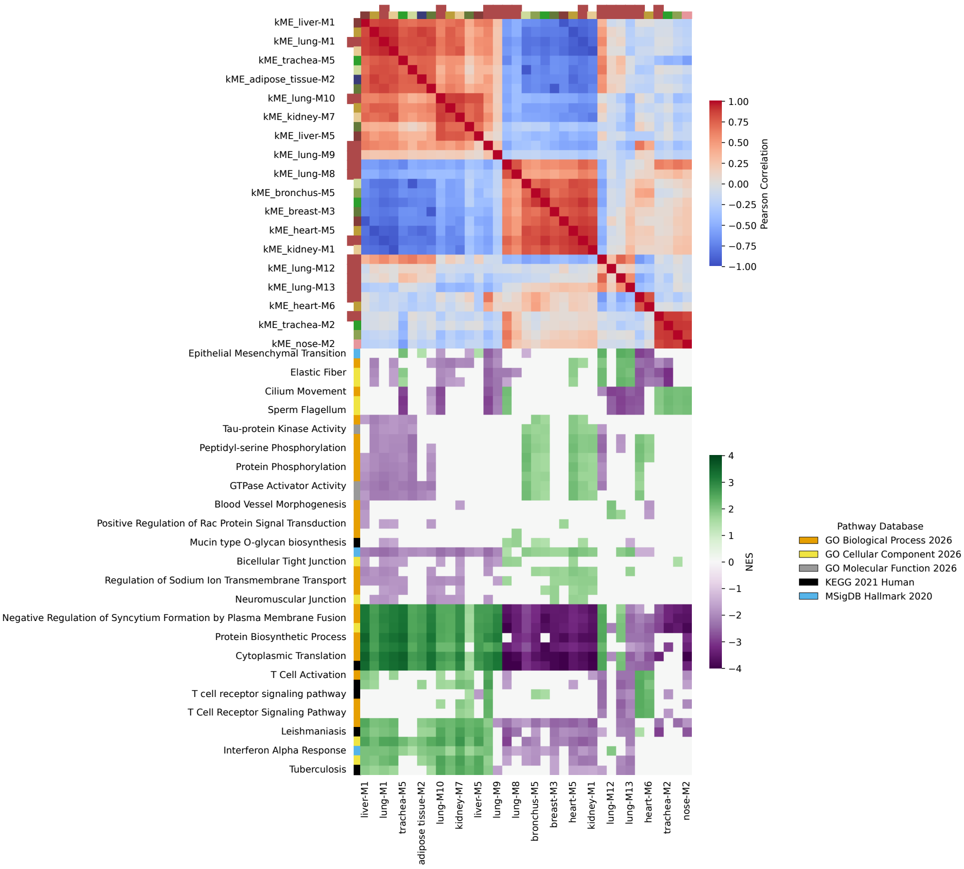


**Supplementary Figure 37. hdWGCNA modules of lung.** Modules of lung, together with the modules of other tissues that correlate with one of them above 0.8, shown as in Figure 3F–H. Top, Pearson correlations of their kME scores. Bottom, normalized enrichment scores (NES) of the significantly enriched pathways (adjusted $p < 0.05$). The bar on the left marks the pathway database.

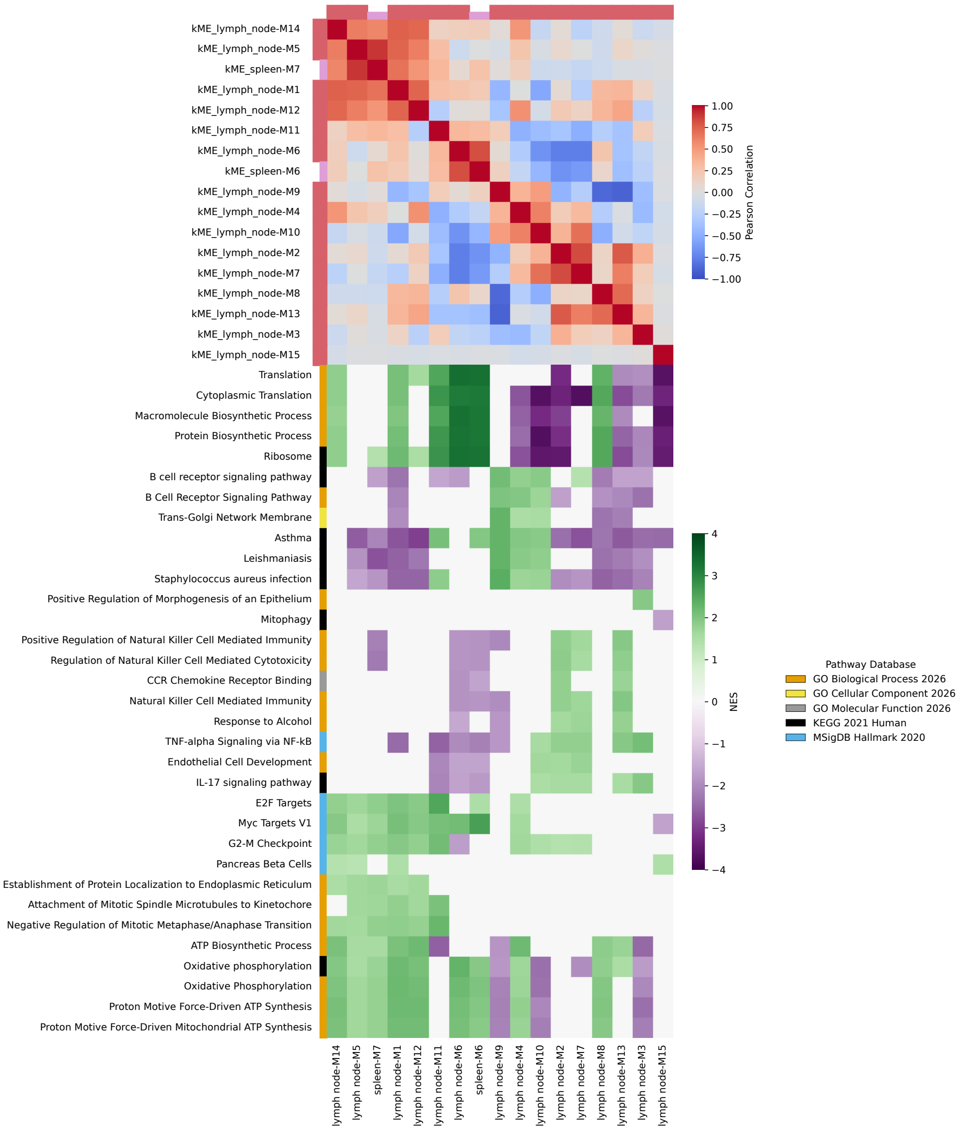


**Supplementary Figure 38. hdWGCNA modules of lymph node.** Modules of lymph node, together with the modules of other tissues that correlate with one of them above 0.8, shown as in Figure 3F–H. Top, Pearson correlations of their kME scores. Bottom, normalized enrichment scores (NES) of the significantly enriched pathways (adjusted $p < 0.05$). The bar on the left marks the pathway database.

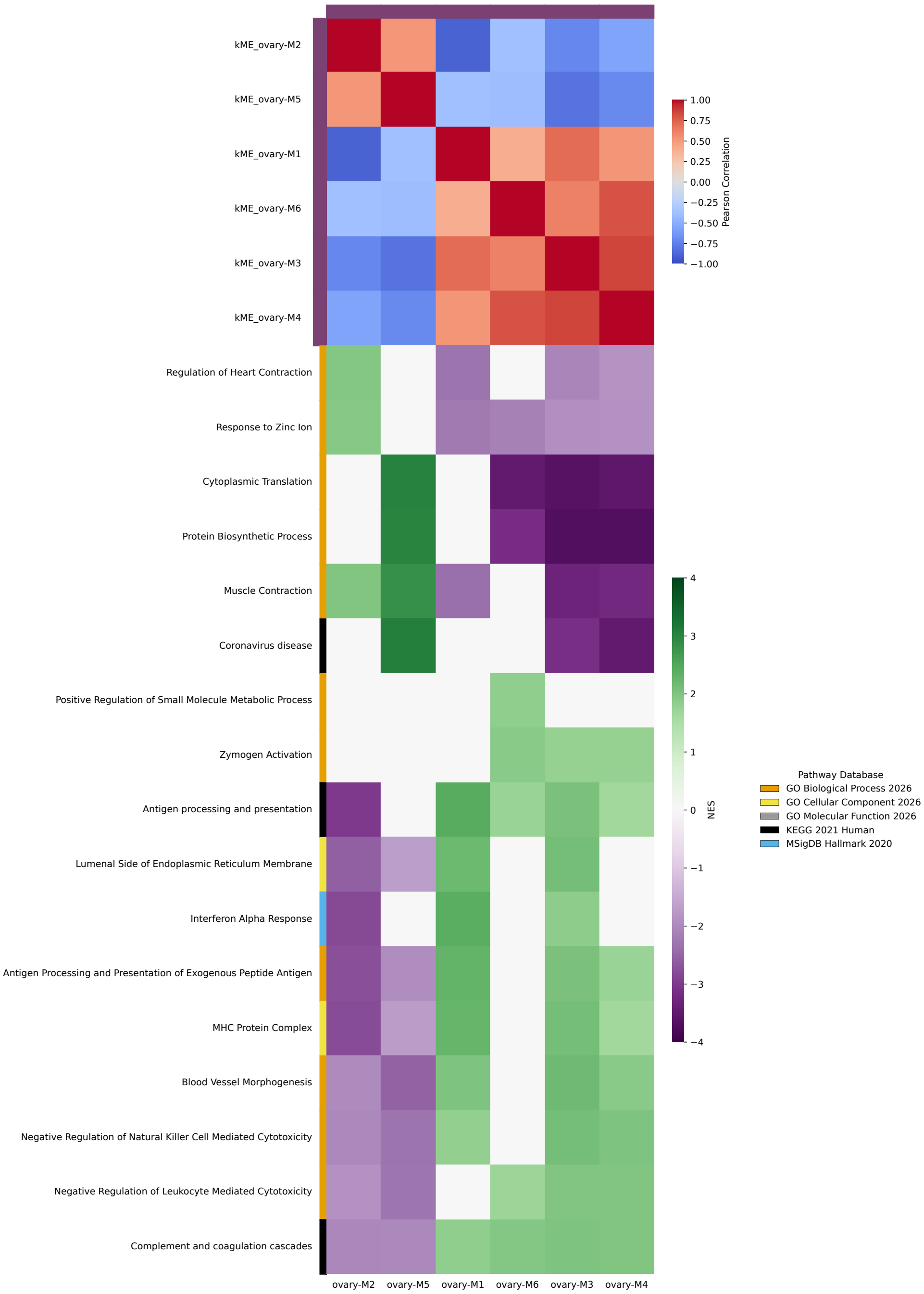



**Supplementary Figure 39. hdWGCNA modules of ovary.** Modules of ovary, together with the modules of other tissues that correlate with one of them above 0.8, shown as in Figure 3F–H. Top, Pearson correlations of their kME scores. Bottom, normalized enrichment scores (NES) of the significantly enriched pathways (adjusted $p < 0.05$). The bar on the left marks the pathway database.

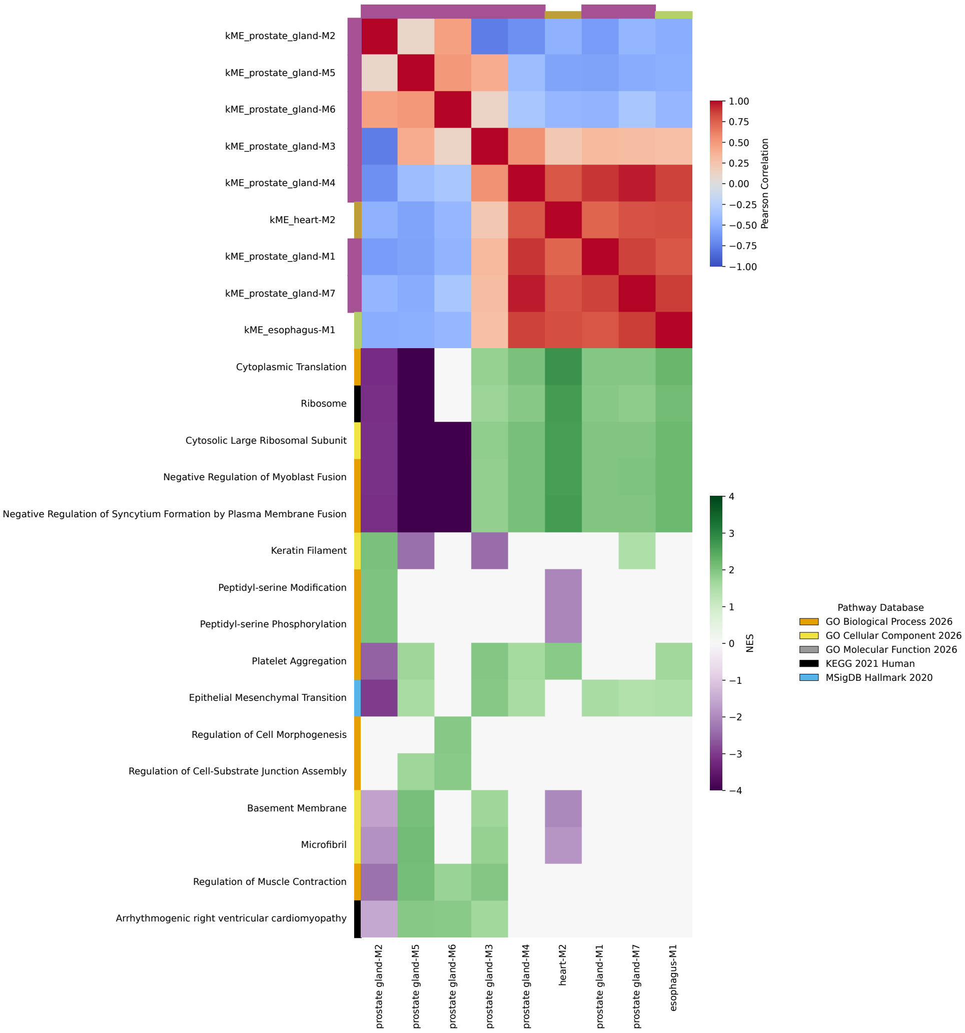


**Supplementary Figure 40. hdWGCNA modules of prostate gland.** Modules of prostate gland, together with the modules of other tissues that correlate with one of them above 0.8, shown as in Figure 3F–H. Top, Pearson correlations of their kME scores. Bottom, normalized enrichment scores (NES) of the significantly enriched pathways (adjusted $p < 0.05$). The bar on the left marks the pathway database.

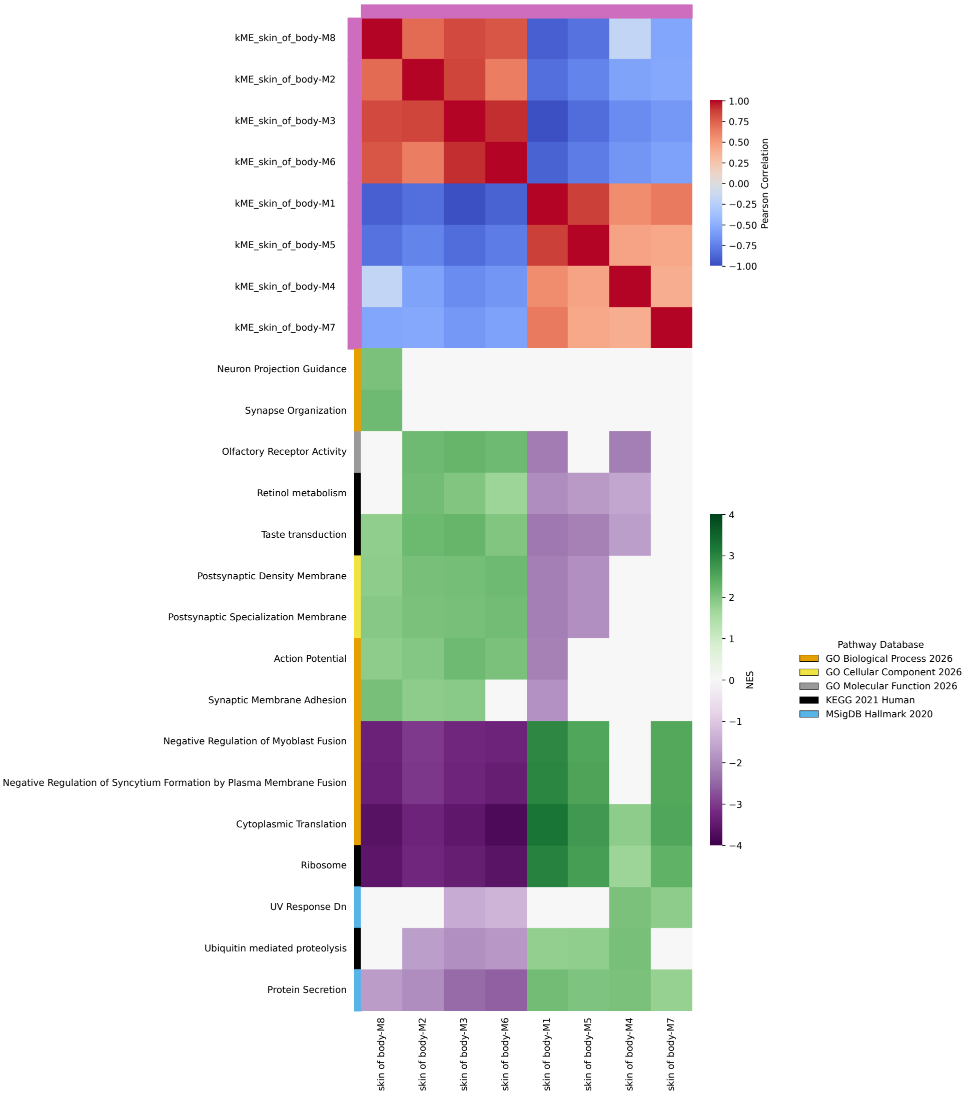



**Supplementary Figure 41. hdWGCNA modules of skin.** Modules of skin, together with the modules of other tissues that correlate with one of them above 0.8, shown as in Figure 3F–H. Top, Pearson correlations of their kME scores. Bottom, normalized enrichment scores (NES) of the significantly enriched pathways (adjusted $p < 0.05$). The bar on the left marks the pathway database.

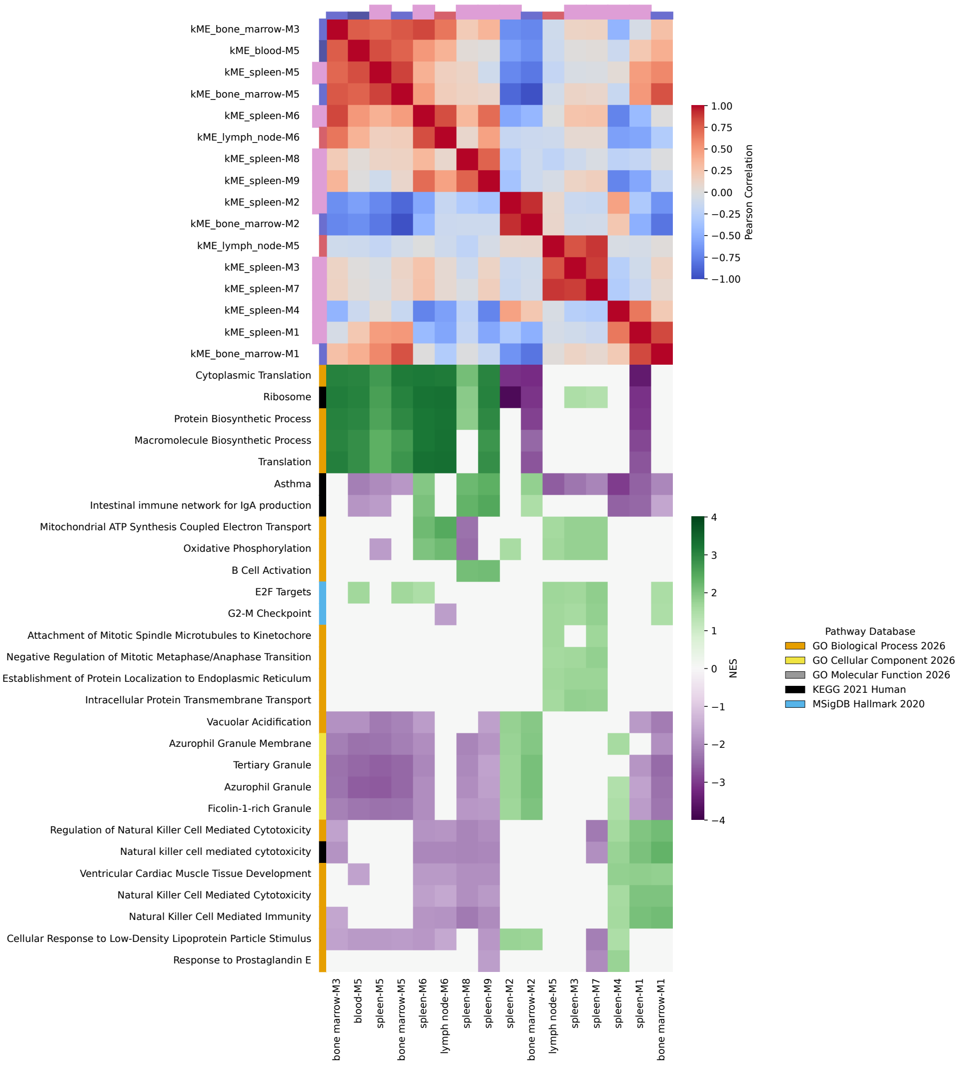



**Supplementary Figure 42. hdWGCNA modules of spleen.** Modules of spleen, together with the modules of other tissues that correlate with one of them above 0.8, shown as in Figure 3F–H. Top, Pearson correlations of their kME scores. Bottom, normalized enrichment scores (NES) of the significantly enriched pathways (adjusted $p < 0.05$). The bar on the left marks the pathway database.

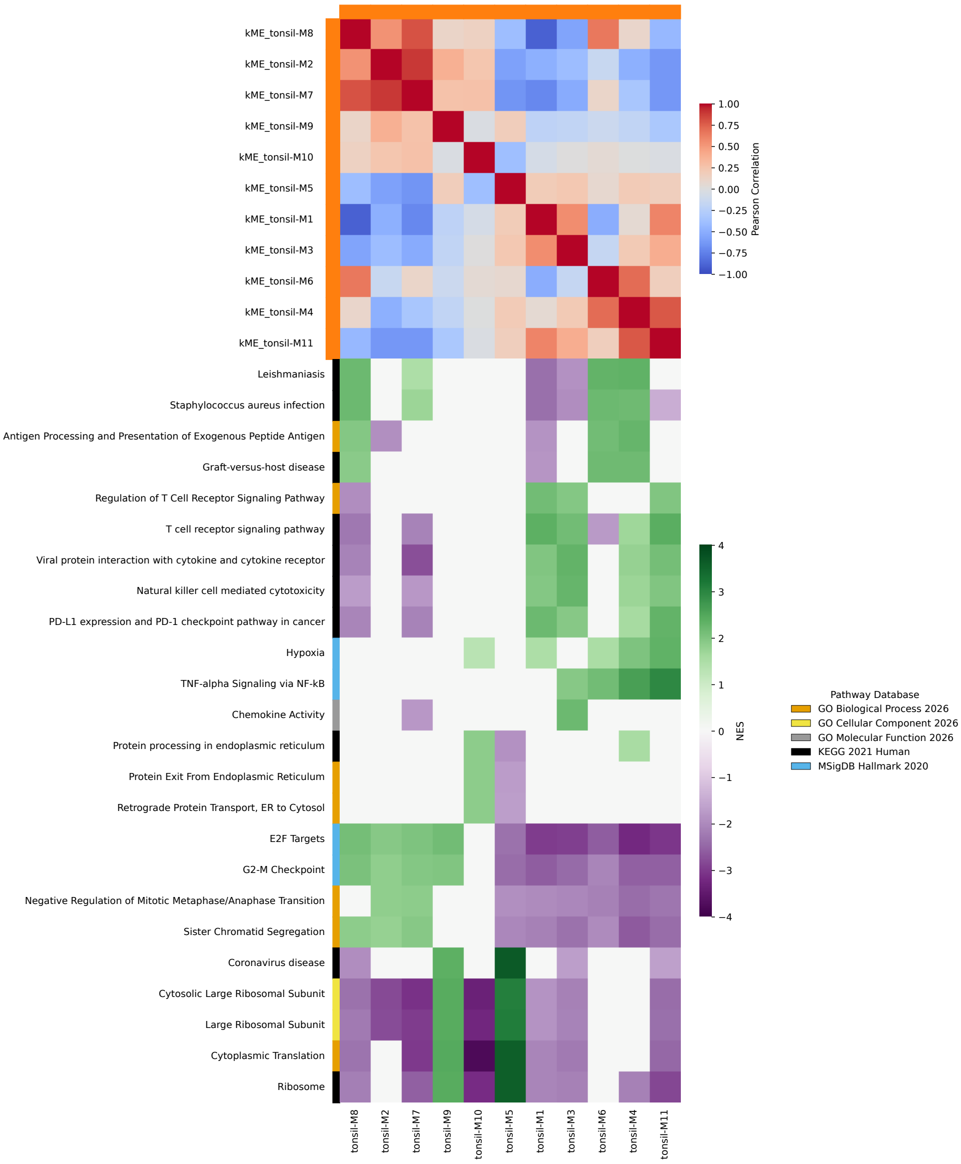


**Supplementary Figure 43. hdWGCNA modules of tonsil.** Modules of tonsil, together with the modules of other tissues that correlate with one of them above 0.8, shown as in Figure 3F–H. Top, Pearson correlations of their kME scores. Bottom, normalized enrichment scores (NES) of the significantly enriched pathways (adjusted $p < 0.05$). The bar on the left marks the pathway database.

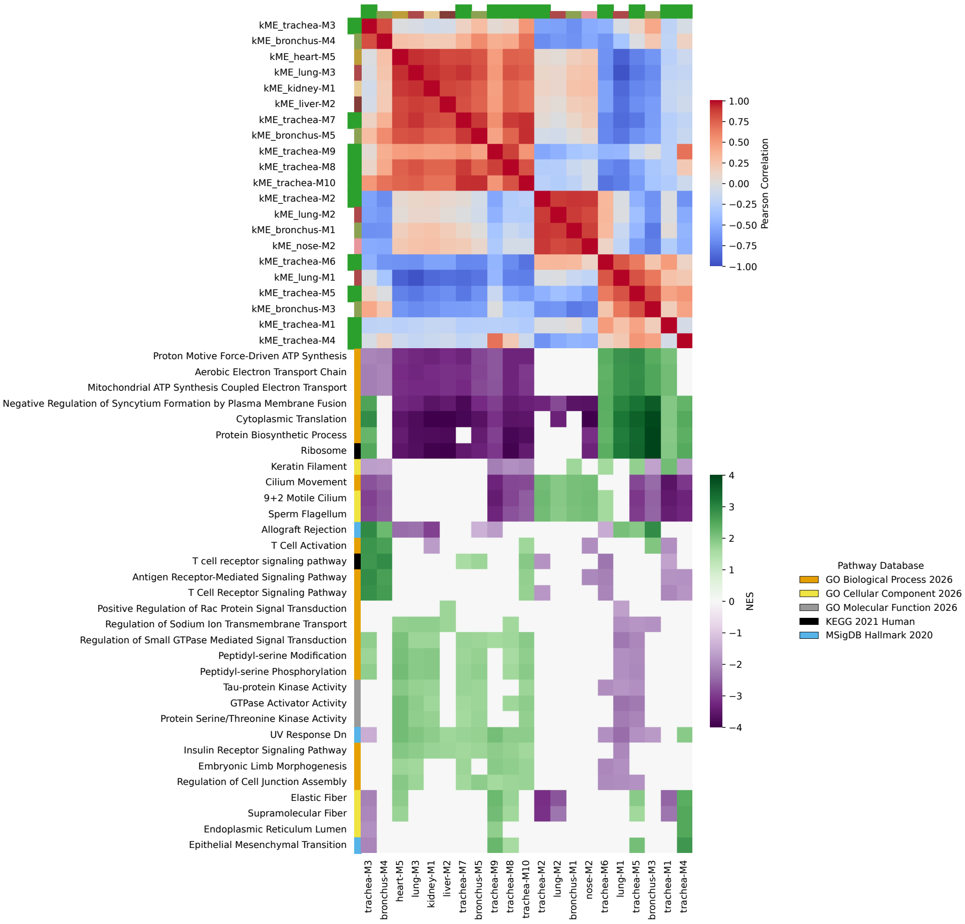



**Supplementary Figure 44. hdWGCNA modules of trachea.** Modules of trachea, together with the modules of other tissues that correlate with one of them above 0.8, shown as in Figure 3F–H. Top, Pearson correlations of their kME scores. Bottom, normalized enrichment scores (NES) of the significantly enriched pathways (adjusted $p < 0.05$). The bar on the left marks the pathway database.

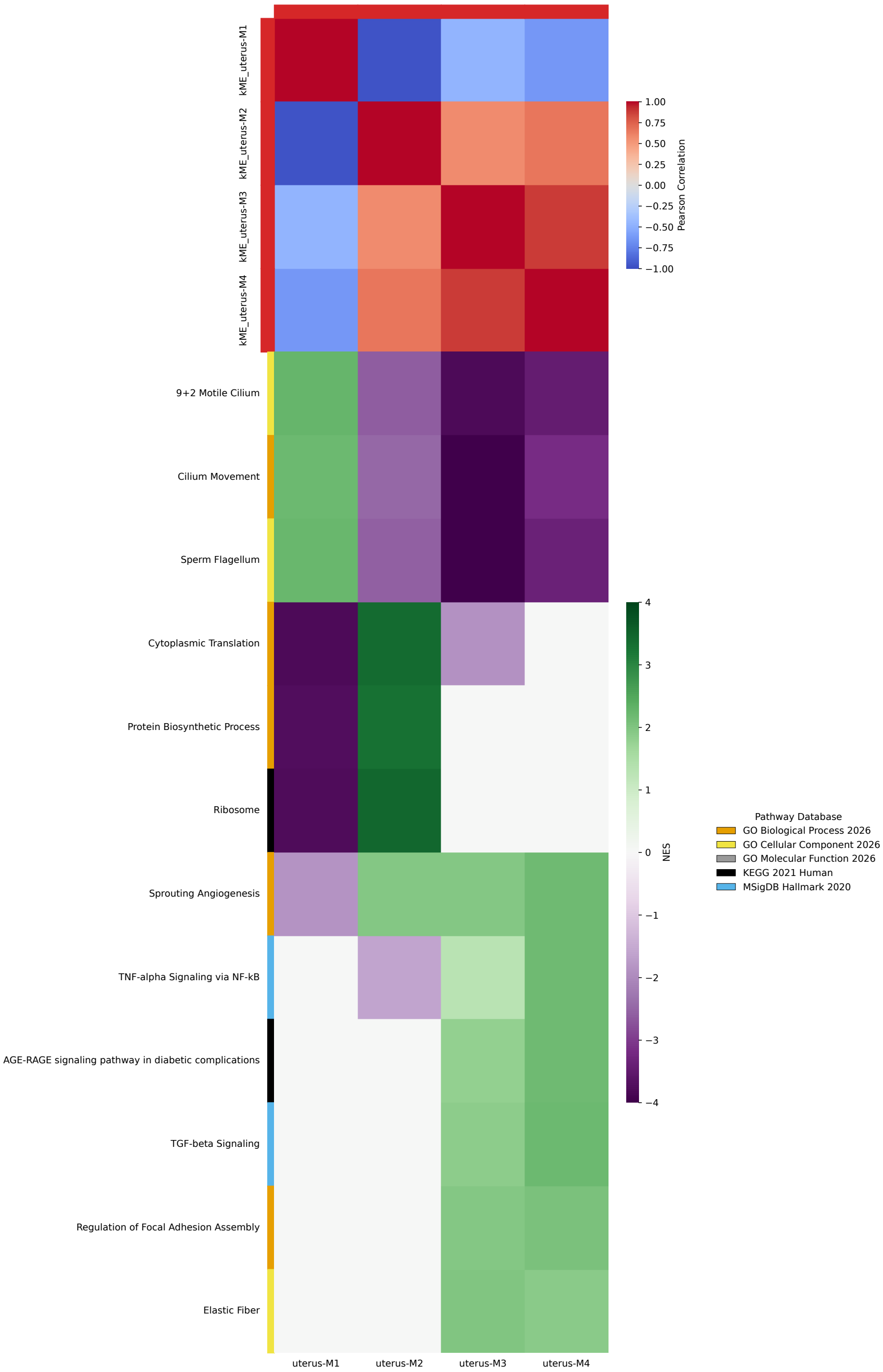



**Supplementary Figure 45. hdWGCNA modules of uterus.** Modules of uterus, together with the modules of other tissues that correlate with one of them above 0.8, shown as in Figure 3F–H. Top, Pearson correlations of their kME scores. Bottom, normalized enrichment scores (NES) of the significantly enriched pathways (adjusted $p < 0.05$). The bar on the left marks the pathway database.

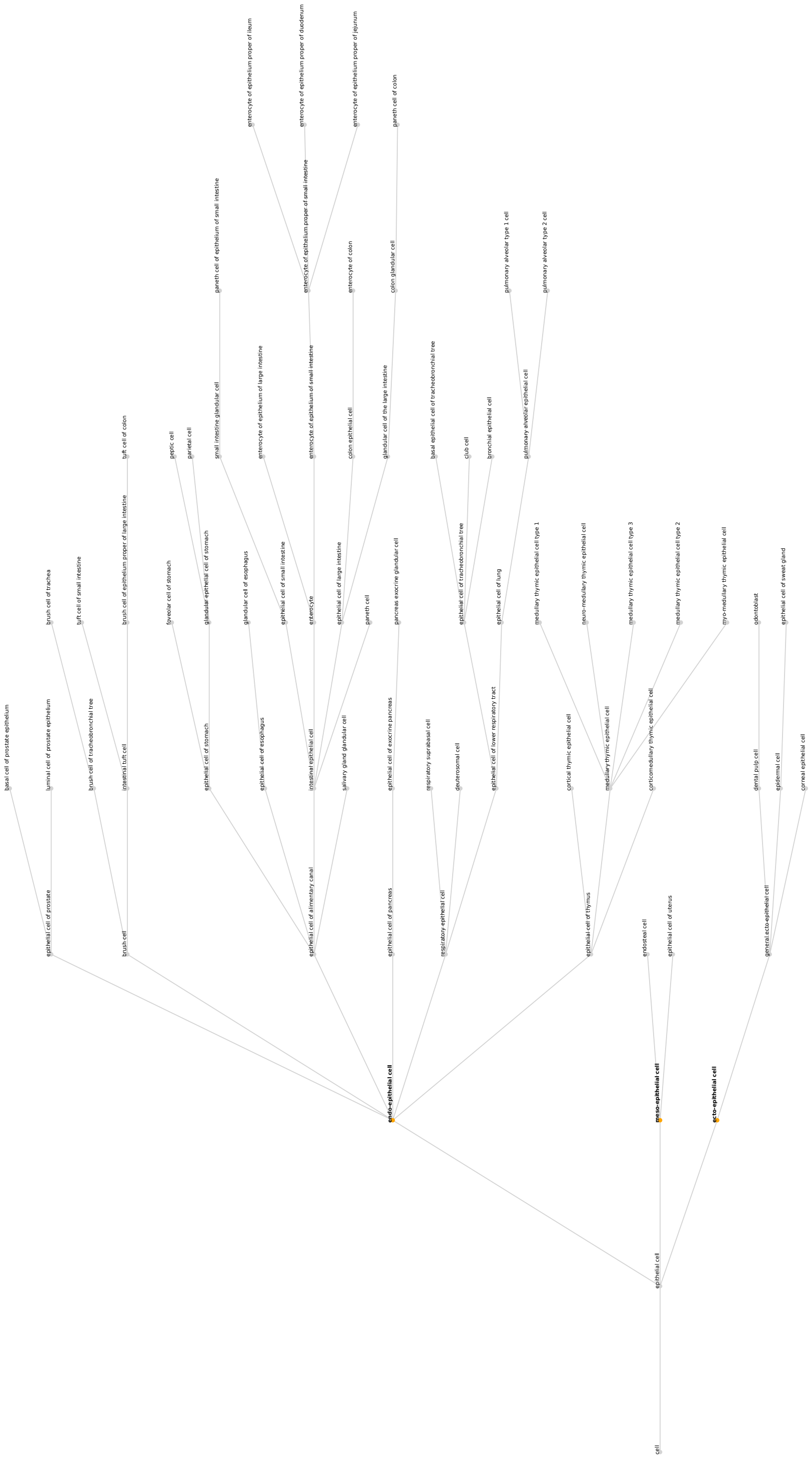



**Supplementary Figure 46. Germ layers in the cell type tree.** Full cell type tree (Supplementary Fig 2) with the terms ‘endo-epithelial cell’, ‘meso-epithelial cell’ and ‘ecto-epithelial cell’ highlighted, by which epithelial cells were grouped into germ layers.

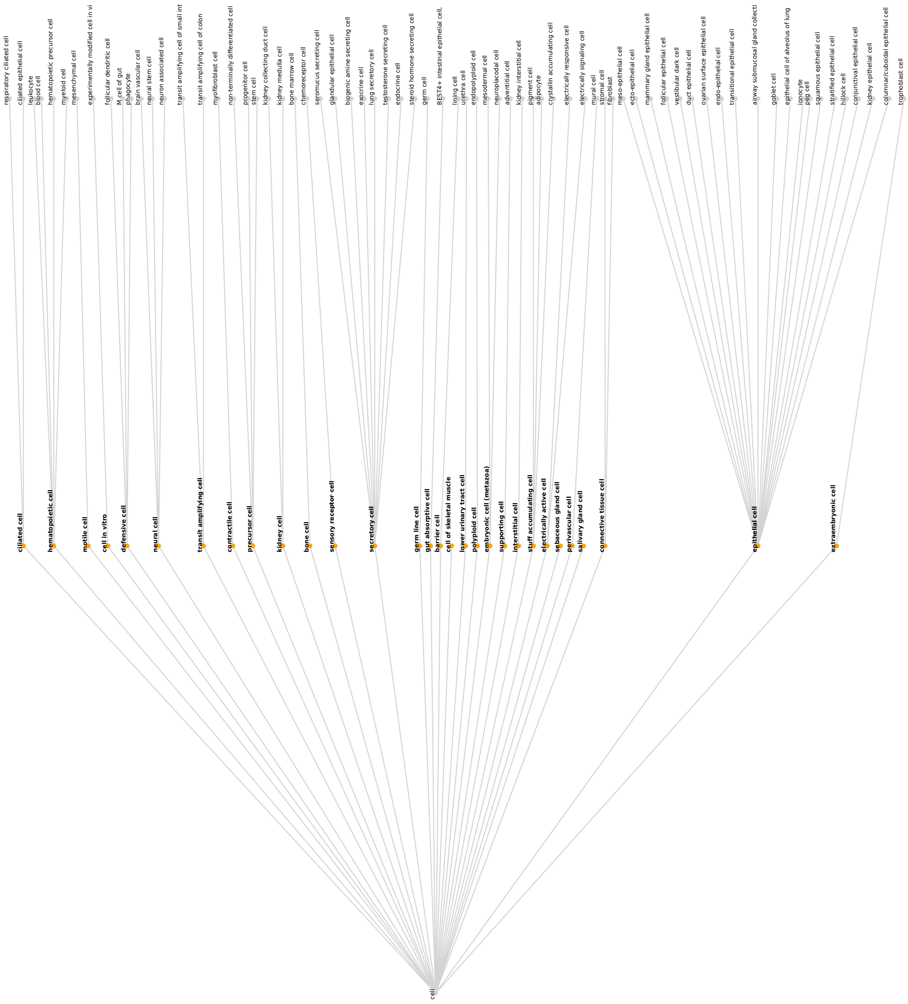


**Supplementary Figure 47. Coarse cell types in the cell type tree.** Full cell type tree (Supplementary Fig 2) with the terms at depth 1 highlighted, which served as coarse cell types.
